# Human LINE-1 reverse transcriptase performs microhomology-mediated end joining to integrate diverse insertions

**DOI:** 10.64898/2026.12.02.770967

**Authors:** Carlos Mendez-Dorantes, Xi Zeng, Jennifer A. Karlow, Sidae Lee, Serafina Turner, Phillip Schofield, Jupiter Kalinowski, Danielle Denisko, Jun Yao, Trevor van Eeuwen, Kazuma Kondo, Ethan A. Grant, Apostolos Mourtzinos, Chang Hyun Nam, Jennifer E. Fairman, Young Seok Ju, Michael P. Rout, Martin S. Taylor, Alan M. Lambowitz, Eunjung Alice Lee, Cheng-Zhong Zhang, Kathleen H. Burns

**Author notes:** equal contribution (Carlos Mendez-Dorantes, Xi Zeng, Jennifer A. Karlow, Sidae Lee). co-senior authors (Martin S. Taylor, Alan M. Lambowitz, Eunjung Alice Lee, Cheng-Zhong Zhang, Kathleen H. Burns).

## Abstract

The LINE-1 retrotransposon (L1) has written ∼1/3 of the human genome and its activity is linked to tumorigenesis, yet mechanisms of L1 integration are poorly understood. Here, we applied long-read sequencing to evaluate characteristics of *de novo* insertions genome-wide. Full-length, 5′-truncated and 5′-inverted insertions show distinct 5′-integration junction features, suggesting different mechanisms of resolution. Microhomology signatures at truncated and inverted junctions implicate microhomology-mediated DNA repair. We show that L1 ORF2p reverse transcriptase can perform microhomology-mediated end joining *in vitro,* indicating that ORF2p likely resolves 5′ ends using microhomologies. We also describe features of cellular mRNAs prone to being processed as pseudogene insertions and identify complex insertions caused by recombination between cellular RNAs and L1 during retrotransposition. Our findings implicate ORF2p-mediated microhomology annealing in both initiation of target-primed reverse transcription and 5′-end DNA repair, determining the structure of new integrations and whether a new L1 copy is competent for further propagation.

## INTRODUCTION

Long interspersed element 1 (LINE-1, L1) retrotransposons are the only active, protein-coding mobile genetic elements in humans^1–3^. L1 elements propagate in the genome by a process termed retrotransposition in which the L1 RNA is first reverse transcribed at a genomic DNA cleavage site, and then the resulting cDNA intermediate is resolved as a double-stranded DNA integration. L1 is epigenetically silenced in healthy tissues, but this repression breaks down and contributes to the pathologies of multiple diseases, including cancer, autoimmunity, and neurodegeneration^4–9^. Retrotransposition-competent copies of L1 produce bicistronic RNA transcripts (∼6 kb) encoding two proteins essential for retrotransposition (**Figure 1A**): open reading frame 1 protein (ORF1p), an RNA-binding chaperone^10,11^, and ORF2p, a multifunctional enzyme with reverse transcriptase (RT)^12,13^ and DNA endonuclease (EN)^14^ activities. In addition to L1 insertions, L1-encoded protein machinery mediates retrotransposition *in trans* of RNAs of non-coding mobile elements, including *Alu*^15^ and composite SINE-VNTR-*Alu* (SVA)^16^ sequences, and of cellular mRNAs as processed pseudogenes (retrocopied mRNAs)^17–19^. In this way, L1 has generated over a third of our genome and is an active contributor to heritable genetic variations. It can also contribute to somatic mosaicism in normal tissues^20^ and to mutagenesis in cancer^21–24^.

**Figure 1.**
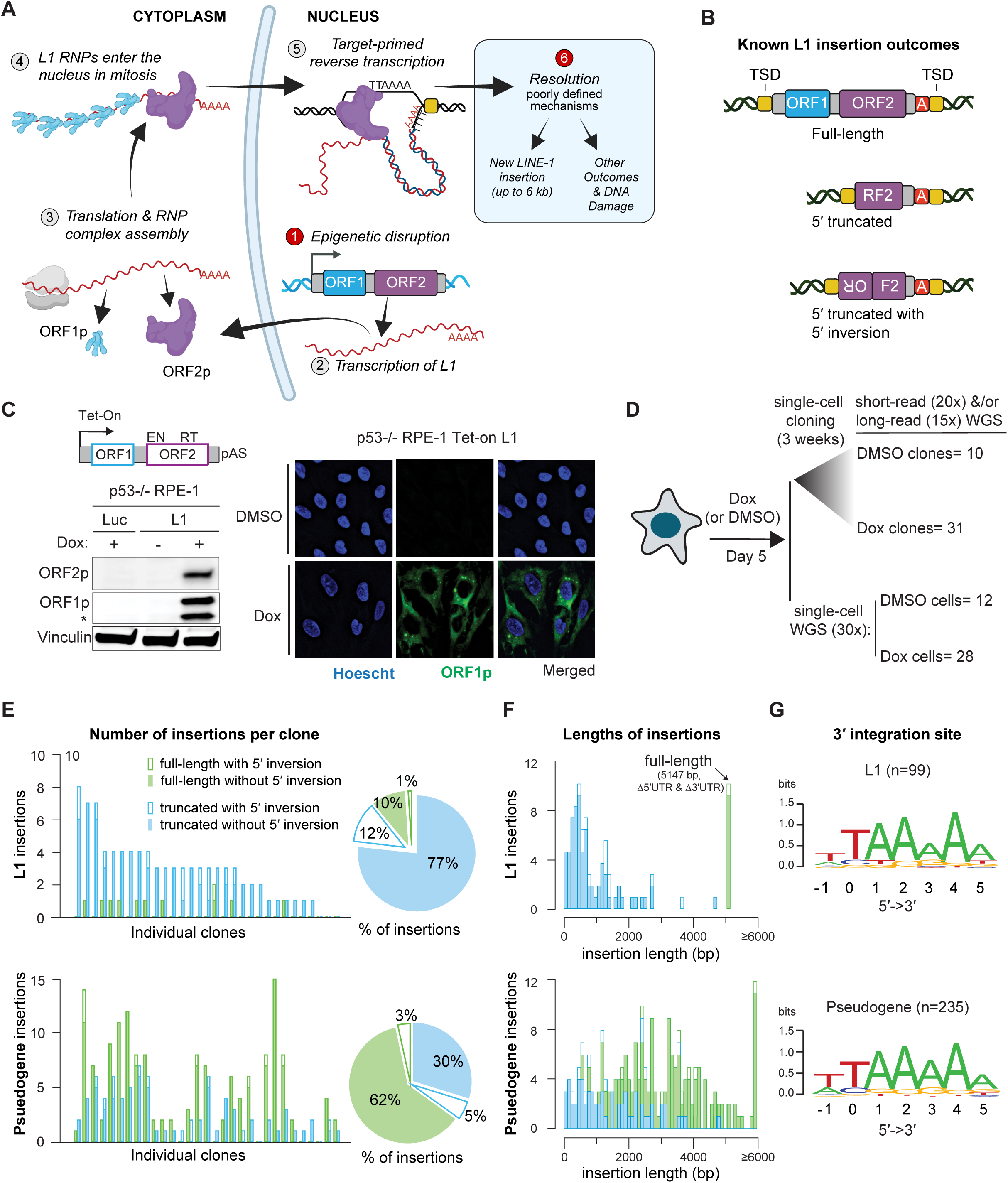
Genome-wide analysis of insertional mutagenesis caused by the L1 retrotransposon. A. A schematic of the L1 retrotransposition life cycle. A retrotransposition competent copy of L1 in the genome can escape epigenetic repression to be transcribed to make a bicistronic protein-coding RNA. L1 RNA can be translated to make ORF1p (RNA binding protein) and ORF2p (a reverse transcriptase with an endonuclease) that form ribonucleoproteins (RNPs) with L1 RNA that can access the nucleus. L1 ORF2p can initiate retrotransposition via target-primed reverse transcription (TPRT). The working model of TPRT involves L1 ORF2p EN nicking genomic DNA at a target endonuclease cutting motif sequence (3′-AA/TTTT-5′) to liberate a short stretch of polyT to base pair with L1 RNA polyA to form a primer-template structure that L1 ORF2p RT uses to generate L1 cDNA. The L1 cDNA is then processed into a double-stranded DNA insertion in the genome. B. L1 retrotransposition can result in diverse insertion outcomes containing genomic signature of TPRT: inserted at the EN cleavage motif sequence (3′-AA/TTTT-5′) containing a polyA sequence at the 3′ end, and flanked by variable length target site duplications (TSD). These outcomes include full-length insertions and commonly inactivating variants such as 5′ truncated insertions and 5′ inversion insertions. C. Validation of the Tet-On L1 expression system stably integrated in p53-/- hTERT RPE-1 cells. Shown are immunoblotting analyses of L1 encoded proteins ORF1p and ORF1p and vinculin as loading control from cell lysates from Tet-On L1 or Tet-On Luciferase p53-/- hTERT RPE-1 cells treated with DMSO as control or Dox to induce transgene expression. Also, shown are immunofluorescence for L1 encoded ORF1p in Tet-On L1 p53-/- hTERT RPE-1 cells treated with DMSO or Dox. D. A schematic of the experimental approach. Tet-On L1 p53-/- hTERT RPE-1 cells were treated with DMSO or Dox for five days and analyzed immediately via single-cell whole-genome amplification (MDA) followed by whole-genome sequencing (30x): 12 DMSO single cells and 28 Dox single cells. In addition, single cells were sorted after the five-day treatment of DMSO or Dox to generate clonal outgrowths that were analyzed via shotgun (20x): 10 DMSO-treated control clones and 31 Dox-treated clones. Moreover, 1 DMSO-treated control clone and 25 Dox-treated clones were additionally profiled by PacBio long-read sequencing (median 15x). E. Number of *de novo* L1 (upper, *n* = 99) and processed pseudogene (lower, *n* = 235) insertions detected in each clone (n=31) derived from a single cell after L1 expression (Tet-On L1 p53-/- hTERT RPE-1). The insertion count in every clone is classified based on their sequence structure including full-length, 5′-truncated, or 5′-inverted. Also, shown is the percentage of each type of L1 or processed pseudogene insertions as pie charts. F. Length distribution of the inserted sequences of L1 (upper) or processed pseudogene insertions (lower), including only full-length and 5′ truncated insertions. The insertion length (excluding the polyA sequence) is calculated from breakpoints in the source sequence (L1 or mRNA) and further validated by long reads. G. Sequence logo plots of genomic integration sites of L1 and processed pseudogene insertions (starting site of TPRT).

First strand synthesis in L1 retrotransposition occurs via ORF2p-mediated target-primed reverse transcription (TPRT)^25^. The working model involves ORF2p EN nicking genomic DNA at a 3′-AA/TTTT-5′ sequence or similar motifs to liberate a short-stretch of polyT DNA with a 3′-OH end that anneals to the L1 RNA polyA to form a template-primer duplex (**Figure 1A**)^3,12,26,27^. L1-encoded ORF2p RT then reverse transcribes the L1 RNA to synthesize L1 cDNA (first-strand synthesis)^28^, which is resolved into double-stranded DNA as an insertion in the genome through a multi-step process that is not completely understood. Newly integrated L1s display three sequence features^29,30^: (1) insertion at a flexible 3′-AA/TTTT-5′ EN cleavage motif; (2) polyA sequences at the 3′ end of the inserted sequence; and (3) flanking short, variably-length duplications of the genomic DNA integration site, referred to as target-site duplications (TSDs) (**Figure 1B**). These sequence features must be accounted for in models of the integration mechanism, and the precise molecular steps of integration are not yet fully characterized^12,13,31,32^. For example, whether ORF2p makes the second staggered cleavage of the opposite DNA strand with ‘fill-ins’ to ultimately create TSDs and whether it completes second-strand synthesis have not been directly demonstrated. Additionally, how the target site DNA ends are tethered together to limit double-strand DNA (dsDNA) breakage and long-range rearrangements, and what mediates the DNA end-repair ligation reactions are unknown. Moreover, L1 retrotransposition can result in diverse insertion outcomes (**Figure 1B**), including full-length copies capable of further retrotransposition and common L1 inactivating outcomes such as 5′ truncations and 5′ truncations with 5′ inversions (**Figure 1B**). Key determinants of those different outcomes, the mechanisms by which they are formed, and sequence features associated with each remain incompletely understood.

Much of our current understanding of the landscape of L1 insertional mutagenesis is derived from either heritable insertions in the germline or somatic insertions in cancers, which are both influenced by selective pressures^20,21,29,33^. Previous studies of *de novo* L1 insertions in cultured cells have largely focused on mapping sites of integration using targeted sequencing approaches that recover only the 3′ junctions of *cis* insertions^34,35^. These approaches have relied mostly on short-read sequencing and therefore do not resolve the complete insertion sequences. They also cannot reveal L1-mediated *trans* insertions of mRNAs (processed pseudogenes) or of non-autonomous transposons. To overcome these limitations, we applied short-read and long-read whole-genome sequencing (WGS) analyses to L1 expression models to characterize the landscape of insertional mutagenesis by the retrotransposon. This approach enabled unbiased discovery of *de novo* L1 insertions and processed pseudogenes, precise sequencing of breakpoint junctions at both ends, and reconstruction of complex insertion structures inaccessible to targeted short-read sequencing approaches.

Here, we found all insertion types had 3′ junctions as expected for the TPRT mechanism (*i.e.*, inserted sequences containing polyA tails and occurring at consensus 3′-AA/TTTT-5′ sites). In contrast, we uncovered distinct TSDs and 5′ junction features for different types of insertion outcomes, suggesting different mechanisms for resolving each type in the genome. Many of these 5′ junctions have strong microhomology signatures, and we show here that purified L1 ORF2p RT can perform microhomology-mediated annealing followed by bidirectional DNA synthesis *in vitro.* Our findings suggest that L1 ORF2p annealing and extension functions during TPRT may also be key to resolving the 5′ end problem. Lastly, we catalog many processed pseudogene insertions and infrequent, complex insertion events caused by recombination between cellular RNAs and L1 during retrotransposition involving L1 RT template jumping/switching. Together, these findings provide a comprehensive landscape of the insertional mutagenesis produced by L1 retrotransposition and insights into TPRT insertion resolution.

## RESULTS

### Whole-genome sequencing in L1 expression models

To comprehensively characterize the genomic alterations caused by L1, we developed a series of L1 expression systems and coupled these to whole-genome sequencing. We focus here on canonical and variant insertions and report on large-scale genome rearrangements in a separate manuscript^36^. Notably, our prior work indicated that p53 inactivation is required for cell proliferation after L1 expression^37^. We therefore introduced a Tet-On system containing a codon-optimized sequence^38^ of human L1 in p53-/-, hTERT immortalized RPE-1 cells, established a clonal cell line, and confirmed inducible expression of L1-encoded proteins ORF1p and ORF2p by doxycycline treatment (Dox) via immunoblotting along with uniform ORF1p induction by immunofluorescence (**Figure 1C**). Using this system, we treated cells with Dox to induce L1 or with DMSO as a control for five days and collected single cells (n=28 Dox, n=12 DMSO) for single-cell whole-genome amplification (MDA) and sequencing (30x coverage) (**Figure 1D, Figure S1**). In parallel, we sorted single cells and cultured clonal outgrowths (n=31 Dox, n=10 DMSO) from which we extracted genomic DNA for short-read WGS (20x) (**Figure 1D**). We additionally profiled 25 Dox clones and one DMSO clone with long-read PacBio HiFi WGS (**Methods**). As an additional approach to express L1 in cells, we used an L1-GFP retrotransposition reporter^39–41^ composed of a codon-optimized L1 sequence(ORFeus-Hs)^38^ with a 3′ UTR insert that generates a GFP cassette upon retrotransposition (**Figure S2A**). Accordingly, GFP expression then marks a population of cells with L1 insertions, and we confirmed that retrotransposition as indicated by the reporter depends on ORF2p endonuclease and reverse transcriptase activities (**Figure S2B**) as previously reported^3,28,40,41^. We performed the L1-GFP reporter assay in parental p53-/-, hTERT immortalized RPE-1 cells and sorted GFP (+) or GFP (-) single cells to establish clonal outgrowths (n=29 GFP+, n=5 GFP-) which we then used for short-read WGS (20x) (**Figure S2C-D**).

We performed comprehensive mutation discovery (retrotranspositions^42,43^, single-nucleotide substitutions (SBS), short insertions/deletions (INDEL), chromosomal rearrangements, and DNA copy-number alterations) using bioinformatic workflows described previously^44^. We found two types of genomic alterations induced by L1 expression: large-scale genome rearrangements (that we report in a separate manuscript^36^) and insertions derived from retrotransposition, which are the focus in this study. We found no appreciable differences in the occurrence of either SBS or INDEL alterations in the L1 samples versus control samples (**Figure S3**, **Figure S4**). This observation contrasts with a recent study that reported an association between somatic L1 insertions and 1 bp deletions in T homopolymers (signature ID2) in lung cancer genomes^45^. Thus, our findings show L1 expression does not directly lead to elevated INDELs with the ID2 signature concurrent with retrotransposition, and the observed association may indicate two independent mutagenic processes.

### Landscape of L1 insertions

Our strategy to use a codon-optimized sequence of human L1 (ORFeus-Hs)^38^ allows us to induce reproducibly detectable levels of ORF2p expression, readily identify *de novo* insertions derived from the transgene sequence, and distinguish these from retrotransposition of endogenous L1 sequences. To comprehensively detect *de novo* insertions, we applied xTea (inclusive of L1, other retrotransposon insertions and processed pseudogenes)^42^ and sideRETRO (for processed pseudogenes)^43^ in our short-read sequencing datasets (**Methods**). We used PacBio long reads to verify mapping calls, determine precise DNA breakpoints, and resolve the complete insertion sequences (**Methods**). From long-read data, we mapped the locations of the 11 integrated Tet-On L1 constructs (**Figure S5**), which were all integrated at the known TA dinucleotide sites targeted by Sleeping Beauty DNA transposase^46^.

We detected *de novo* insertions of L1 (ORFeus-Hs transgene) in both single cells and clones expanded from single cells only after induction of L1 expression. Among 31 clonal samples, we found that 28 (90%) acquired one or more L1 insertions with an average of 3 insertions per clone (**Figure 1E**). A minor subset of insertions was full-length (10/99, 10%), reconstituting an intact copy of the L1 transgene (5147 bp, lacking the 5′ UTR promoter and the 3′ UTR) (**Figure 1E-1F**). Most insertions exhibited 5′ truncations without 5′ inversions (hereafter called 5′ truncations: 76/99, 77%,) with a median length of 572 bp (**Figure 1E-F**). We also detected 5′ truncations with 5′ inversions (hereinafter called 5′ inversions: 12/99, 12%) and an isolated example of a full-length insertion with a 5′ inversion (**Figure 1E**). Both 5′ truncations and 5′ inversions are well-known frequent inactivating outcomes of L1 retrotransposition^29,30^, rendering the integrated L1 sequence defective for retrotransposition. Indeed, the vast majority of L1 sequences in our genome are 5′ truncated ^33,47,48^. Similar to the clones, among the 28 single cells induced with L1 and sequenced, we found 24 (86%) acquired one or more L1 insertions with an average of 3 insertions per cell (**Figure S1**), which implies that cloning of single cells did not significantly bias recovery of insertions. Most insertions exhibited 5′ truncations without 5′ inversion (69/83=83%) with a median length of 625 bp, while a minor fraction of insertions was full-length (10/83, 12%). The rest of the insertions were 5′ inversions (4/83, 5%) (**Figure S1**). Importantly, all L1 insertions contained polyA tails and showed enrichment of the integration target sequence (5′-TT/AAAA-3′) (**Figure 1G, Figure S1D**), consistent with the preferred cleavage motif and priming site of ORF2p during TPRT^3,34,35^.

We observed a similar pattern of insertion outcomes in our GFP (+) clones (**Figure S2,** Supplementary **Table 1**). However, the average number of L1 insertions was 10 insertions per clone, three times higher, likely due to selection for GFP (+) cells. Notably, the GFP reporter requires a minimum insertion length of ∼1.5 kb plus polyA tail for activity, and thus the short insertions that comprise the vast majority of all L1 events are not measured by GFP positivity but are detected via WGS. For example, one GFP negative clone contained seven L1 insertions (**Figure S2D**), all of which were 5′ truncations less than 1.5 kb in length and thus incompletely incorporating the GFP reporter cassette. In general, we found most L1 insertions to be 5′ truncations shorter than 1 kb (**Figure 1F**, **Figure S1B**).

Together, these results are consistent with the landscape of somatic L1 insertion outcomes detected in cancer genomes^20,24^, where most insertions having 5′ truncations and internal rearrangements are rendered incompetent for retrotransposition, and only a minor subset fully reconstitute copies of L1. Together, these results show that our model of L1 expression captures many outcomes consistent with known L1 biology.

### Landscape of processed pseudogene insertions

Although L1-encoded ORF2p can reverse transcribe non-coding retrotransposon RNAs or mRNAs as processed (spliced) pseudogenes *in trans* ^15–19^, ORF2p is known to have *cis* preference for the RNA molecule that encoded it^19,49^. Here, because we used WGS to identify insertions, we detected insertions generated *in trans* in an unbiased manner (i.e., without *a priori* knowledge of the retrotransposed sequence). Regarding endogenous retrotransposons, we only detected eight *Alu* (*AluYb8, AluYe5, AluYi6,* and *AluYa5*) and one SVA (SVA_B) insertions in total in our clonal samples (2% of all insertions, Supplementary **Table 1**), which is consistent with the known low retrotransposition frequency of non-coding retrotransposons in cancer genomes^23^. We did not identify new endogenous L1 insertions in our clonal samples, likely because L1Hs is not abundantly expressed. Indeed, we did not detect L1 encoded ORF1p at baseline in RPE-1 cells (**Figure 1C**).

We also recovered an unexpectedly large number of insertions of processed pseudogenes (retrocopied mRNAs) in clonal samples derived after Tet-On induced L1 expression. Indeed, most clones contain one or more processed pseudogene insertions with an average of 7 events per clone (**Figure 1E**). In contrast to L1 insertions, we found a high proportion of pseudogene insertions appear to have been derived from full-length mRNAs (144/235, vs 10/99 for L1, p<10^-19^, Fisher’s exact test, **Figure 1F**). In addition, one third (71/235, 30%) of processed pseudogene insertions exhibited 5′ truncations with a median length of 1198 bp (versus 77% of 5′ truncated L1 insertions with a median length of 572 bp, p<10^-14^ for % of truncated insertions, Fisher’s Exact test, p<10^-4^ for length distribution, Mann-Whitney test).

A subset of processed pseudogene insertions exhibited 5′ inversions (20/235, 8.5%) similar to what is seen with L1, where 10/99 insertions were 5′ inverted (p=0.67, Fisher’s Exact Test, **Figure 1E-F**). Like L1 insertions, all processed pseudogene insertions were enriched at genomic loci harboring the known EN target motif (5′-TT/AAAA-3′) and contained polyA tails (**Figure 1G**). Similar to clonal samples, we found that directly sequenced single cells also contained processed pseudogene insertions with an average of 4 events per cell, and again, the majority are full-length events (**Figure S1**). Lastly, in contrast to the Tet-On system, sorted GFP (+) clones from the GFP-AI reporter system were more likely to contain L1 insertions (316 versus 99, p<10^-4^, Mann-Whitney test). Still, they were not enriched for processed pseudogene insertions, with only 11 out of 29 clones containing one or more events (**Figure S2D**).

In contrast to previous studies using targeted L1 sequencing or genetic reporters that only marked a single target mRNA driven by L1 in *trans*^18,35^, our use of WGS enabled us to recover processed pseudogene insertions in an unbiased manner. The Tet-On L1 (ORFeus-Hs) transgene lacks both the 5′ UTR and 3′ UTR sequences of L1, whereas the L1-GFP reporter transgene retains the native 3′ UTR sequence, albeit interrupted by the GFP reporter cassette. These results indicate that the presence of the 3′ UTR sequence in L1 is not required for retrotransposition but may aid in ORF2p *cis*-preference. The codon-optimized L1 (ORFeus-Hs) transgene also produces ∼3-fold higher ORF1p and ∼40-fold higher ORF2p than the native L1RP sequence^38,50^. The higher ORF2p levels and/or the recoding of the L1 RNA sequence in this system may have compromised mechanisms that normally promote *cis* preference. Our findings that a L1 expression construct without 3′ UTR can robustly undergo retrotransposition are consistent with several other studies^38,40^, but these prior examples used targeted genetic assays that could not detect pseudogene insertions. In summary, the high frequency of pseudogene insertions was unexpected and may indicate that *cis* preference relies on the 3’ UTR, other RNA sequence features altered in recoding the native L1 RNA, and/or the stoichiometry of L1 RNA-ORF1p-ORF2p expression levels^19,50,51^.

### Sense Alu sequences in 3’ UTRs and mRNA expression levels explain processed pseudogene insertions

We next characterized sequence features of processed pseudogene insertions (n=235). First, we examined mRNAs that became sources of processed pseudogenes. We found that these tended to be highly expressed in our cell line (**Figure 2A**, p=2×10^-4^, gene set enrichment analysis), indicating that prevalent mRNAs are most likely to engage with ORF2p and become retrotransposed. To evaluate whether this observation holds in naturally-occurring conditions conducive to L1 activity, we reviewed mRNA expression levels of genes (TCGA lung squamous cell cancer expression data^52^) that were found to be somatically-acquired as pseudogenes in 4 lung squamous cell cancer (LUSC) genomes with a high rate of retrotransposition^24^; processed pseudogenes were similarly enriched for highly expressed genes (**Figure 2B**, p=0.007, gene set enrichment analysis). Together, these observations indicate that mRNA prevalence is a key determinant for pseudogenization. We also examined whether retrotransposed pseudogene mRNAs had retroelements embedded in their 3′ UTR, and found that approximately 27% of these mRNAs contain *Alu* sequences in the sense direction with RNA transcription (**Figure 2C**, p<10^-16^, X^2^ test). *Alu* RNA is known to be able to co-opt ORF2p, and these results indicate that internal *Alu* sequences may also mediate ORF2p-mRNA interactions^53^.

**Figure 2.**
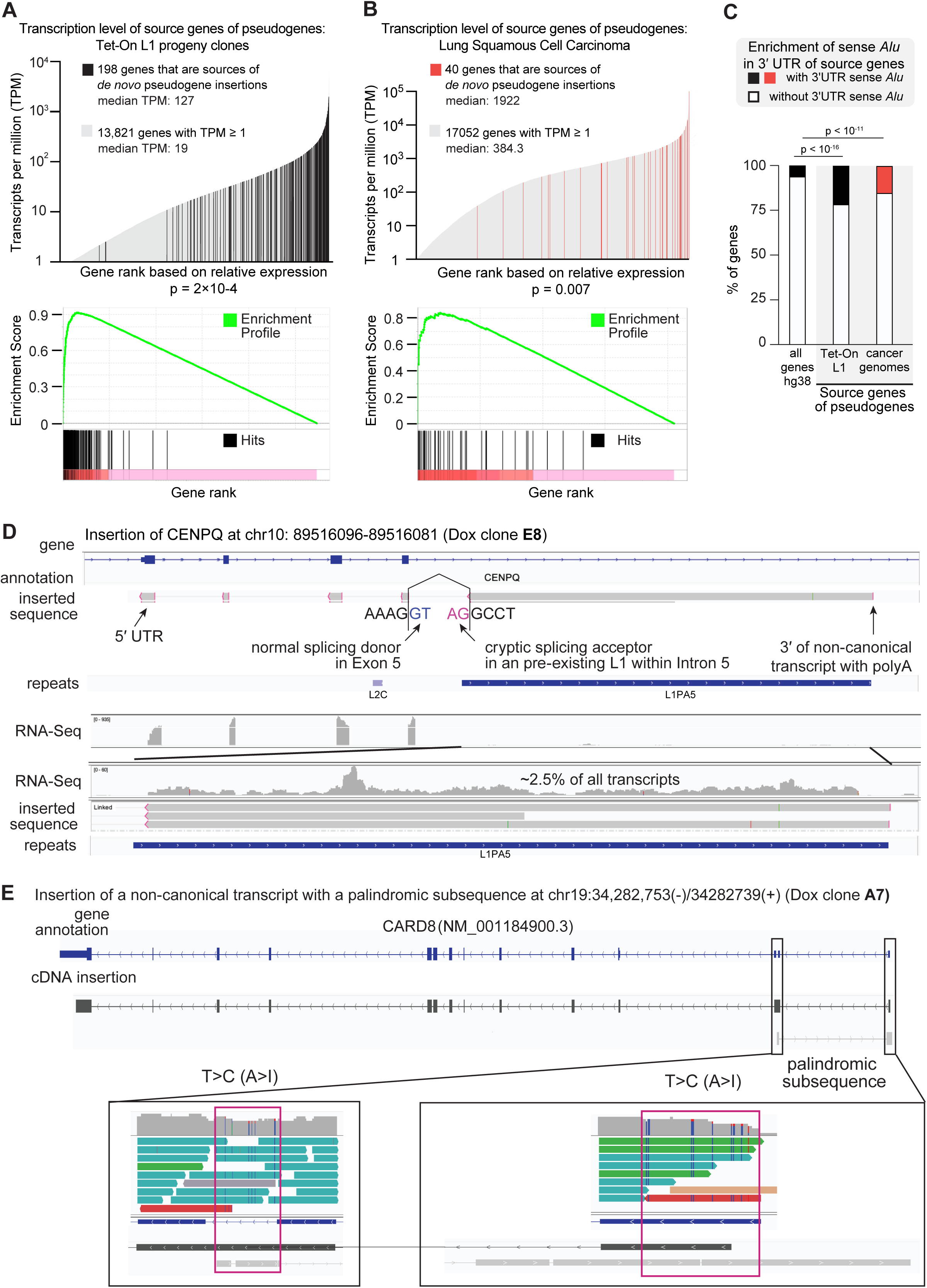
Features of processed pseudogene insertions. A. Pseudogene insertions are derived from highly expressed source genes in our L1 expression model. Shown are the transcripts-per-million (TPM) values of endogenous genes with (black) and without (gray) *de novo* pseudogene insertions in Tet-On L1 p53-/- hTERT RPE-1 cells treated with Dox to induce L1 expression. Except for one insertion of *PLCL1* with TPM=0.61, all the remaining *de novo* pseudogene insertions are derived from endogenous genes with TPM >1. The median TPM value for the 198 genes used as source for one or more pseudogene insertions is 127 in comparison to the median TPM of 19 for the remaining 13,821 genes that did not result in de novo pseudogene insertions. P-value = 2x 10^-4^ using custom gene set enrichment analysis (GSEA). B. Pseudogene insertions are derived from highly expressed source genes in human cancers (Lung Squamous Cell Carcinoma, LUSC). Shown are the median transcripts-per-million (TPM) values of endogenous genes from 484 LUSC cancers from TCGA categorized based on whether these genes were sources of processed pseudogene insertions (n=40) detected in four LUSC cancer genomes analyzed with long-read WGS^24^. The source genes are highlighted in red, whereas the remaining genes are highlighted in gray. The median TPM value for the 40 genes corresponding to one or more pseudogene insertions is 1922 in comparison to the median TPM of 384.3 for the remaining 17,052 genes with TPM ≥1. P-value = .0072 using custom GSEA. C. Marked enrichment of pseudogene insertions from source genes with sense *Alu* sequences in the 3′-UTR. In the human genome, 6.6% of genes have sense *Alu* sequences in the 3′-UTR (n=3922/59308). In contrast, for source genes of pseudogene insertions detected in our L1 experimental model, 27.7% have sense *Alu* sequences in the 3′-UTR (n=51/184, p<10^-16^, X^2^ test), and in a recently published analysis of 10 cancer samples^24^, 18% of source elements for pseudogenes have sense *Alu* sequences in the 3’ UTR (n=26/145), p<10^-11^, X^2^ test). D. A processed pseudogene insertion derived from a non-canonical RNA transcript from the *CENPQ* gene. Shown is an example derived from Dox clone E8 showing that a rare, mis-spliced, non-canonical RNA transcript was reverse transcribed into the genome as a processed pseudogene insertion. The insertion is supported by multiple long reads and contains typical TPRT sequence features. The exons of the gene are shown in dark blue bars, the inserted sequence is represented in gray bars. The expression of the rare, non-canonical RNA transcripts was validated by RNA-seq data from parental RPE-1 cells. In this example, the inserted sequence contains the retention of intronic sequence, which is flanked by a canonical splicing donor of an exon of *CENPQ* and a cryptic splicing acceptor within a L1 element (L1PA5) in the intron of *CENPQ*. The inserted sequence (gray bars) contains the 5′ UTR of *CENPQ*, exons of *CENPQ* and intronic sequence containing the L1 sequence with a polyA tail, which suggests that reverse transcription was initiated at the 3′ end of the L1 sequence. Three additional similar examples are depicted in Figure S6. Insertion of these rare transcripts instead of the canonical transcripts suggests a preferred interaction between ORF2p and mRNAs with subsequences from L1 at the 3′ end E. A processed pseudogene insertion contains single base substitutions due to ADAR editing. Shown is an example of a processed pseudogene insertion containing base substitutions (T>C) likely due to ADAR1 editing detected in Dox clone A7. The clustered substitutions are restricted to a palindromic sequence near the 3′-end of an aberrantly spliced *CARD8* transcript (gray bars showing alignment of the inserted sequence). The base substitutions being restricted to inverted sequences (palindromic subsequence) found within the inserted pseudogene sequence implicates a double-strand RNA substrate that was targeted by ADAR1 prior to retrotransposition.

We further identified rare, unusually spliced RNA isoforms containing intronic or downstream retrotransposon sequences including L1 that were reverse transcribed into the genome as processed pseudogene insertions (**Figure 2D**, **Figure S6**). In one example, we found a pseudogene insertion derived from a minor *CENPQ* RNA isoform containing an intronic L1 sequence (**Figure 2D**), which was generated by splicing between the splice donor (GT) of exon 5 and a cryptic splice acceptor (AG) within an L1 element (L1PA5) in an intron of *CENPQ*. The polyA sequence at the 3′ end of the L1 of the chimeric *CENPQ* insertion suggests transcription of the mis-spliced transcript terminated immediately after the L1 sequence (4165 bp) and that reverse transcription initiated at the 3′ end of the L1 sequence. Three additional similar examples are depicted in **Figure S6**. Insertion of these rare transcripts instead of the abundant canonical transcripts suggests a preferred interaction between ORF2p and chimeric mRNAs containing retrotransposon sequences.

Finally, we identified three instances of pseudogene insertions containing clustered T>C substitutions (**Figure 2E**, **Figure S7**). These substitutions were restricted to inverted sequences such as inverted *Alu* repeats found in the inserted mRNA sequences, consistent with ADAR editing (A>I) of double-stranded RNA intermediates^54,55^. Notably, ADAR1 is a known molecular dependency when L1 expression is induced in this experimental system ^37^. In summary, the high expression of mRNAs and the presence of sense-stranded A*lu* elements embedded in their 3′ UTR may promote their pseudogenization by L1 ORF2p.

### Sequence features at the target sites of L1-mediated insertions

In contrast to many prior studies which selectively sequence the 3′ end junctions of L1 insertions^34,35^, our use of long-read WGS enabled us to characterize the features of the 5′ end junctions of each insertion type (**Figure 3A**), which informs mechanisms for integration beyond the initial steps in TPRT. These include the length of target site alterations such as duplications (TSDs) and deletions (**Figure 3B**), and the presence of microhomology or non-templated, short insertion sequences at the 5′ junctions (**Figure 3C**, **Figure 3D**) and the internal inversion junctions for 5′-inversions (**Figure 3C**, **Figure 3F**).

**Figure 3.**
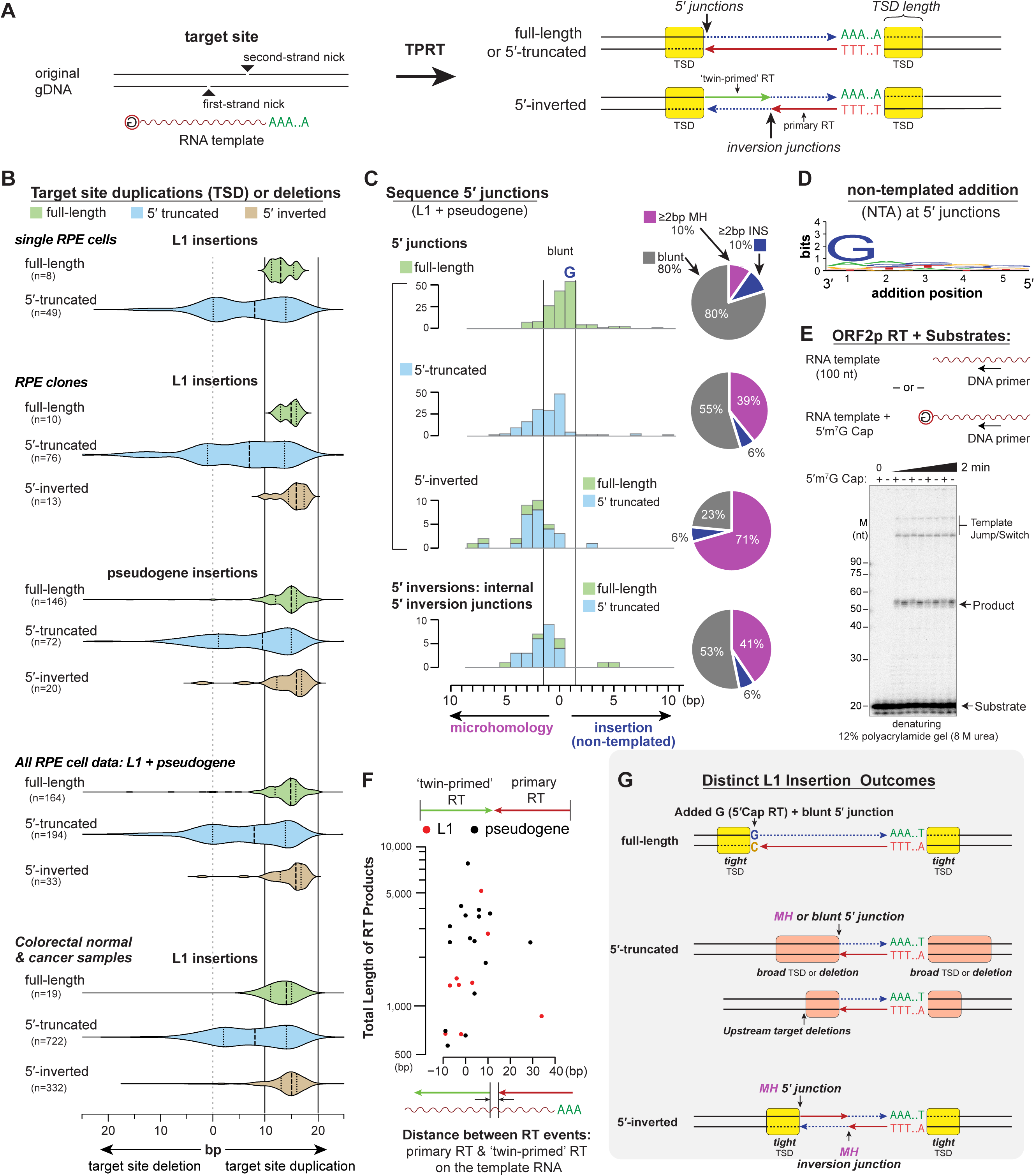
Sequence features of L1-mediated insertions. A. A schematic highlighting variable sequence features of insertion outcomes from L1 retrotransposition, including the length of target site duplications, length of target site deletions, and the presence of microhomology or untemplated insertion sequences at the 5′ junctions of insertions and the internal inversion junctions of 5′ inversions. B. Length distribution (x-axis) of the target site alterations including duplications or deletions flanking L1 and pseudogene insertions, based on their sequences, including full-length (green), 5′-truncated (blue)and 5′-inverted (brown) insertions from single cell samples or clonal samples derived from the Tet-On L1 RPE-1 cell line after L1 expression (See Figure 1D), as well as from normal and cancerous colorectal epithelial samples^20^. For the colorectal samples, the full-length events were derived from both normal and cancer colorectal epithelial samples, whereas the 5′ truncations and 5′ inverted insertions were only derived from normal colorectal epithelial samples. Dotted line represents insertions with 0 bp alteration to the genomic target site where TPRT initiated after first-strand nick. Insertions with target site duplications are plotted to the right of the dotted line and insertions with target site deletions are plotted to the left of the dotted line. C. Length distribution (x-axis) of microhomologies or untemplated insertion sequences detected at 5′ junctions of both L1 and pseudogene insertions (full-length, 5′-truncated or 5′-inverted insertions) or at the internal inversion junctions of 5′-inverted insertions. (*Left*) Bar plots and (*Right*) pie charts showing the frequency and percentage of each type of insertion with 5′ junctions containing microhomology (≥2 bp MH), ≥2 bp non-templated insertions (INS), and near blunt (including 1 bp MH or INS). (*Bottom*) Bar plot and pie chart showing the frequency of inversion junctions of 5′-inverted insertions containing microhomology (≥2 bp MH), ≥2 bp non-templated insertions (INS), and near blunt (including 1 bp MH or INS). D. Logos plot of the non-templated insertion sequences detected at the 5′ junctions of both L1 and pseudogene insertions. E. Primer extension assay of purified L1 ORF2p RT with RNA template with or without 5′ G cap pre-annealed to radiolabeled 20-nt DNA primer. Reactions were performed with 25 nM pre-annealed RNA template/DNA primer and 25 nM L1 RT in a medium containing 50 mM NaCl, 5 mM MgCl_2_, and 25 mM Tris-HCl, pH 7.5. The reactions were initiated by adding a dNTP mix (final concentrations 1 mM dATP, dTTP, dCTP, dGTP) and incubating at 37°C for up to 2 min. The products were analyzed in a denaturing 12% polyacrylamide (8 M urea) gel, alongside a labeled ssDNA biomarker (Supplementary Table 4). F. A scatter plot of the total insertion size (y-axis, primary RT + ‘twin-primed’ RT) and the distance between inner breakpoints with respect to the mRNA template (x-axis, *d:* distance between the end of the first RT and the start of the twin primed RT) of 5′-inverted insertions for L1 and processed pseudogenes. G. Summary of the sequence features at the 5′ junctions of full-length, 5′-truncated and 5′-inverted insertions, as well as the sequence features of the internal inversion junctions of 5′-inverted insertions, including the length of target site duplications, length of target site deletions, and the presence of microhomology or untemplated insertion sequences.

First, we found that each insertion type is flanked by TSDs with distinct length distributions (**Figure 3B**). For full-length insertions, we observed TSDs of 12-18 bp with little deviation from this range for L1 and processed pseudogene events (**Figure 3B)** in both clonal and single-cell samples. In contrast, 5′ truncated insertions showed more broadly variable target site alterations, including shorter TSDs (<10 bp) or target site deletions (0-20 bp) (**Figure 3B**). Similar to full-length insertions, 5′-inversions showed a narrow range of 12-18 bp TSDs (**Figure 3B**). To corroborate these findings, we analyzed the TSDs of somatic L1 insertions in normal and cancerous colorectal epithelial samples^20^ and found that both full-length and 5′-inverted insertions also contained discrete TSDs, whereas somatic 5′-truncations showed variable target site alterations (**Figure 3B**, bottom), consistent with our experimental observations.

We found that each insertion type contains distinct sequence features at its 5′ junctions (**Figure 3C**). First, we noted full-length insertions frequently contain 1 bp G insertions at the 5′ junctions, likely corresponding to a position where the reverse transcribed mRNA template has a 5′ 7-methyl-Gppp cap moiety (5′ m^7^G Cap, **Figure 3C-D**). Because other RTs including viral RTs and yeast Ty1 and Ty2 retrotransposon RTs can directly copy the cap base sequence^56–58^, we tested whether L1 RT could potentially reverse transcribe the 5′ m^7^G on RNA template to make this extra G. We previously showed that highly purified L1 ORF2p RT (residues 238-1061, including tower, fingers-palm thumb, and wrist domains, also referred to as ‘ORF2p core’) is highly active *in vitro* in primer extension assays^12^. We therefore tested what L1 RT would do when reaching the 5′ end of an RNA template with or without enzymatically added 5′ m^7^G Cap. The results show that L1 RT efficiently incorporates an extra nucleotide when the 5′ m^7^G Cap is added, while retaining the expected larger products from template jumping/switching^12^ (**Figure 3E**). These results indicate that, when reaching the 5′ m^7^G cap, ORF2p may use it as a template to add an extra minus-strand C, resulting in a G insertion at the 5′ junctions of full-length insertions.

Examining microhomology at these junctions, 90% of 5′ junctions of full-length insertions did not show microhomology between reverse-transcribed sequences and the target genomic DNA (**Figure 3C**, top). This suggests that the completed full-length cDNA and the liberated genomic DNA end after second-strand cleavage are joined/resolved with minimal alterations, as would be expected if second-strand nicking happens after completion of first-strand synthesis^12,25^. In contrast, 5′ truncated insertions often had microhomology (≥2 bp) at their 5′ junctions (39%), suggesting microhomology is used in the resolution of the truncated cDNA to the genomic DNA end for a subset of 5′ truncated insertions (**Figure 3C**).

For 5′ inversions, we have identified sequence features consistent with the twin-priming model proposed to describe the formation of these insertions (**Figure 3A**)^59^. The model posits that the inverted sequence of a 5′ inversion is the product of a second RT reaction initiated from a top-strand genomic DNA 3′ end priming internally to an RNA template that initiated TPRT^59^. For example, the microhomology feature is prominent for the 5′ junctions of 5′-inverted insertions (71% with ≥2 bp MH, **Figure 3C**), supporting that the secondary RT is primed using microhomology-mediated annealing internally to the RNA template. This observation is reminiscent of the microhomology-mediated annealing of the polyT ssDNA and the L1 RNA polyA for initiating TPRT at the 3′ junction. Moreover, the internal junctions of 5′ inversions also often contained microhomology (41%) (**Figure 3C**), suggesting that the two inverted RT products in 5′ inversions are joined head-to-head using microhomology. Lastly, 5′ inverted sequence and the 5′ truncated sequence from each 5′-inverted insertion map in close proximity to the respective RNA template and often contain short (1-10 bp) deletions (22/32) or duplications (10/32) at the inversion junction (**Figure 3F**), suggesting the twin-primed RT (5′ inverted segment) is primed adjacent to the end of the primary RT (*i.e.*, the 3’ not inverted segment). To summarize, the second ‘twin priming’ event initiates in close proximity to the end of the initial RT termination.

Together, these observations invoke a coordinated mechanism for full-length insertions wherein: (1) structural constraints limit the position of the second strand (top strand) DNA nick^12,31^, and (2) the 3′-OH generated at the second nick is preserved (not processed) to result in this narrow range of TSD sizes (**Figure 3G**). For 5′-truncations, end processing of the liberated genomic DNA end after second strand DNA cleavage may result in short TSDs or deletions, although flexible placement of the second strand DNA cleavage may also contribute to variable target site alterations. For 5′-inversions, the discrete TSD size distribution seen for these events suggests that the secondary RT is primed directly following the staggered top strand nick, with limited end processing of the 3′ genomic DNA overhang to produce a narrow range of TSD sizes. Lastly, our observations strongly suggest that microhomology is used in the resolution of 5′ truncations and 5′ inversions, in contrast to full-length insertions that lack microhomology at their 5′ junctions, together implicating distinct mechanisms of resolution for the different classes of L1 insertions into the genome.

### Complex insertions consisting of multiple reverse transcription products

In addition to simple insertions, we identified several types of complex, non-canonical insertions derived from retrotransposition. For one, we identified complex 5′ inversions containing additional internal rearrangements (**Figure 4A, Figure S8**). Based on the strand orientation of the reverse transcribed sequences in the insertion relative to their orientations within the mRNA template, we suggest that a subset of complex events were generated from variations of twin-priming that give rise to 5′ inversions (**Figure 4A, Figure S8**). For example, we identified an insertion containing three adjacent, but non-overlapping subsequences derived from the *GREM1* mRNA (**Figure 4A**). The inserted sequences that are 5′- and 3′-most in the mRNA (red and green lines) are in opposing orientations in the insertion, which is consistent with the twin-priming model for the formation of a 5′ inversion. Namely, the left genomic DNA breakpoint (63,606,166) that joins the polyT sequence (complementary to the polyA tail) identifies the ancestral 3′-end nicked and extended by ORF2p (dark red arrow); the right genomic DNA breakpoint (63,606,150) identifies the ancestral 3′-end on the opposite strand that underwent twin-priming (green arrow). The middle subsequence (orange) shares directionality with the twin primed RT reaction (5′ inverted segment) and may have been reverse transcribed after an internal ORF2p template switch to result in a tripartite insertion. This type of variation of 5′ inversions was also recently described in cancer genomes analyzed with long-read sequencing^24^.

**Figure 4.**
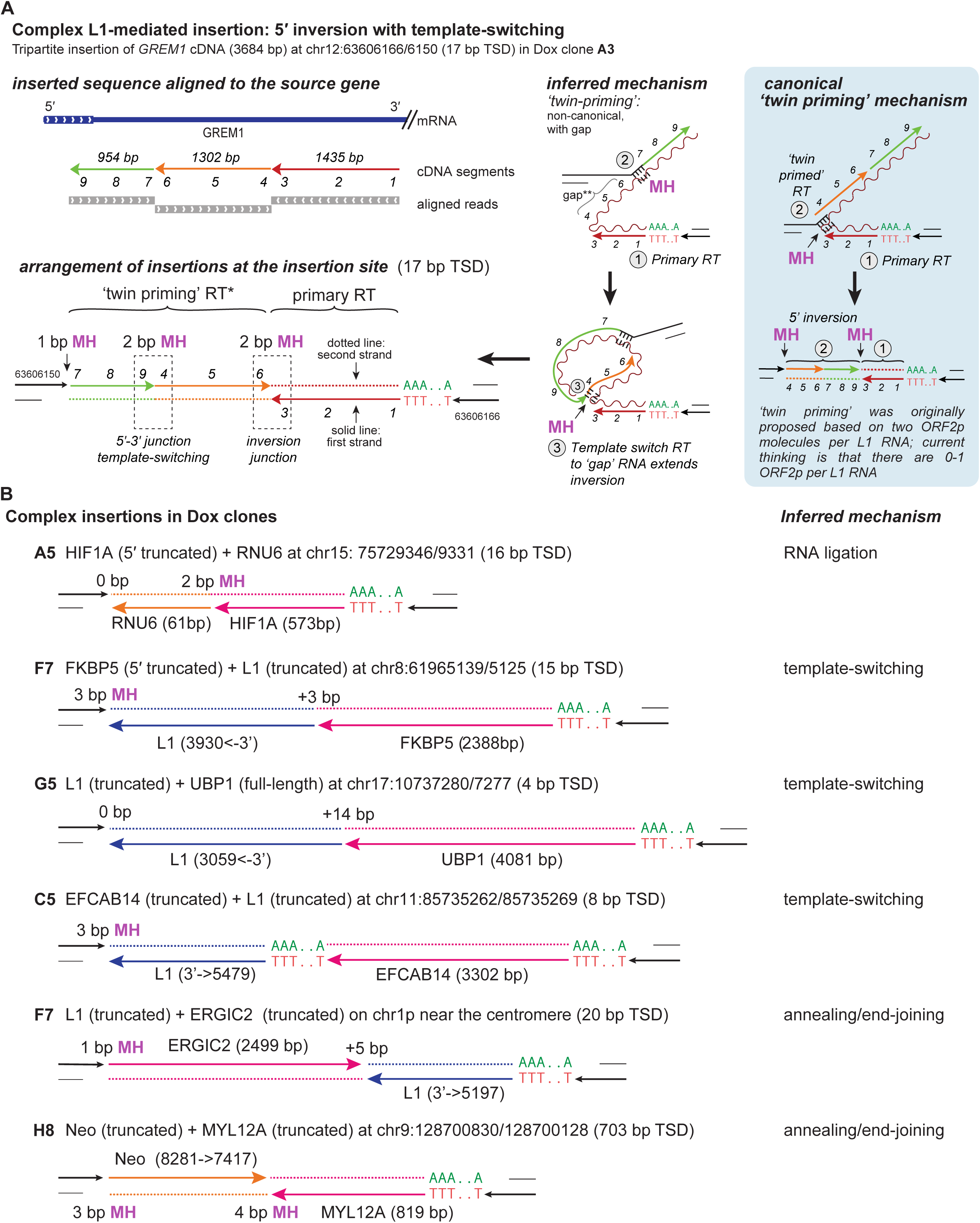
Complex insertion outcomes from retrotransposition. A. Long-read sequencing reveals internal rearrangements detected in 5′ inversion insertion events derived from the same RNA template generating a non-overlapping tripartite insertion. Shown are predicted strand coordination between insertions generated by template-switching during RT or from ligation/annealing of two cDNA ends illustrated by a tripartite insertion of the *GREM1* cDNA in Dox clone A3. *Left:* (*Top*) Alignment of the inserted sequence to the source gene (*GREM1*) reveals three pieces of reverse-transcribed sequences (green, orange, and red arrows); (*Bottom*) arrangement of the three RT sequences at the insertion site determines that the red sequence with polyT is generated by the primary TPRT reaction on the forward strand (chr12:63606166); the orange and the green sequences are generated by twin-primed RT reacting extending the genomic DNA end on the reverse strand (chr12:63606150). The parallel orientation between the orange and green insertions indicates a template-switching event during RT, whereas the opposite orientation between the red and orange insertions implies an annealing between ssDNA ends or a ligation between dsDNA ends. Microhomology (MH) and untemplated insertions (+) are annotated at each junction. *Right:* Shown are schematics of the canonical model for twin-priming that gives rise to a 5′ inversion insertion and a non-canonical variation of the twin-priming model that could give rise to 5′ inversion insertions with internal rearrangements. B. Shown are insertions derived from reverse transcribing multiple RNAs. Selected examples of complex insertions containing sequences from more than one template source. All examples display TSD and polyA features like insertions derived from one template source. The arrangement of insertions is shown on the left, with the inferred mechanism (RNA ligation, template-switching or annealing/end-joining) annotated on the right. The insertions in F7 are completely resolved by long reads; the insertion in C5 is assembled based on junctions detected from short reads. The presence of micro-homology (e.g., ‘2 bp MH’ for two base pair microhomology) or untemplated insertions (‘+5 bp’ for an insertion of five base pairs) is annotated at all junctions except the polyA junctions.

We found additional variations of 5′ inversions (**Figure S8**). For example, we found two L1 insertions containing polyA sequences at the 5′ junctions in addition to the 3′ junctions where TPRT is initiated (**Figure S8A**). We suggest a likely mechanism for this is also a variation of twin-priming, wherein the genomic DNA end with a 3′ overhang generated after second-strand cleavage is primed in the 3′ end of the L1 polyA sequence (**Figure S8A**), resulting in a 5′-inverted insertion with polyA sequences at both insertion breakpoints. Moreover, we found 5′ inverted insertions containing an inversion of the target genomic DNA sequence at the 5′ junction (**Figure S8B**).

In addition to insertions derived from a single RNA template, we identified multiple examples of insertions containing reverse-transcribed sequences from two or more RNAs (**Figure 4B**). Here, we represent inserted sequences derived from L1 in blue lines and processed pseudogenes in magenta lines. These can be grouped based on the relative orientation of the inserted sequences (represented by arrows reflecting the 5′ to 3′ direction of the first cDNA strand). When two inserted sequences have the same orientation, they may arise from one continuous RT event with template-switching between different mRNAs^12^ or from RNA ligation preceding TPRT as was previously described for U6-3′ L1 chimeric insertions^60^. When the two inserted sequences are in opposing orientations, these may arise from a second priming event, such as the twin priming mechanism^59^, but where the twin-primed reaction is templated from a different RNA than the RNA template used for the initial TPRT, this can result in two RT products ligated head-to-head to resolve the chimeric insertion. In addition, we found a complex 5′ inversion example containing additional RT products derived from distinct RNA transcripts that were captured in the inversion junction (**Figure S8C**). Consistent with these experimental observations of insertions involving multiple RNA templates, our group recently published a comparative genomics study reporting an expanded repertoire of inserted L1 recombination events with host RNAs in the human genome^61^ beyond the well-known U6-3′ L1 chimeric insertions^60^. These observations suggest that many diverse RNAs can recombine with L1 to produce L1 chimeric insertions during retrotransposition.

### Evidence of cleavage of L1 insertion intermediates in cells

We found three 5′ truncated insertions containing additional large genomic DNA fragments or reverse transcribed cDNAs captured at their 5′ junctions (**Figure 5, Figure S9**). In one example, we found a 5′ truncated pseudogene insertion (in magenta) derived from *DAZAP2* inserted in chr10 (in gray) with several genomic DNA fragments and RT products incorporated at the 5′ junction (**Figure 5**), and which also involved a ∼ 1kb target site genomic deletion. The two genomic DNA fragments from chr1 (in gold) are consistent with an origin from retrotransposition intermediates that failed to complete insertion and instead were cleaved and processed into DNA fragments, one of which contains a reverse transcribed product (in magenta) from the *SH3BP4* RNA transcript. A similar mechanism could have given rise to the DNA fragment derived from the genomic deletion in chr10 (102191082-1391). These observations provide direct evidence of retrotransposition intermediates being cleaved from the genome by the host DNA repair machineries in cells, which has been proposed by several studies^62–64^. The mechanistic origin of the chr2 sequence (in blue) could not be determined. We attribute these alterations at the 5′ junction of 5′ truncated sequences to DNA end processing of an untethered genomic DNA end after the top strand cleavage. Taken together, our observations highlight diverse non-canonical outcomes resulting from retrotransposition.

**Figure 5.**
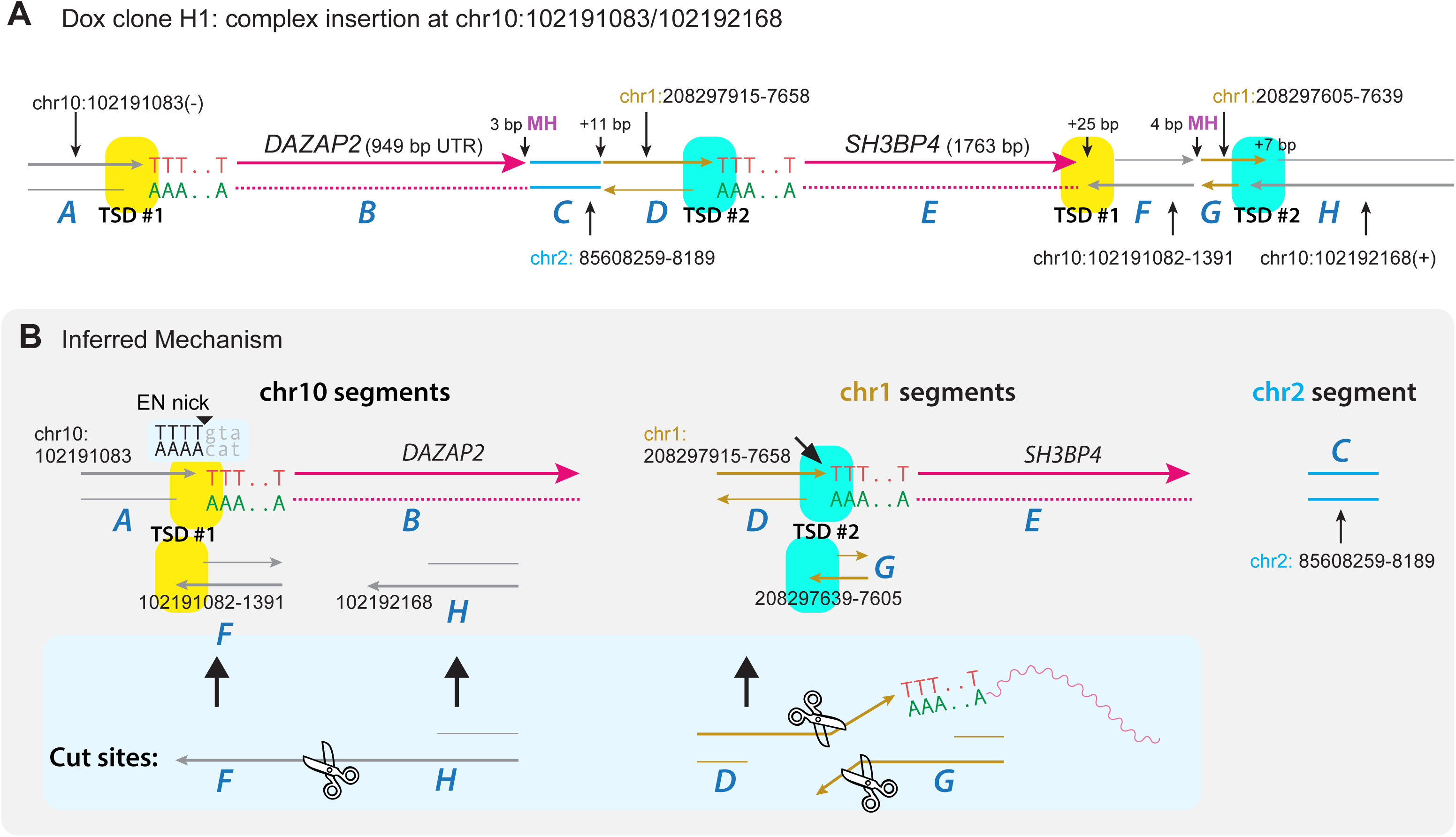
Evidence of cleavage of L1 insertion intermediates in cells. A. A 5′ truncated insertion captured additional cleaved cDNA products and four distal genomic DNA sequences at the 5′ junction. B. Inferred mechanism of insertion. A 5′ truncated pseudogene insertion derived from *DAZAP2* (in magenta) containing several DNA fragments and RT products captured at the 5′ junction in chr10 (in gray), which also contains a ∼ 1kb genomic deletion. The two genomic sequences from chr1 (in gold) are consistent with an origin from a retrotransposition intermediate that failed to insert in chr 1 and instead was cleaved into DNA fragments one of which contains a reverse transcribed product from *SH3BP4* (in magenta). A similar mechanism could have given rise to DNA fragments derived from chr10 (102191082-1391). The origin of the chr2 sequence (in blue) cannot be determined.

### L1 ORF2p RT promotes microhomology-mediated end-joining and 3′-extension in vitro

Because L1 ORF2p RT is closely related to a bacterial group II intron RT and a domesticated group II-intron-like G2L4 RT that were shown to function in DNA double-strand break repair (DSBR) via MMEJ^65–67^, and because our sequencing analysis revealed that microhomology annealing likely plays a critical role in the 5′ resolution of certain L1 RT-mediated insertions (**Figure 3**), we tested if L1 RT could directly carry out MMEJ reactions. We previously showed that L1 RT efficiently extends pre-annealed DNA primers as short as 5 nt on DNA or RNA templates^12^. We purified a WT and catalytically inactive L1 RT (L1 encoded ORF2p RT core (residues 238-1061)) for comparison with a purified bacterial group II intron GsI-IIC RT (**Figure S10A**). We also confirmed that the purified L1 RT has no inherent or contaminating nuclease activity **(Figure S10B and S10C)**.

We first tested whether L1 RT could function in DSBR via MMEJ using 5′-^32^P-labeled partially double-stranded symmetric DNA substrates that have 15-nt single-stranded 3′ overhangs ending with or without complementary 4-nt microhomology sequences and analyzed the products on non-denaturing polyacrylamide gels (**Figure 6A and 6B**). We found that L1 RT efficiently generates time-dependent products in the size range expected for microhomology-mediated strand annealing of 3’ terminal microhomologies followed by fill-in DNA synthesis (**Figure 6B**). MMEJ reactions with 3’-terminal -CCGG-3’/3’-GGCC- sequences were more efficient than those with 3’-terminal -TTAA-3’/3’-AATT sequences, reflecting more stable base-pair interactions. In the absence of 3’-terminal microhomologies, less abundant bands of different sizes were formed, possibly reflecting inefficient annealing of shorter internal microhomologies, “snapback” DNA synthesis for shorter bands, and end-to-end template switching for longer bands (**Figures 6B**). We next tested substrates with asymmetric different length 3’ overhangs terminal sequences, with asymmetric 3’ termini and obtained similar MMEJ products with efficiency dependent on complementary 3’ termini **(Figure S10D**). MMEJ products were generated most efficiently depending on the melting temperatures of the annealed terminal microhomology and limited products were still seen when 3’ microhomologies were not present (**Figure 6B, S10D**), suggesting L1 RT can exploit other short internal microhomologies and/or add non-templated nucleotides to the 3′ overhangs that are complementary to the opposite strand. Importantly, catalytic inactivation of L1 RT by active site mutations (D702A:D703A, FADD to FAAA mutant, **Figure S10A**) completely abolished microhomology-mediated strand annealing with DNA extension *in vitro* as well as L1 retrotransposition in cellular assays (**Figure 6C, S10E**). Together, these findings show that annealing of short microhomologies promotes rapid DNA extension by L1 RT and that L1 RT extension can stabilize annealing of short microhomologies.

**Figure 6.**
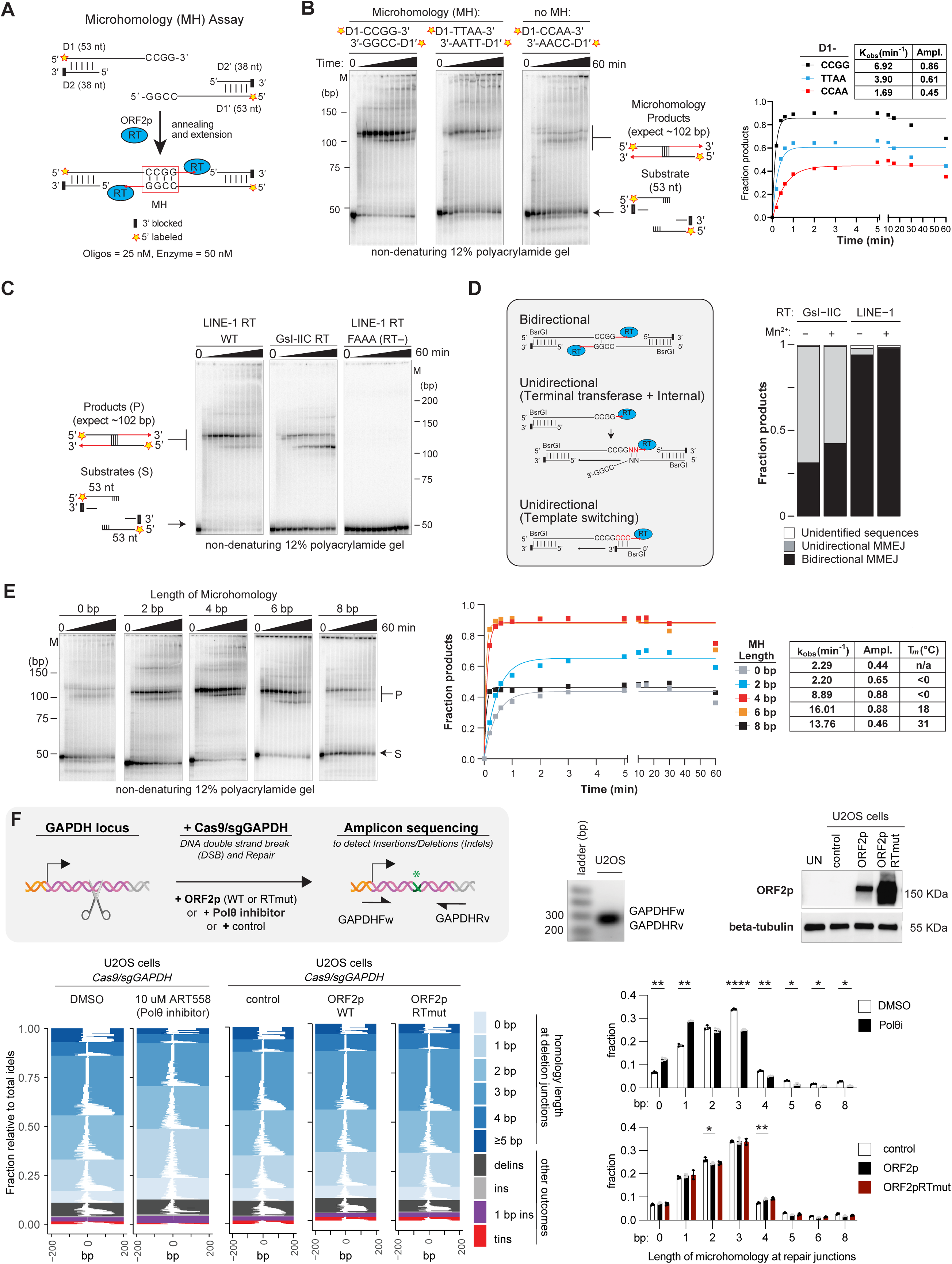
L1 ORF2p RT can perform microhomology-mediated end joining. A. Schematic of MMEJ *in vitro* assay. Shown are pre-annealed partially double-stranded DNAs having 15 nt 3′ overhangs (D1/D2 and D2’/D1’) ending with complementary microhomologies (-CCGG-3′/3′-GGCC-). The pre-annealed oligonucleotides are denoted D1/D2 (left side) and D2’/D1’ (right side), with D1 and D1’ having 5′-radiolabels (star) and D2 and D2’ having inverted dTTP blocked 3′-ends. B. *In vitro* MMEJ assays of purified L1 ORF2p RT with pre-incubated partially double-stranded DNAs having 3′ overhangs with complementary (-CCGG-3′/3′-GGCC- or -TTAA-3′/3′-AATT-) or non-complementary (-CCAA-3′/3′-AACC-) 3’ sequences. *Left.* Reactions were performed with 25 nM partially double-stranded DNAs and 50 nM L1 RT in a medium containing 50 mM NaCl, 5 mM MgCl_2_, and 25 mM Tris-HCl, pH 7.5. The reactions were initiated by adding a dNTP mix (final concentrations 1 mM dATP, dTTP, dCTP, and dGTP) and incubating at 37°C for up to 60 min. The products were analyzed in a non-denaturing 12% polyacrylamide gel, alongside a Low Molecular Weight DNA Ladder (New England Biolabs) run in a parallel lane. *Right.* The plots and table to the right of the gels show the fraction of labeled substrates converted to products between 100 and150 bp and rate constants (k_obs_) and amplitudes (Ampl.) for initial products (break point in x-axis) obtained by fitting the data to a one-phase rate equation (see Methods). Labeled oligonucleotides and all bands above the expected size of 102 bp were quantified for calculation of product fractions. *Middle.* Schematics showing the predicted Products (P) and Substrates (S). Stars indicate 5′ ^32^P-label. C. *In vitro* MMEJ assays of purified L1 ORF2p RT, GsI-IIC RT, and a catalytically inactive L1 RT mutant D702A:D703A (FAAA) with pre-annealed DNA substrate having 3’ overhangs with complementary microhomologies (CCGG-3′/3′-GGCC) on non-denaturing 12% polyacrylamide gel. D. High-throughput sequencing of products generated by L1 encoded ORF2p RT or GsI-IIC RT with pre-annealed DNA substrate having 3’ overhangs with complementary microhomologies (CCGG-3′/3′-GGCC). The schematic shows the different types of products identified by high-throughput sequencing, including one resulting from bidirectional DNA synthesis, one resulting from unidirectional DNA synthesis, and another resulting from non-templated nucleotide addition to the 3’ overhang of the DNA substrate that anneals internally for unidirectional DNA synthesis. *Right*, stacked bar graphs summarizing the proportions of different types of products generated by L1-encoded ORF2p RT or GsI-IIC RT. E. Influence of microhomology length for L1 ORF2p RT MMEJ *in vitro*. *Left*, L1 encoded ORF2p RT was incubated with DNA substrates having 3’ overhangs with complementary microhomologies of different length ranging from 0 to 8 bp (substrates shown in Figure S10F). Reactions were performed as in panel B. The products were analyzed in a non-denaturing 12% polyacrylamide gel. The plots and table to the right show rate constants and amplitudes as described in panel B. F. Impact of ORF2p on repair outcomes of a Cas9-mediated DNA break *in vivo*. *Top left.* Experimental approach to sequence DNA repair outcomes of a Cas9-mediated DNA break in U2OS cells transfected with a plasmid expressing Cas9 and a sgRNA targeting the GAPDH locus (sgGAPDH) plus treatment of DMSO vehicle control or a small molecular inhibitor for Polθ (10 µM ART558) or plus transfection of an empty vector control or a plasmid expressing full-length monocistronic WT or RT mutant (RTmut, D702Y) ORF2p. *Top right.* Representative *GAPDH* amplicons derived from U2OS cells. Also, ORF2p immunoblots from U2OS cells transfected with a control empty vector or plasmid expressing monocistronic WT or RTmut ORF2p. *Bottom left.* Shown are representative tornado plots summarizing each type of mutagenic repair outcomes relative to all mutagenic repair outcomes recovered at the Cas9-mediated DNA break in the GAPDH locus in U2OS cells after transfection with the Cas9/sgGAPDH plasmid and treatment with DMSO as vehicle control or with 10 µM ART558 (Polθ inhibitor), or with empty vector control or a plasmid expressing full-length monocistronic WT or RTmut ORF2p. The tornado plots represent each repair outcome as a horizontal bar grouped by type and color coded; the height of each bar reflects the fraction of each outcome relative to the total mutagenic repair outcomes (indels) in each experimental condition (y-axis). Repair outcomes are aligned to sequences upstream and downstream of the Cas9-mediated DNA break at the *GAPDH* locus (x-axis). End joining outcomes containing deletions from the expected Cas9-mediated DNA break are shown in blue bars with varying shades depending on the presence of microhomology at the junctions. Deletions with insertions (delins) are shown in dark gray bars. Deletions with templated insertions are shown in red bars (tins). Repair outcomes containing insertions either 1 bp or longer than 1 bp are shown in purple or light gray bars, respectively. *Bottom right.* Shown are the frequencies of all deletion events categorized based on the presence of microhomology at the deletion junction from the mutagenic repair outcomes at the Cas9-mediated DNA break in the *GAPDH* locus in U2OS cells after co-transfection with a plasmid expressing Cas9/sgGAPDH and treatment with DMSO as vehicle control or with 10 μM ART558 (Polθ inhibitor), or with empty vector control or a plasmid expressing full-length monocistronic WT or RTmut ORF2p. n=3 independent transfections. p-values were calculated by comparing DMSO versus Polθ inhibitor frequencies using Student’s t-test with Holm-Šidák correction or by comparing frequencies to WT ORF2p within each category using a two-way ANOVA with Dunnett’s correction for multiple comparisons.

For further analysis, we performed next-generation sequencing (NGS) of the DNA products generated *in vitro* by L1 RT using substrates with 3′-CCGG microhomologies for one hour (**Figure 6D**). This was done by ligating all products of an *in vitro* MMEJ reaction into a *Bsr*GI-linearized plasmid and transforming the plasmid into *E. coli* for completion of DNA repair^65^. The sequencing showed that nearly all products synthesized by the L1 RT annealed the CCGG microhomologies at the 3′-end of overhangs, followed by filling in single-stranded gaps by bidirectional DNA synthesis *in vitro* or in *E. coli* (**Figure 6D**). For L1 RT, only a small proportion of additional products were characterized as having templated unidirectional DNA synthesis without a microhomology at the junction. These may reflect terminal transferase addition of nucleotide(s) complementary to another region of the substrates followed by annealing and extension (**Figure 6D**). In contrast, GsI-IIC RT produced less than 50% of bidirectional products and generated more than 50% of unidirectional MMEJ products *in vitro* by adding non-templated nucleotides followed by template switching to the shorter oligonucleotides that form a partially double-stranded DNA (**Figure 6D**). These findings indicate that MMEJ and rapid single-strand gap filling by L1 RT are highly efficient *in vitro* and likely *in vivo*.

Most MMEJ products were generated rapidly (<2 min) and consumed a high proportion of the labeled substrate, then decreased in abundance at longer time points (>10 min, *e.g.*, **Figure 6B and C, S10D**), together with the appearance of additional higher molecular weight products, likely reflecting template switching between completed products by L1 RT. This decrease was not seen for bacterial GsI-IIC RT, which binds tightly to nucleic acid substrates (**Figure 6C**), suggesting that L1 RT has a more efficient and more promiscuous template-switching activity. This L1 RT template-switching activity may be critical in forming chimeric insertions identified in our unbiased detection of *de novo* insertions by WGS (**Figure 4**).

To determine the optimal length of microhomologies annealed by L1 RT, we performed MMEJ assays with pre-annealed DNA substrates having 3′ overhangs without a 3’ terminal microhomology (0 bp) or with varying lengths of 3’ terminal microhomology (2, 4, 6, 8, bp) (**Figure 6E**, schematic of substrates shown in **Figure S10F**). We found that the MMEJ products were most robustly generated *in vitro* by L1 RT when the DNA substrates had 2 to 6 nt microhomologies. These results are consistent with our detection of short 2 to 4 bp microhomologies at 5′ junctions of L1 insertions including 5′-truncations and 5′-inversions (**Figure 3**). MMEJ reactions with annealed microhomologies >4 bp resulted in fewer higher molecular weight products resulting from secondary template switches (**Figure 6E**). In summary, these findings indicate that L1 ORF2p RT can robustly anneal single-stranded DNA with short microhomologies for DNA repair followed by rapid templated DNA extension bidirectionally.

### The influence of ORF2p RT on the repair outcomes of chromosomal breaks in vivo

Finally, we sought to address whether ORF2p expression could alter repair outcomes of DNA double-strand breaks (DSBs) in cells. To address this, we examined repair of a Cas9-mediated DSBs in cells by transfecting U2OS cells with a plasmid expressing both Cas9 and a sgRNA targeting the *GAPDH* locus (sgGAPDH) followed by amplification of the targeted locus for NGS analysis; this allowed profiling of all the insertion and deletion outcomes, including those mediated by microhomologies via MMEJ (**Figure 6F, S11**). To validate that we could recover repair outcomes mediated by MMEJ, we first examined repair outcomes of the Cas9-mediated DNA break in cells treated with a small molecule inhibitor (10 µM ART558) of DNA polymerase θ (Polθ; **Figure 6F, S11A**), which is an error-prone DNA polymerase encoded by the *POLQ* gene in humans that is known to promote error-prone repair outcomes of DSBs using microhomologies^68,69^. Consistent with previous studies^70,71^, we found that Polθ inhibition using ART558 treatment versus a DMSO vehicle control significantly reduced the frequency of repair outcomes mediated by 3, 4 and ≥ 5 bp of microhomologies while increasing the frequency of repair outcomes with 0 or 1 bp of microhomologies (**Figure 6F, S11A**), as expected based on an increased reliance on canonical nonhomologous end joining (c-NHEJ) that promotes DNA DSB repair via blunt end joining^70,72^. These results demonstrate that Polθ promotes DSB repair outcomes using microhomologies in human cells, as previously shown^70,71^.

To address whether ORF2p impacts the frequency of DSB repair outcomes using microhomologies at the *GAPDH* locus, we performed the same assay in cells co-transfected with an empty vector control plasmid or a plasmid expressing monocistronic WT or RT mutant (D702Y) full-length ORF2p (**Figure 6F, S11B**). Importantly, we confirmed that we can express both WT and RTmut ORF2p in cells, although RTmut ORF2p was expressed at a much higher level than WT ORF2p (**Figure 6F**). In contrast to Polθ inhibition, we found that WT ORF2p expression caused a modest but statistically significant increase in repair outcomes mediated by 4 bp microhomologies (**Figure 6F).** Out of the ten most common repair outcomes, we found ORF2p expression was associated with a small but statistically significant increase in the frequency of deletions mediated by 3 nt (CCG) or 4 nt (CGCC) microhomologies (**Figure S11B**). These effects were also seen with expression of the ORF2p RTmut (**Figure S11B**), likely reflecting that the highly abundant RT mutant protein could impact DNA repair strand annealing independent of its RT activity. A previous study showed that bacterial G2L4 and Group IIC intron RT active site mutants had a lower but detectable DSBR activity *in vivo*^65^, consistent with a residual strand annealing activity of the mutant proteins. The higher DSBR activity of the L1 ORF2p active site mutant may be due to its much higher-level expression than WT ORF2p (**Figure 6F**).

To ensure L1 ORF2 RT was recruited to the induced DSB, we fused the ORF2p RT core (residues 238-1061) to Cas9 and expressed the Cas9-ORF2p-RTCore fusion protein with the sgGAPDH in U2OS cells and performed amplicon analysis (**Figure S12A, S12B**). From this experiment, we found that Cas9-ORF2p-RTCore fusion protein did not shift the frequency of most repair outcomes mediated by microhomologies as compared to Cas9 alone (**Figure S12C**). However, Cas9-ORF2p-RTCore modestly increased the frequency of a deletion event mediated by 4 bp microhomology (CGCC), an effect that was reduced with a RT mutant version of the fusion protein (Cas9-ORF2p-RTCoreMut) (**Figure S12D**). Notably, we found that Cas9-ORF2p-RTCore fusion proteins were inefficiently expressed relative to the Cas9 counterpart. Nonetheless, we specifically focused our analyses on mutagenic repair outcomes ensuring we only assayed events that were repaired after Cas9 cutting, which helps normalize to the reduced expression of the Cas9-ORF2p fusion.

Lastly, as an additional approach, we examined the impact of ORF2p on the frequency of a more comprehensive set of end-joining repair outcomes between two Cas9-mediated DNA DSB ends^73^ (**Figure S13**). Namely, this assay^73^ uses sgRNAs targeted after the promoters of both *GAPDH* (active) and *CD4* (inactive) genes located ∼250 kb apart on chromosome 12; repair of the resulting pair of DNA DSBs often results in deletion of this ∼250 kb segment, and expression of the *CD4* gene from the *GAPDH* promoter with diverse GAPDH-CD4 repair junctions (**Figure S13A**). Using this assay, we can profile the frequency of mutagenic repair outcomes including junctions containing short indels (a subset likely mediated by MMEJ), as well as precise ligation of the DSB ends (likely mediated by C-NHEJ). We performed this assay in CD4-negative U2OS cells transfected with an empty vector control plasmid or a plasmid expressing monocistronic WT or RT mutant ORF2p. The induced CD4+ cells were detected by immunostaining and isolated by fluorescence-activated cell sorting (FACS) to amplify the GAPDH-CD4 junctions for NGS analysis (**Figures S13B-D**). Similar to our previous results, ORF2p did not shift the frequency of repair outcomes based on the length of microhomology at the junctions (**Figure S13E**). However, we found that ORF2p expression decreased the proportion of precise end-joining events without indels (**Figure S13E-F**), while two of the top ten most common end-joining outcomes involving deletions mediated by 4 bp (TCAC) or 2 bp (CC) of microhomology modestly increased with ORF2p expression (**Figure S13F).** Collectively, these data show that ORF2p expression can promote specific MMEJ-mediated DSB repair outcomes in cells associated with resolution of TPRT intermediates with short microhomologies, in agreement with findings for bacterial G2L4 and GII RTs^65^, but does not drastically shift the overall frequency of other MMEJ-mediated DSB repair outcomes *in vivo*.

## DISCUSSION

L1 retrotransposition has written over a third of our genome, and non-canonical outcomes of L1 activity including insertional mutagenesis, DNA damage, structural rearrangements, and chromosomal instability are increasingly implicated in cancer development and progression^23,24,36,74^, yet the underlying mechanisms remain poorly characterized. Our integrated genomic and biochemical analyses provide insights into the molecular processes of L1 retrotransposition and reveal mechanisms underlying non-canonical L1 mutagenesis. Our high-fidelity RPE-1 epithelial model system together with comprehensive long-read sequencing analysis allowed us to analyze an unprecedented number of full-length L1 and pseudogene insertion events (n=183; recent publications include n=18^24^, and n=19^20^ insertions, respectively). This analysis revealed that each insertion type, *i.e.*, full-length, 5′-truncations, and 5′-inversions, showed (1) distinct target site duplication (TSD) patterns; and (2) distinct microhomology signatures at their 5′ junctions, implicating distinct means of resolving the “5′ end problem” in each case (**Figure 7**). We show ORF2p can perform MMEJ reactions *in vitro* and suggest this inherent MMEJ activity of ORF2p is critical in 5′-junction resolution. A key finding in these data was that full-length insertions are fundamentally different from both 5′ truncations and 5′ inversions when considering both the 5′ junction structure and TSD pattern. It is possible that these common, inactivating insertion outcomes are the result of host factors disrupting L1 retrotransposition, which would have multiple mechanistic implications.

**Figure 7.**
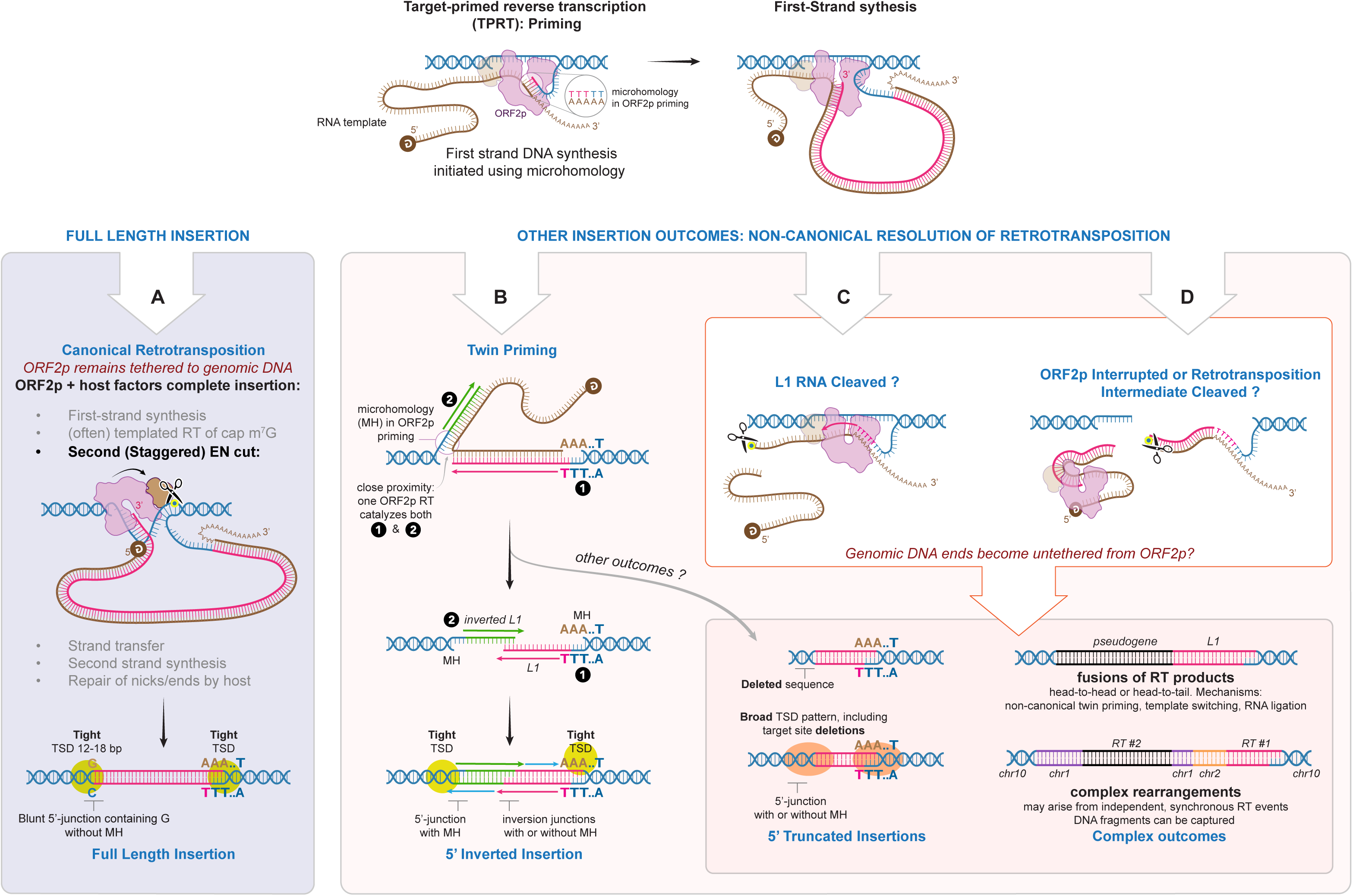
ORF2p uses MMEJ in key steps of retrotransposition for the integration of insertions in the genome. L1 retrotransposition is initiated by ORF2p via TPRT (*Top*): ORF2p EN cuts target DNA (3′-AA/TTTT-5′) to liberate a 3′-OH at a T-rich sequence that is annealed to the polyA tail by ORF2p RT using microhomology (MH) to prime first-strand cDNA synthesis. Distinct insertion outcomes each contain unique sequence features that inform mechanisms of resolution (*Bottom*). A. **Canonical full-length insertions**: ORF2p, potentially with host factors, completes an uninterrupted insertion. Our evidence suggests second strand synthesis can be completed by ORF2p, with structural constraints resulting in the second “top strand” EN nick within ∼12-18 bp of the initial nick. A strand transfer reaction and second strand synthesis complete the reaction, and the host ligates nicks/ends. Common 1bp G insertions at the 5′ junction of full-length are from ORF2p reverse transcription of the 5′ m^7^G in L1 RNA. In contrast to full-length insertions, our working model is that ORF2p is interrupted for other insertion outcomes. B. **Twin priming explains 5**′**-inverted insertions**: in our updated model, when RT of the first strand is interrupted but ORF2p remains locally bound to the template RNA, a new, second RT event is primed using microhomology against a liberated gDNA 3′-OH from the ‘top’ strand after second strand cleavage, which is supported by the strong MH signature at the 5′ junction of 5′-inverted insertions. These two RT events occur in close proximity on the RNA template, supporting the idea that the same ORF2p RT molecule catalyzes both RT events. C. **5**′ **truncated insertions** likely arise from distinct interruptions from host factors. Possible explanations for truncation include is cleavage of the L1 RNA or cDNA intermediates, or complete dissociation and removal of ORF2p could result from host repair of insertion intermediates. Regardless of truncation mechanism, a strong MH signature at the 5′ junctions of 5′ truncated insertions, supports a model where ORF2p uses MH to catalyze second-strand synthesis. D. For more **complex arrangements**, our observations support a model where the genomic DNA ends become untethered, allowing for DNA processing by host factors. Chimeric head-to-tail insertions derived from multiple RNA templates are generated by ORF2p template jumping/switching. Chimeric head-to-head insertions can be from a variation on twin-priming where the inverted chimeric sequence is primed from a distinct RNA template as compared to the RNA template that initiated TPRT, potentially by a second ORF2p. In extreme cases, untethering may result in chromosomal translocations.

### Mechanistic insights into distinct retrotransposition outcomes

*Full-length insertions* contain tightly constrained TSDs (12-18 bp) and have blunt 5′ junctions, lacking microhomology. These observations are consistent with a coordinated mechanism upon completion of the first-strand synthesis for full-length insertions wherein: (1) ORF2p remains bound to the genomic DNA lesion at the site of TPRT initiation during insertion, (2) structural constraints limit the position of the second (top) strand staggered DNA nick^31^; and, (3) the 3′-OH overhang generated at the second nick is preserved (not processed/cleaved) prior to priming of second strand DNA synthesis, resulting in a narrow range of TSD sizes. A potential explanation for these observations is that ORF2p carries out second strand DNA synthesis (**Figure 7**A) where EN second cleavage initiates an RT strand transfer event, priming second strand synthesis from the single-stranded 3′-OH analogously to TPRT priming of first strand synthesis, as we previously proposed^12^. Whether this is promoted by the RT encountering a 5′ m^7^G cap is unknown. Our results show ORF2p RT can use m^7^G as a template (**Figure 3D-E**), as has been seen with other RTs^56–58^; this may explain why many active L1 5′ UTRs begin with a run of G residues^75^. This model parsimoniously explains both the observed narrow TSDs and the lack of observed microhomology at the 5′ junctions. While we cannot rule out involvement of other second strand polymerases or c-NHEJ in generating blunt 5′ junctions, a major issue is that, given the TSD distribution, there must be tightly constrained fill-ins with protection of the exposed 5′ DNA end.

*5′ inverted insertions* can be explained by an updated twin-priming model^59^, supported by ORF2p MMEJ activity (**Figure 7B**). Because the TSDs of 5′-inversions are identical to full-length insertions, we suggest the second strand cleavage that liberates the genomic DNA 3′-OH is generated by the same structural constraints and similarly protected from DNA end processing. The strong presence of 2-4 bp microhomologies at the 5′ junctions of inversions (**Figure 3C**) is consistent with ORF2p then using this 3′-OH to prime a second twin-primed RT reaction using microhomology upstream of the L1 RNA and with a structure- rather than sequence-based EN cleavage^76^. We also detect the internal junctions of 5′ inversions contain 2-5 bp microhomologies (**Figure 3C**), suggesting that MMEJ is used in the resolution between the inverted cDNA from the twin-primed RT reaction and the cDNA from the initial TPRT. We note that the original twin priming model proposed that two ORF2p molecules are present on the same mRNA, based on prior models with the R2 transposon^77^. However, current thinking for both R2 and L1 is that L1 RNA and ORF1p ribonucleoprotein (RNPs) complexes likely contain zero or one ORF2p^12,50,78^. We thus propose an updated twin priming model in which the first-strand RT reaction is interrupted, leading to second-strand cleavage, and then a second RT priming event immediately ensues using 2-4 bp microhomology by the same ORF2p still bound nearby on the same RNA template. Protection of the 3′-OH that primes that RT would explain the narrow TSD distribution.

*5′-truncated insertions* are the most common outcome of L1 retrotransposition (**Figure 7C**). Similar to 5′ inversions, the strong occurrence of 2-4 bp microhomologies at the 5′ junctions of 5′ truncations (**Figure 3C**) also implicates ORF2p MMEJ activity in the resolution of these insertions into the genome. In contrast to both full-length and 5′ inverted insertions, TSD length is relaxed, and there is a broad range of target site alterations that include (1) 1-20 bp TSDs and (2) target site deletions (**Figure 3B**). These more variable target site deletions/duplications are consistent with models in which the L1 RNA is cleaved before or during TPRT initiation, such as by the exonuclease XRN1^79^ if the uncapped cleaved end of such templates causes more variability in resolution of the 5′ junction. Regardless of the integrity of the RNA, we favor models wherein protection of the 5′ DNA end is compromised and it becomes 1) untethered from the genomic DNA where TPRT was initiated, and 2) processed before joining to the truncated RT product (**Figure 3B, 5**, **S8**, **S9**). Consistent with this model, we detected several complex 5′-truncated insertions which could follow untethering, including inversions, duplications, and/or incorporation of additional genomic DNA fragments or reverse transcribed products at the 5′ junctions (**Figure 7D**). Although the exact mechanisms of 5′ truncation remain to be dissected, we report evidence of cleaved retrotransposition byproducts (single-stranded cDNA intermediates) captured at the 5′-junction of a distinct insertion (**Figure 5**). These observations support a model in which reverse-transcribed products are cleaved by host DNA repair factors, such as the Fanconi anemia pathway via the nuclease XPF-ERCC1, a known suppressor of L1 retrotransposition^62–64^. Notably, a subset of 5′-truncated insertions is reminiscent of full-length insertions in TSD size and blunt 5′ end finishing (**Figure 3B-C**); these may result from RT of pre-cleaved L1 RNAs followed by resolution via mechanisms reminiscent of full-length insertions.

### ORF2p RNA selection preference

ORF2p is known to have strong *cis* preference for its own RNA, with <1% *trans* retrotransposition events in genetic experiments and similar findings in biochemical studies of isolated ORF2p-containing RNPs^19,49,50^. Our unbiased long-read sequencing approach allowed direct measurement of L1-mediated *cis* and *trans* insertions. Unexpectedly, in one of our constructs that lacked the L1 3′ UTR, *cis* preference was markedly relaxed, and a second L1 construct containing the 3′ UTR (albeit interrupted by the GFP-AI reporter cassette) restored *cis* preference (**Figure 1E, S1A, S2D**). The resulting unprecedented number of fully sequenced processed pseudogene insertions enabled us to analyze the determinants of mRNA pseudogenization by ORF2p. High RNA expression levels make it more likely that a transcript will template a pseudogene, consistent with the finding that 20% of pseudogenes in the reference human genome assembly are from highly expressed rRNAs^80^. We also see a striking enrichment for canonical mRNAs containing sense *Alu* sequences in their 3′ UTR (**Figure 2C**), suggesting that like *Alu* itself, internal *Alu* sequences can ‘steal’ ORF2p RT at the ribosome^53^.

### ORF2p MMEJ activity: priming and repair at multiple L1-DNA junctions

We found that ORF2p could robustly perform MMEJ *in vitro*, even more rapidly than its bacterial RT relatives ^65^. We previously showed that ORF2p can prime cDNA synthesis using primers as short as 5 nt^12^; the current results show that microhomology sequences ranging from 2 to 6 nt are robustly annealed and rapidly bidirectionally extended by ORF2p *in vitro* (**Figure 6E**). In cells, we recovered diverse insertions with 5′ junctions with strong 2-4 bp microhomology signature (**Figure 3**). These microhomology features are like those found at the 3′ end of insertions where ORF2p initiates first-strand DNA synthesis by annealing the endonuclease-liberated T-rich genomic DNA primer to the ORF2p RT-bound RNA polyA tail. Based on strong microhomology signatures identified at these L1-DNA junctions, we infer that ORF2p MMEJ activity is likely key for both 3′ and 5′ end resolution for diverse insertions. In contrast to facilitating L1 insertions, expression of full-length ORF2p by itself *in vivo* significantly enhanced DSBR annealing of short (2 and 4 bp) microhomologies but did not drastically impact overall repair outcomes of other engineered DNA DSBs (**Figure 6F**). This observation that ORF2p only impacts a few DSB repair outcomes containing microhomologies suggests ORF2p, unlike Polθ, may not be robustly recruited to canonical DSBs. Consistent with this, ORF2p can exploit sites of DNA damage to cause EN-independent insertions, although this is inefficient^41,74,81^. Notably, we previously showed that EN-independent insertions captured at engineered DNA breaks contain 2 to 6 bp of microhomologies at the 5′ and 3′ junctions^41^, consistent with our hypothesis that ORF2p performs MMEJ for integration of diverse insertions. Like ORF2p, for expression of G2L4 and GII Intron RT by themselves *in vivo*, only a subset of products with short annealed microhomologies was enhanced in vivo although with greater impact than L1 RT^65^. Collectively, these findings indicate that LI RT microhomology annealing largely plays a role in the expansion of truncated or rearranged L1 sequences in the human genome.

## CONCLUSION

We speculate that MMEJ activity by ORF2p likely evolved from that of an ancestral mobile group II intron RT^65^ to the flexibility of the L1 TPRT insertion mechanism for short and often imperfect base pairing between primer and template, and the modest sequence specificity of the L1-encoded ORF2p endonuclease domain that liberates the primer^76^. This allows L1 to access substantial space in the genome. High L1 activity is very toxic to host cells^37,82^, and as we report in other studies including our companion manuscript^36,74^, L1 insertion intermediates are labile DNA lesions that can result in diverse types of L1-mediated genome rearrangements including translocations^36,74^. Similar complex events have also recently been reported for L1 in cancers^24^. ORF2p MMEJ activity may allow ORF2p to repair both 5′ and internal junctions with diverse insertions. ORF2p MMEJ activity may therefore mitigate harm to genome integrity by repairing broken chromosomes when a TPRT event either fails or is interrupted by the host, lessening the negative fitness costs of L1 activity.

## Data Availability

DNA sequencing data from WGS experiments or from *in vitro* MMEJ assays have been deposited to the Sequencing Read Archive (SRA) under BioProject PRJNA1197453 and BioProject PRJNA1431419, respectively. A custom R script to categorize *in vitro* MMEJ products has been deposited in Zenodo: https://doi.org/10.5281/zenodo.18851533.

## AUTHOR CONTRIBUTIONS

C.M.-D., C.-Z.Z and K.H.B. conceived the project. C.M.-D., K.H.B., and C.-Z.Z. designed the cell-based experiments. C.M.-D. performed all the cell-based experiments and analyses of experimental data with support from P.S., J.C.K and E.G. X.Z., J.A.K. and C.-Z.Z performed the insertion analysis with contributions from D.D. and S.T. S. T. performed the mutational signature analysis. S.L. performed the biochemical experiments with support from T.V.E., K.K and A.M.L. S.T. performed the mutational signature analysis. J.Y. performed the analyses of the *in vitro* MMEJ sequencing data. C.H.N and Y.S.J performed the analysis of TSD analysis of somatic L1 insertions in cancer genomes. K.H.B. supervised the experimental analyses. C.-Z.Z. and E.A.L. supervised the insertion analyses. M.T., M.P.R. and A.M.L. supervised L1 RT protein preparations and biochemical studies. C.M.-D. and K.H.B wrote the manuscript with input from all authors.

## ACKNOWLEDGEMENTS

This research was supported by NIH grants R01CA276112 to KHB, EAL, and C-ZZ; R01CA240816, R01CA289390, UG3NS132127 to KHB; DP2 AG072437 to EAL; K08DK129824, R01AG094809, and P20GM156712 MST; R35GM136216 to AML; and R01GM112108 and R01AI189657 to MPR. We are grateful for support from the Suh Kyungbae Foundation to EAL; the Dana-Farber Cancer Institute Innovations Research Fund to KHB. and C-ZZ; Welch Foundation grant F-1607 to AML; a postdoctoral fellowship from the American Cancer Society (PF-22–123–01-DMC) to JAK; and The Rita Allen Foundation, Stand Up to Cancer, the Rhode Island Foundation, and the American Cancer Society to MST. CMD is a Fellow of The Jane Coffin Childs Fund for Medical Research and a recipient of the Charles A. King Trust Postdoctoral Research Fellowship Award.

## METHODS

### Experimental systems of L1 expression

#### Cell culture

Cells were cultured at 37°C in 5% CO_2_ atmosphere with 100% humidity. hTERT-immortalized, p53-/- RPE-1 cells were grown in DMEM/F12 (1:1) and U2OS Flp-In T-REx and HEK293T cells were grown in DMEM, and supplemented with 10% FBS, 100 IU/mL penicillin, and 100 μg/mL streptomycin. For cell lines containing doxycycline-inducible transgene constructs, tetracycline-free FBS (Takara) was used in all culture media, and 1 μg/mL of doxycycline was used to induce transgene expression. U2OS cells were provided by Dr. Jeremy Stark^83^, and RPE-1 cells were provided by Dr. David Pellman^84^.

#### L1 expression systems

We used several plasmid constructs to induce the expression of a codon-optimized sequence of human L1 (ORFeus-Hs) in cells. For the Tet-On expression system in RPE-1 cells, we exploited the Sleeping Beauty DNA transposon system to stably deliver a Tet-On L1 (ORFeus-Hs) cassette, which we previously validated^37^. For this, we transfected hTERT RPE-1 p53-/- cells using Viafect (Progema) with an expression vector for the Sleeping Beauty transposase (pCMV(CAT)T7-SB100), and the donor plasmid containing Sleeping Beauty inverted terminal repeats flanking the inducible Tet-On L1 cassette, and a constitutively expressing rtTA-P2A-NeoR cassette (pCMD20D). Cells were selected with G418, and single cells were sorted to generate a monoclonal cell line (Tet-On L1 RPE-1 p53-/- cells), which we confirmed via immunoblotting of the L1-encoded proteins. Similarly, we also generated a monoclonal cell line containing a Tet-On Luciferase cassette (pCMD26A, Tet-On Luc RPE-1 p53-/-). For transient expression of L1 in RPE-1 or U2OS cells, we used a pCEP4 episomal expression vector that was modified to contain a Puromycin-resistance gene expressed via a CMV promoter and a codon-optimized sequence of human L1 containing a GFP reporter for retrotransposition (pMT527, pCEP4 L1-ORFeus-Hs), which we previously validated^41^. We also cloned retrotransposition mutant versions of the L1 reporter plasmid containing mutations in the encoded ORF2p, including a reverse transcriptase mutant (pLD631, D702Y)^41^ and two endonuclease mutants (pCMD104A, E43A:D145A & pCMD103A, D205G:H230A). See Supplementary Table 2 for a list of plasmids used in this study.

#### L1-GFP reporter assay

We performed the L1-GFP (ORFeus-Hs-GFP) reporter assay for retrotransposition in RPE-1 p53-/- cells or U2OS as previously described^41,85^. Briefly, we seeded 0.8 ×10^5^ cells in 6-well plates (day 1, d 1). The following day we transfected each well using Viafect (Promega) with 1 ug of pCEP4-Puromycin L1-GFP (ORFeus-Hs-GFP) reporter plasmid (d 2): pMT527 (WT), pLD631 (RTmutant-D702Y), pMT1247 (RTmutant-D702A:D703A), pCMD103A (ENmutant-D205G:H230A) or pCMD104A (ENmutant-E43A:D145A). A pCEP4-Puromycin vector expressing a GFP cassette (MT498, pCEP4-GFP) was used to monitor transfection efficiency by assaying the percentage of GFP (+) cells on d 4 by flow cytometry (BD LSRFortessa). Media was changed 12 hours after transfection (d 3). Two days after transfection (d 4), media for cells transfected with the L1 reporter plasmids were supplemented with 1 ug/mL or 5 ug/mL of Puromycin for U2OS or RPE-1, respectively. Cells were then incubated until d 7 when cells were collected and assayed for the percentage of GFP (+) cells by flow cytometry (BD LSRFortessa). Singlets were gated on side-scatter versus forward scatter, and GFP (+) cells were gated on GFP versus autofluorescence (PE). Cells with autofluorescence were detected on a diagonal line, whereas cells showing increased GFP signal were gated above the autofluorescence diagonal line. We normalized the percentage of GFP (+) cells from the cells transfected with the L1 reporter assay to the percentage of GFP (+) cells from cells transfected with the GFP plasmid. See Supplementary Table 2 for a list of plasmids used in this study.

#### Immunoblotting

For Tet-On L1 or Luc RPE-1 p53-/- cells, cells were treated with DMSO or Dox (1 µg/mL) for 5 d and collected for protein extraction. For U2OS cells, cells were transfected with ORF2p expression vectors as indicated and collected after two days for protein extraction. Protein was extracted from cells using radioimmunoprecipitation assay buffer (Boston BioProducts BP-115) supplemented with protease and phosphatase inhibitors (Cell Signaling, 5872S). Gel electrophoresis was performed on protein extracts using 4 to 20% Mini-PROTEAN TGX gels (Bio-Rad, 456-1095). Proteins were then transferred to low fluorescence polyvinylidene difluoride membranes using Trans-Blot Turbo (Bio-Rad). Membranes were blocked using EveryBlot Blocking Buffer (Bio-Rad, 12010020) and probed with primary antibodies for ORF2p (abcam, ab263071(MT49), ORF1p (Millipore Sigma, MABC1152), vinculin (Millipore Sigma, V9131), anti-Flag M2 Antibody (Millipore Sigma, F3165), beta-tubulin (Cell Signaling 2128), followed by secondary antibodies (IRDye 800CW goat anti-mouse IgG, 925-32210; IRDye 680RD goat anti-rabbit IgG, 925-68071; and anti-rabbit IgG horseradish peroxidase (HRP), 7074S). ECL substrate (Thermo Scientific, 34580) was used to develop HRP signals. Immunoblotting signals were detected using the ChemiDoc imaging system (Bio-Rad). See Supplementary Table 3 for a list of antibodies used in this study.

#### Immunofluorescence

For Tet-On L1 cell lines, cells were seeded on #1.5 coverslips and treated with DMSO or Dox (1 ug/ mL) for five days (RPE-1 cells) or three days (U2OS cells). U2OS cells were washed with PBS and treated with pre-extraction (20 mM HEPES, 50 mM NaCl, 1 mM EDTA, 3 mM MgCl2, 300 mM sucrose, 0.25% Triton-X 100) prior to fixation. RPE-1 cells were washed with PBS and immediately fixed with 4% paraformaldehyde for 20 minutes at room temperature. Cells were then washed with 0.1 M glycine followed by PBS prior to permeabilization with 0.5% Triton X-100 in PBS for 15 minutes. Cells were washed with PBS three times and then blocked with 3% BSA in PBS for 1 hour. Cells were washed two times with PBS, followed by a 1-hour incubation with primary antibodies: ORF1p (Millipore Sigma, MABC1152). Cells were washed three times with 0.05% Triton X-100 in PBS. Species-specific secondary antibodies were added to the cells for 1 hour followed by three washes with 0.05% Triton X-100 in PBS. 2.5 μg/mL Hoechst 33342 in PBS was added to the cells for 10 minutes. After three washes with PBS, Prolong Diamond Antifade (Life Technologies, P36961) was used for mounting the samples on glass slides. Imaging was performed on a Leica THUNDER Imager at 40X magnification using the Leica LAS X software. See Supplementary Table 3 for a list of antibodies used in this study.

#### Transcriptome analysis of experimentally induced L1 expression

Total RNA was purified from cells with either Tet-On L1 or Tet-On Luc after five days Dox treatment using RNAeasy Mini Kit including DNase treatment. Libraries were prepared using Roche Kapa mRNA HyperPrep strand-specific sample preparation kits from 200 ng of purified total RNA according to the manufacturer’s protocol on a Beckman Coulter Biomek i7. The finished dsDNA libraries were quantified by Qubit fluorometer and Agilent TapeStation 4200. Uniquely dual indexed libraries were pooled in an equimolar ratio and shallowly sequenced on an Illumina MiSeq to further evaluate library quality and pool balance. The final pool was sequenced on an Illumina NovaSeq X Plus Instrument to generate 40 million 150 bp read pairs per library at the Dana-Farber Cancer Institute Molecular Biology Core Facilities. Sequencing reads were aligned to human genome reference (GRCh38) using STAR v2.7.11b (7) with the parameter “--outSAMstrandField intronMotif”. Gene-level and transcript-level read counts were obtained using Stringtie (v2.2.3), which was used to identify the transcription level (transcripts per million) of source genes for pseudogene insertions. Differential gene expression analyses and gene ontology analyses are reported in our companion L1 manuscript.

### Generation of whole-genome sequencing data after experimental L1 expression

#### Generation of single cells and single-cell progeny clones

Cells with induced L1 expression (Tet-On L1 under 5 days of Dox treatment) and control (Tet-On L1 with 5 days of DMSO treatment) were sorted into 96-well plates. To generate whole-genome libraries from single cells, the sorted cells were immediately lysed and underwent whole-genome amplification (MDA) using the REPLI-g Single Cell Kit (Qiagen, 150345), following a previously described protocol^44^. The amplified DNA was purified using ethanol precipitation, quantified using Qubit, and underwent library construction. Low-pass whole-genome sequencing (0.1x median depth) was performed on 64 single cells with L1 induction (Dox) and 32 control single cells (treated with DMSO). 78 samples (52 Dox treated; 26 DMSO treated) with uniform coverage were analyzed for large copy-number alterations (See separate manuscript^36^). We further generated deep whole-genome sequencing data (30x median depth) on 28 cells with L1 induction and 12 control cells, which were selected based on the detection of de novo large copy-number alterations.

To generate single-cell derived clones, single cells (with or without L1 induction) were sorted into 96-well plates containing media with 20% FBS. Progeny clones were expanded in 6-well plates until confluency to generate a cell pellet and a frozen vial. Cell pellets were used for genomic DNA extraction using PureLink Genomic DNA kit (Invitrogen) and for library construction. 60 Dox clones (derived from cells with L1 induction) and 32 control clones (derived from cells treated with DMSO) underwent low-pass whole-genome sequencing to detect clones with large copy-number alterations (See separate manuscript^36^). 31 Dox clones and 10 control clones were selected for deep whole-genome sequencing (20x median depth). For 25 Dox clones and one control clones, we further generated PacBio long-read sequencing data (15x median depth).

Finally, clones were also derived from GFP(+) and GFP(-) RPE-1 cells with transient expression of the L1-GFP reporter as described above (**Method**s). A total of 62 clones derived from GFP (+) cells and 30 clones derived from GFP(-) cells underwent low-pass whole-genome sequencing to detect clones with large copy-number alterations (See separate manuscript^36^). 29 GFP (+) clones and 5 GFP (-) clones were selected for deep whole-genome sequencing (20X median depth).

#### Shotgun whole-genome sequencing data generation

200 ng of amplified genomic DNA from single cell samples or genomic DNA from progeny clones was fragmented to ∼ 500 bp on a Covaris R220 instrument using a 96 microTUBE plate (Covaris, 520078). DNA libraries were prepared using reagents from LTP Library Preparation Kit (KAPA, KK8232) for multiplexed next-generation sequencing using Unique Dual-Indexed Adapters (KK8726). Finished libraries were quantified by Qubit fluorometer, and the fragment size distribution was evaluated by Agilent Bioanalyzer 2100 or Agilent TapeStation 4200. DNA libraries were pooled from each experimental condition and subjected to low-pass whole-genome sequencing (∼0.1x mean coverage) on the MiSeq (Illumina) platform with paired-end 150 bp reads to assess library quality and to estimate haplotype DNA copy-number for identifying samples with genomic alterations. Selected samples with DNA copy-number alterations were subsequently selected for deep sequencing (20x mean coverage) on the NovaSeq S4 (Illumina) platform with paired-end 150 bp reads. Cells with Tet-On L1: 12 control single cells, 28 single cells with L1 induction, 10 progeny clones derived from control cells, 31 progeny clones derived from cells with L1 induction. Cells with L1-GFP reporter: 5 progeny clones derived from GFP (-) cells and 29 GFP (+) progeny clones derived from GFP (+) cells.

#### PacBio HiFi long-read sequencing data generation

To construct PacBio long-read sequencing libraries, high molecular weight (HMW) genomic DNA was first purified using the MagAttract HMW DNA kit (Qiagen) or PureLink Genomic DNA kit (Invitrogen). At least 4 μg HMW genomic DNA (> 50% of fragments ≥ 40 kb) was sheared to ∼15 kb using the Megaruptor 3 (B06010003; Diagenode), followed by DNA repair and ligation of PacBio adapters using the SMRTbell Prep Kit 3.0 (102-141-700). Each library was subsequently size-selected for 10 kb ± 20% using the PippinHT with 0.75% agarose cassettes (Sage Science). After quantification with the Lunatic (Unchained Labs), libraries were diluted to 250 pM per single molecule, real-time (SMRT) cell, hybridized with PacBio standard sequencing primer, and bound with SMRT sequencing polymerase using the Revio polymerase kit (102-739-100).

Long-read sequencing was performed on the Revio instrument using 25M SMRT Cells (102-202-200) and Revio Sequencing Plate (102-587-400), with a 2-hour pre-extension time and 24-hour movie time per SMRT cell. Quality filtering, base calling, and adapter marking were done automatically on the Revio instrument. Error correction for reads generated in circular consensus sequencing (CCS) mode was performed on-board the PacBio Revio with the vendor’s ccs software (https://github.com/PacificBiosciences/pbccs) and with the following parameters:

--all --subread-fallback --num-threads 232 \

–streamed <movie_name>.consensusreadset.xml \

--bam <movie_name>.reads.bam

With these settings, all reads from the instrument (including those failing error correction) were presented in a single BAM file for downstream analysis. Multiplexed, barcoded libraries were demultiplexed automatically on-instrument. CCS reads for each barcode were separated into individual BAMs respectively. Reads that failed the CCS correction were separated from those that were successfully corrected.

### Identification of insertions after experimentally induced L1 expression

#### Shotgun whole-genome sequencing analysis

Shotgun sequencing reads were processed by the same workflow as described previously^44^, but with alignment (using bwa mem) to a customized reference consisting of both the primary sequences of GRCh38 and either transgene reference (Tet-On L1 (ORFeus-Hs) or L1-GFP (ORFeus-Hs) reporter). Haplotype-specific DNA copy-number calculation and identification of rearrangement junctions were performed using the same workflow as described previously^44^ and reported in a separate manuscript^36^.

#### Detection of de novo L1 insertions from shotgun reads

Because the L1 transgene uses a codon-optimized L1 sequence (ORFeus-Hs) that is different from endogenous L1 sequences, insertions of ORFeus-Hs can be determined directly from uniquely aligned reads. De novo L1 insertions were detected using three independent methods.

First, the junctions between inserted L1s and flanking genomic DNA were identified as part of the rearrangement junction analysis (the transgene being treated as a separate contig) as previously described^44^.

Second, insertion junctions were identified from reads aligned to the L1 transgene (either Tet-On L1 (ORFeus-Hs) or L1-GFP (ORFeus-Hs-GFP)) with split subsequences or discordant pairmates aligned to the human genome. Candidate junctions were considered when there were two or more reads mapped to the L1 transgene whose pairmates or soft-clipped subsequences were mapped to genomic loci within 1kb. Candidate insertion sites with two junctions flanking an insertion (i.e., with breakpoints on opposite sides) were then manually reviewed for the presence of polyA/T sequences at each junction. For RPE-1 cells with genomically integrated Tet-On L1 (ORFeus-Hs), the genomic integration sites were identified by a similar approach and further validated by long reads and long-read assembly.

Third, we used xTea^42^ to identify candidate sites of L1 or pseudogene insertion from reads aligned to the human genome that had discordant and soft-clipped subsequences. A candidate L1 insertion site needed to meet two criteria: 1) at least one soft-clipped or discordant read was mapped to the L1 transgene; 2) at least 60% of all soft-clipped reads were mapped to L1. Candidate sites passing these two filters were then assessed for an insertion outcome when a pair of sites were found within 200 bp and clipped on opposite sides. Both candidate sites of insertions (with paired junctions) were further filtered by their proximity to endogenous L1 sequences. Candidate sites were removed if they met one of the following conditions: 1) each of two paired breakpoints was within 20 bp of an endogenous L1; 2) both breakpoints were located in regions marked as “Simple_repeat”, “Low_complexity”, or “Other” in by repeatmasker; 3) either breakpoint of a candidate insertion site was located within 10 bp of a region marked as “Simple_repeat”, “Low_complexity” or “Other” by repeatmasker.

In each of the three analyses, candidate insertion junctions and singleton junctions were detected from individual samples (including control samples), but the supporting reads were collected from all samples. Junctions identified in more than one sample or having supporting reads from more than one sample (indicating that they were either ancestral alterations or recurrent technical artifacts) were excluded.

#### Detection of de novo pseudogene insertions from shotgun reads

Insertions of processed pseudogenes were also detected using three independent approaches.

First, insertions were identified as part of the rearrangement detection workflow^44^ from both discordant/split reads spanning exonic junctions at the source gene locus and from discordant/split reads at the insertion sites.

Second, SideRetro^43^ was used to identify candidate insertion sites using the parameter ‘mc-m3-x200k’.

Third, xTea^42^ was run to identify candidate sites of pseudogene insertions from reads aligned to the human genome that have discordant and soft-clipped subsequences. Candidate pseudogene insertion junctions were selected based on the following criteria: 1) there were two adjacent breakpoints (within 200 bp) consistent with an insertion; 2) neither breakpoint resided within repeats (same as above for detecting L1 insertions); 3) no other breakpoint was detected within 10 bp from the candidate breakpoints; 4) the soft-clipped sequences and the discordant pairmates of supporting reads at each breakpoint must have aligned to locations within 20kb in the human genome; 5) the mapping locations of clipped parts of supporting clipped reads at two ends of a candidate insertion were within 5 kb and the mapping locations of mates of discordant supporting reads at two ends of a candidate insertion were within 10 kb.

Candidate sites output by SideRetro and using xTea with filtering were intersected to generate the list of candidate insertions, and the list of candidate insertions was merged with the list of junctions revealed from the rearrangement analysis. After excluding insertions with read support from more than one sample, the remaining insertions were manually reviewed and curated with help from long-read data and RNA-Seq data.

#### Processing of PacBio long-read data

Error-corrected (Hi-Fi) reads were aligned to the same references (GRCh38 + either L1 transgene) using minimap2 (version 2.26-r1175) with the following parameters “-a -k19 -w19 -U50,500 -g10k -A1 -B4 -O6,26 -E2,1 -s40 -Y -c.” The only difference from the preset “--map-hifi” as suggested for the alignment of PacBio Hifi reads was ‘-s40’ instead of ‘-s200.’ The addition of ‘-c’ and ‘-Y’ was used for downstream processing of aligned reads.

We performed haplotype-resolved (diploid) assembly of long reads from three Dox clones (with Tet-On L1 (ORFeus-Hs)) and previously published Hi-C data using hifiasm^44^. We used minimap2 (-asm5) to align the assembled contigs to the Tet-On L1 transgene to identify contigs with genomically integrated Tet-On transgenes, and then determine the GRCh38 coordinates of the insertion sites by aligning these contigs to the human genome reference.

#### Manual curation of insertions and insertion-mediated rearrangement junctions

We employed the following criteria/strategies to validate/refine L1/pseudogene insertions or insertion-mediated rearrangements identified from short reads: (1) The insertion was supported by at least one long read when long-read data were available. (2) When long-read data were unavailable, two breakpoints need to be identified at the target site, including one with soft-clipped polyA/T sequences (the 3′-junction of the insertion); moreover, no copy-number changes were permitted at the breakpoints (based on 90kb-level haplotype-specific DNA copy number data as well as local sequence coverage. (3) For pseudogene insertions, reads derived from the inserted sequence (both short and long reads) were often misaligned to endogenous retrocopies of the same source gene. To resolve such ambiguity, we looked for the source gene and verified the 5′ and 3′ junctions from the short-read data. We further validated expression of the source gene using the RNA-Seq data.

Identification of 5′-inverted insertions was based on the orientation of the split/discordant subsequences to the L1 transgene reference and the split alignments of the insertion sequence resolved by long reads. The internal junction of a 5′-inverted insertion was either resolved by long reads or identified based on proximity to the breakpoint of the twin-primed reverse transcription (see **Figure 3F**).

### Analysis of insertions and insertion-mediated rearrangements

#### Microhomology and untemplated insertions at junctions

Microhomology or untemplated insertions at insertion 5′ junctions were calculated based on the lengths of aligned subsequences of soft-clipped reads. Microhomology/untemplated insertions at the 3′-end (polyA) of retrocopied sequences were not assessed.

#### Calculation of insertion lengths and target site deletion/duplication sizes

For L1 insertions without 5′ inversions, the insertion length was calculated from the 5′ and 3′-breakpoints in the L1 reference (excluding the polyA sequence). For 5′-inverted L1 insertions, the insertion length was calculated as the sum of two inverted insertions. For pseudogene insertions, the insertion length was calculated from the number of bases from the inserted sequence (resolved by long reads) that were aligned to the source gene locus. When long-read data were unavailable, the insertion length was calculated similarly as for L1 insertions except that the introns were excluded. The length of target site duplication or deletion was calculated by two methods: (1) from the breakpoints at the target site, or (2) from the insertion sequence resolved by long reads.

#### Mutation signature analysis

Single-nucleotide substitutions and short insertion/deletion changes were called by GATK as described previously^44^. To filter false mutation calls, we first assessed the distribution of minor allele reads at sites on chromosome 2 with the homozygous reference genotype in the RPE-1 genome (homozygous sites were selected from common single-nucleotide polymorphic sites where half or more samples showed the same homozygous genotype). Among the homozygous sites, 95% showed minor/alternate allele fraction (VAF) less than 0.25 and minor allelic depth (ALT_AD) of three or less. We therefore considered variants with VAF and ALT_AD above these thresholds to be true variants. We then selected private mutations that only passed these thresholds in one sample and performed substitution and indel signature analyses using SigProfilerExtractor (version 1.1.23, python version 3.9.19) with default parameters.

### In vitro methods

#### DNA oligonucleotides

DNA oligonucleotides used in this study are listed in Supplementary Table 4. All were purchased from Integrated DNA Technologies (IDT) and purified by High-Performance Liquid Chromatography (HPLC). 5′-labeled oligonucleotides were radiolabeled with [^32^P-γ]-ATP (6,000 Ci/mmol, Revvity) using T4 polynucleotide kinase (New England Biolabs) and cleaned up with an Oligo clean and concentrator kit (Zymo). All oligonucleotides were quantified by Qubit ssDNA Assay kit (Thermofisher Scientific). All furnished kits followed the respective manufacturer’s protocols.

#### Protein expression and purification

LINE-1 RT core protein (L1 ORF2 amino acid 238-1061) was expressed using plasmid pMT487 (https://www.addgene.org/213024/) in *E. coli* B F^-^ ompT hsdS(r_B_^-^ m_B_^-^) dcm^+^ Tet^r^ gal endA Hte [cpn10 cpn60 Gent^r^][argU proL Str^r^] was purchased from Agilent (commercial name: ArcticExpress RP) and purified as described previously ^12^. Cells were lysed by sonication in lysis buffer containing 50 mM HEPES (pH 8.0), 500 mM NaCl, 2 mM MgCl_2_, 0.1% Triton X-100, 1 mM dithiothreitol (DTT), 25 mM imidazole, protease inhibitors, and 10% glycerol. After centrifugation, the supernatant was loaded onto a nickel-NTA column and purified, followed by heparin Sepharose chromatography. Peak fractions from the heparin column were pooled. The purified proteins were dialyzed in a dialysis buffer containing 20 mM HEPES, pH 8.0, 300 mM NaCl, 10% glycerol, 2 mM MgCl_2_, 1 mM DTT overnight, and the MBP-tag was cleaved simultaneously using 3C protease (Thermo Fisher Scientific). The L1 RT core was separated from the cleaved MBP tag and residual proteases by repeated heparin-affinity chromatography. Final polishing was performed by size-exclusion chromatography (SEC) on a Superdex 200 column (Cytiva) in buffer containing 20 mM HEPES (pH 8.0), 500 mM NaCl, 2 mM MgCl_2_, 0.5 mM Tris (2-carboxyethyl) phosphine (TCEP), and 5% glycerol.

#### Primer extension assays

Primer extension assays were done using *in vitro* transcribed 100-nt RNA templates. For *in vitro* transcription, a 100 nt LINE-1 RNA corresponding to the first 90 nt of ORF2 from the L1RP transcript (Genbank accession AF148856_L1RP) plus the 5′ sequence GGGAUCACCU was amplified by PCR with a 5′ T7 promoter sequence added, gel-extracted, and purified. RNA was synthesized by in vitro transcription (IVT) from the resulting DNA template using the HiScribe T7 High Yield RNA Synthesis Kit (New England Biolabs E2040S), according to the manufacturer’s instructions. Following transcription, the DNA template was digested with TURBO DNase (Thermo) at 37°C for 30 min, purified using the RNeasy Mini Kit with on-column DNase digestion (QIAGEN 74104), split into equal fractions, and half was capped using the ScriptCap Cap 1 Capping System (Cellscript C-SCCS2250). Finally, the resulting mRNA was purified using the RNeasy Mini Kit.

Prior to primer extension reactions, 200 nM of the RNA templates were pre-annealed with 220 nM 5′-labeled 20-nt DNA primers in 1x TE buffer (10 mM Tris-HCl pH 7.5 and 1 mM EDTA). The template/primer mix was heated to 95°C for 3 min and then cooled to 25°C at 0.1°C/min.

Primer extension reactions were done as time courses with 25 nM pre-annealed template/primer substrates that were pre-incubated with 25 nM of enzyme in a reaction medium containing 50 mM NaCl, 5 mM MgCl_2_, 25 mM Tris-HCl pH 7.5 on ice for 30 min. The reactions were initiated by adding 1 mM dNTPs (an equimolar mix of 1 mM dATP, dCTP, dGTP, and dTTP) and incubated at 37°C for the indicated times. At each time point, 5 µL of the reaction was aliquoted and quenched by mixing with 1 µL of the stop solution (25 mM EDTA and 0.8 units of Proteinase K (New England Biolabs) and incubated at 37°C for 15 min to degrade enzymes. The reaction products were then mixed with 3 µL of 3X RNA loading dye (95% formamide, 25 mM EDTA, 0.25 mg/mL bromophenol blue, and xylene cyanol FF) and incubated at 94°C for 3 min. The products were analyzed by electrophoresis in a denaturing 12% polyacrylamide/8 M urea gel, with a 5′-labeled custom ssDNA size marker run in a parallel lane. The gel was scanned with an Amersham Typhoon (Cytiva).

#### In vitro MMEJ assay

MMEJ assays were performed using a double-stranded DNA substrate with a single-stranded 3’ overhang, mimicking 5′-strand-resected double-stranded DNA on either side of a double-strand break. A 5′-labeled 53-nt oligonucleotide (D1) ending with different length microhomologies was annealed to an unlabeled complementary 3’-blocked 38-nt DNA oligonucleotide (D2) at a ratio of 1:2 in 1x TE buffer (25 mM Tris-HCl pH 7.5, 25 mM EDTA). The mixture was heated to 95°C for 3 min, then cooled to 25°C at 0.1°C/min in a T100 thermal cycler (Bio-Rad). In the figures, the left- and right-hand substrates are denoted D1/D2, and D1’/D2’, respectively (**Figure 6A-D**, **S10F**). Asymmetric MMEJ oligos were prepared similarly. A 5′-labeled 53-nt oligonucleotide (D3) was annealed to an unlabeled complementary 3’-blocked 38-nt DNA oligonucleotide (D2), and a 5′-labeled 41-nt oligonucleotide (D4) was annealed to an unlabeled complementary 3’-blcoked 26-nt DNA oligonucleotide (D5), as shown in Figure S10D.

Biochemical assays of MMEJ activity were done with 25 nM of the total pre-annealed substrate (12.5 nM each pair) and 50 nM enzyme, pre-incubated in the reaction medium containing 50 mM NaCl, 5 mM MgCl_2_, 25 mM Tris-HCl pH 7.5 at room temperature for 30 min. The reaction was initiated by adding a 1 mM dNTP mix (an equimolar mix of 1 mM each dATP, dTTP, dCTP, and dGTP) and incubating at 37°C for the indicated times. At each time point, 10 µL of the reaction mixture was aliquoted and quenched by mixing with 2 µL of a stop solution (25 mM EDTA and 0.8 units of Proteinase K (New England Biolabs)). The mixtures were incubated at 37°C for 15 min to degrade enzymes. After the addition of 6x Purple DNA dye (New England Biolabs), the products were analyzed by electrophoresis in a non-denaturing 12% polyacrylamide gel against a 5′-labeled Low Molecular Weight DNA Ladder (New England Biolabs). For denaturing polyacrylamide gel analysis, 3x RNA loading dye (95% formamide, 25 mM EDTA, 0.25 mg/mL bromophenol blue, and xylene cyanol FF) was added and heated at 94°C for 3 min, and the products were analyzed by electrophoresis in a denaturing 12% polyacrylamide gel against a 5′-labeled Low Molecular Weight DNA Ladder (New England Biolabs). All gels were scanned with an Amersham Typhoon (Cytiva). The scanned gel images were processed using ImageQuantTL 10.2 (Cytiva) and ImageJ for the data analysis and image processing. Labeled products and substrates were analyzed by boxing labeled bands along with a background control. For MMEJ product, labeled oligonucleotides and all bands equal to or above the expected size were quantified, and the fraction of products relative to substrate input was calculated. Some experiments used substrates that varied the length and sequence of the 3’ microhomology, as indicated in the figure. Oligonucleotides used in these assays are listed in Supplementary Table 4. The plots and tables in Figure 6 and Figure S10 show the fraction of labeled substrates converted to products between 100 and 150 bp. Rate constants (k_obs_) and amplitudes (Ampl.) were obtained by fitting the data to a one-phase rate equation using GraphPad Prism.

To test for possible nuclease activity, the same MMEJ assay was performed with or without a 1 mM dNTP mix (an equimolar mix of 1 mM each of dATP, dTTP, dCTP, and dGTP). The mixtures were mixed with 6 µL of 3x RNA loading dye (95% formamide, 25 mM EDTA, 0.25 mg/mL bromophenol blue, and xylene cyanol FF), and the products were analyzed by electrophoresis in a denaturing (8M urea) 12% polyacrylamide gel against a 5′-labeled ssDNA as shown in **Figure S10C**.

Melting temperature calculations for microhomology ends (**Figure 6E**) were performed using the SantaLucia method^86^ with 50 mM NaCl, 2 mM MgCl_2_ and 2 µM total oligonucleotide concentration, with correction for divalent cation concentration^87^.

#### High-throughput sequencing of in vitro MMEJ products

For high-throughput sequencing of MMEJ products, reactions were scaled up to 100 µL with 250 nM unlabeled pre-annealed oligonucleotides (4-bp CCGG) and 500 nM enzyme. The samples were incubated at 37°C for 1 h and terminated by adding 20 µL of stop solution (25 mM EDTA and 0.8 units of Proteinase K (New England Biolabs)) and incubating for 15 min at 37°C. The products were cleaned up using 1.8x AMPure XP Beads and eluted with 25 µL of nuclease-free H_2_O (Ambion). The products were then digested with BsrGI (New England Biolabs) and ligated into the BsrGI-linearized pKS-SacB vector^65^. The ligated vectors were transformed into *E. coli* DH5α, incubated overnight in 5 mL of LB containing ampicillin (Final concentration of 50 µg/mL) and 6% sucrose to select cells containing plasmids in which the *sacB* gene was inactivated by an insertion into the BsrGI site. The plasmids were isolated by using a QIAprep Spin Miniprep kit (Qiagen) according to the manufacturer’s protocol and PCR amplified using primers MMEJ R1 and MMEJ R2R, which are complementary to sequences that flank the *sacB* BsrGI cleavage site and add Illumina R1 and R2R sequences to either end of the PCR product. The PCR was done with 1-2 ng of plasmid DNA and 200 nM of each primer in Phusion High-Fidelity PCR Master Mix (New England Biolabs) with pre-denaturation at 98°C for 5 sec followed by 12 cycles of 98°C for 5 sec, 65°C for 10 sec, and 72°C for 15 sec. After PCR amplification, the products were cleaned up with 0.4X AMPure XP Beads to remove the plasmid, followed by 1.4X AMPure XP Beads to remove the primers. The PCR products were eluted in nuclease-free H_2_O (Ambion), and 1 µL of the eluate was analyzed on an Agilent 2100 Bioanalyzer with a High Sensitivity DNA chip to confirm the product and determine its concentration. For sequencing, Illumina multiplex and bar code primers were added by PCR (1 µL of MMEJ product and 200 nM primers in Phusion High-Fidelity PCR Master Mix (New England Biolabs) with 98°C, 5 sec pre-denaturation followed by 12 cycles of 98°C for 5 sec, 60°C for 10 sec, and 72°C for 15 sec). After 1.4X AMPure XP bead clean-up to remove primer dimers, 1 µL of the product was analyzed on an Agilent 2100 Bioanalyzer with High Sensitivity DNA chip to assess the product profile and concentration, and the libraries were sequenced on an Illumina MiSeq v2 instrument to obtain ∼1 million 2 x150 nt paired end reads of each sample at the Genome Sequencing and Analysis Facility (GSAF) at the University of Texas at Austin.

For the analysis of product sequences, Illumina TruSeq adapter and PCR primer sequences were trimmed from the reads with Cutadapt v3.2 (sequencing quality score cut-off at 20; p-value <0.01), and reads <15 nt after trimming were discarded. Trimmed pair-ended reads were then merged by using BBMerge^88^. Sequences between two BsrGI sites longer than 45 nt were analyzed using a custom R script to categorize MMEJ products (Data Availability): https://doi.org/10.5281/zenodo.18851533.

### Chromosomal break reporter assays

#### Mutagenic repair outcomes at a Cas9-mediated DSB

Cells were plated at a cell density of 2×10^5^ cells per well in 6-well plates. The following day cells were then washed with antibiotic-free media and transfected with the following plasmids using Fugene HD: 1000 ng each of px330-GAPDH^73^, along with 600 ng of pCEP4-Puro plasmid expressing WT (pCMD126a) or ORF2p-RTmut (D702Y, pCMD128cx) or pCEP4-Puro empty vector control (pCMD73B). The following day cells were washed and fed with fresh media containing P/S. Cells were incubated for four days and harvested for genomic DNA extraction. For experiments with Polθ inhibition, cells that were transfected with px330-GAPDH and pCEP4-Puro empty vector control were fed instead with media containing 10 µM ART558 or DMSO as vehicle control the following day after transfection until the cells were harvested for genomic DNA extraction. For Cas9-ORF2p fusion proteins, WT or RT mutant (D702Y) RT core from ORF2p was cloned into px330-GAPDH to generate Cas9 fusion proteins: pEAG105 (Cas9-ORF2p-RT-core) and pEAG106 (Cas9-ORF2p-RTmut-core). Similar to the transfections above, cells were transfected with 1000 ng of each of the px330-GAPDH plasmids expressing Cas9, Cas9-ORF2p-RT-core or Cas9-ORF2p-RTmut-core. Cells were harvested for genomic DNA extraction after four days post transfection. Genomic DNA was isolated from cells using PureLink Genomic DNA Mini Kit (Invitrogen, K1820001). GAPDH amplicons flanking the targeted Cas9-mediated DSB were generated with primers GAPDHFw (5′-CTACTAGCGGTTTTACGGGC-3′) and GAPDHRev (5′-

GCGAACACATCCGGCCTGCG-3′). The GAPDH amplicons were subjected to deep sequencing using the Amplicon-EZ service (GENEWIZ). The FASTQ files were analyzed using SIQ (Sequence Interrogation and Quantification)^89^ using the sequence of the targeted GAPDH locus as the reference sequence to detect mutagenic repair outcomes including insertions and deletions, including their lengths and sequence features such as the presence of microhomology. The results were then analyzed and plotted using SIQPlotterR^89^. See Supplementary Table 2 for a list of plasmids used in this study.

#### CD4 rearrangement reporter capturing end-joining outcomes

For assaying the frequency of CD4+ cells, the CD4 rearrangement reporter was performed as previously described^73^. Briefly, cells were plated at a cell density of 1×10^5^ cells per well in 12-well plates. The following day cells were then washed and transfected with the following plasmids using Fugene HD: 500 ng each of px330-GAPDH^73^ and px330-CD4^73^, along with 400 ng of pCEP4-Puro plasmid expressing WT (pCMD126a) or ORF2p-RTmut (D702Y, pCMD128cx) or pCEP4-Puro empty vector control (pCMD73B). The following day cells were washed and fed with fresh media. Cells were incubated for four days. For CD4 staining, cells were harvested, washed with PBS, incubated in 100 μl staining buffer (BD, 554656) with 1 μl phycoerythrin-CD4 antibody (BioLegend, 317410) for 30 min on ice, followed by three washes with staining buffer. Cells were then analyzed by flow cytometry (BD LSRFortessa). Singlets were gated on side-scatter versus forward scatter and CD4+ cells were gated on PE versus GFP gate. Cells with autofluorescence were detected on a diagonal line, whereas cells showing increased PE signal were gated above the autofluorescence diagonal line.

For GAPDH-CD4 rearrangement junction analysis, CD4+ cells were induced as described above except the transfections were scaled 2-fold onto 6-well plates, and isolated using cell sorting (BD FACSAria III). Three independent transfections were sorted for each experimental condition: empty vector control, ORF2p, and RTmut-ORF2p. Genomic DNA was isolated from sorted CD4+ cells using PureLink Genomic DNA Minit Kit (Invitrogen, K1820001). Amplicons of the GAPDH-CD4 deletion rearrangement products were generated with primers GAPDHFw (5′-CTACTAGCGGTTTTACGGGC-3′) and CD4Rev (5′-CTGACCTCTGGAAGCTCACA-3′).

Control amplification of GAPDH used these primers: GAPDHFwB (5′-GCCTCACTCCTTTTGCAGAC-3’) and GAPDHRvB (5′-TGCTGTAGCCAAATTCGTTG-3’). The GAPDH-CD4 amplicons were subjected to deep sequencing using the Amplicon-EZ service (GENEWIZ). The FASTQ files were analyzed using SIQ (Sequence Interrogation and Quantification)^89^ using the junction sequence from direct blunt end joining of the two Cas-mediated chromosomal breaks (GAPDH-CD4) as the reference sequence (no indel end joining) to detect insertions and deletions, including their lengths and sequence features such as the presence of microhomology. The results were then analyzed and plotted using SIQPlotterR ^89^. See Supplementary Table 2 for a list of plasmids used in this study.

## Notes

### Competing Interest Statement

The authors have declared no competing interest.

