## Supplemental Figures for "Human LINE-1 reverse transcriptase performs microhomology-mediated end joining to integrate diverse insertions"

Carlos Mendez-Dorantes, Xi Zeng, Jennifer A. Karlow, Sidae Lee, *et al.*
Lead Contact: Kathleen H. Burns, kathleenh_burns@dfci.harvard.edu

#### Table of Contents

***Supplementary Figures***

- **Figure S1. Landscape of L1 and processed pseudogene insertions detected single cells after L1 expression using the Tet-On L1 system. 2**
- **Figure S2. Landscape of insertional mutagenesis caused by the L1-GFP retrotransposition. 3**
- **Figure S3. Spectra of single base substitutions (SBS) suggest no apparent SBS signature associated with L1 expression. 4**
- **Figure S4. Spectra of small insertions or deletions (INDEL) suggest no apparent ID signature associated with L1 expression. 5**
- **Figure S5. Chromosomal locations of 11 integrated Tet-On L1 transgenes. 6**
- **Figure S6. Additional ORF2p-mediated insertions of non-canonical mRNA transcripts. 7**
- **Figure S7. Additional processed pseudogene insertions containing base substitutions due to ADAR editing. 8**
- **Figure S8. Alternative outcomes of twin priming. 9**
- **Figure S9. Insertions containing both RT sequences and templated genomic sequences. 11**
- **Figure S10. Recombinant ORF2p RT core catalyzes MMEJ reactions *in vitro*. 12**
- **Figure S11. Impact of ORF2p on repair outcomes of a Cas9-mediated DNA double-strand break *in vivo* 14**
- **Figure S12. Impact of fusing ORF2p RT core to Cas9 on the repair of Cas9-mediated DNA double-strand breaks. 15**
- **Figure S13. The impact of ORF2p on end joining outcomes between two distal Cas9-mediated chromosomal breaks *in vivo* 17**

***Supplementary Tables 20***

- **Supplementary Table 1. Sequenced Insertions. 20**
- **Supplementary Table 2. Plasmids used 20**
- **Supplementary Table 3. Affinity reagents used 20**
- **Supplementary Table 4. Oligonucleotides used 20**

### Supplemental Figures

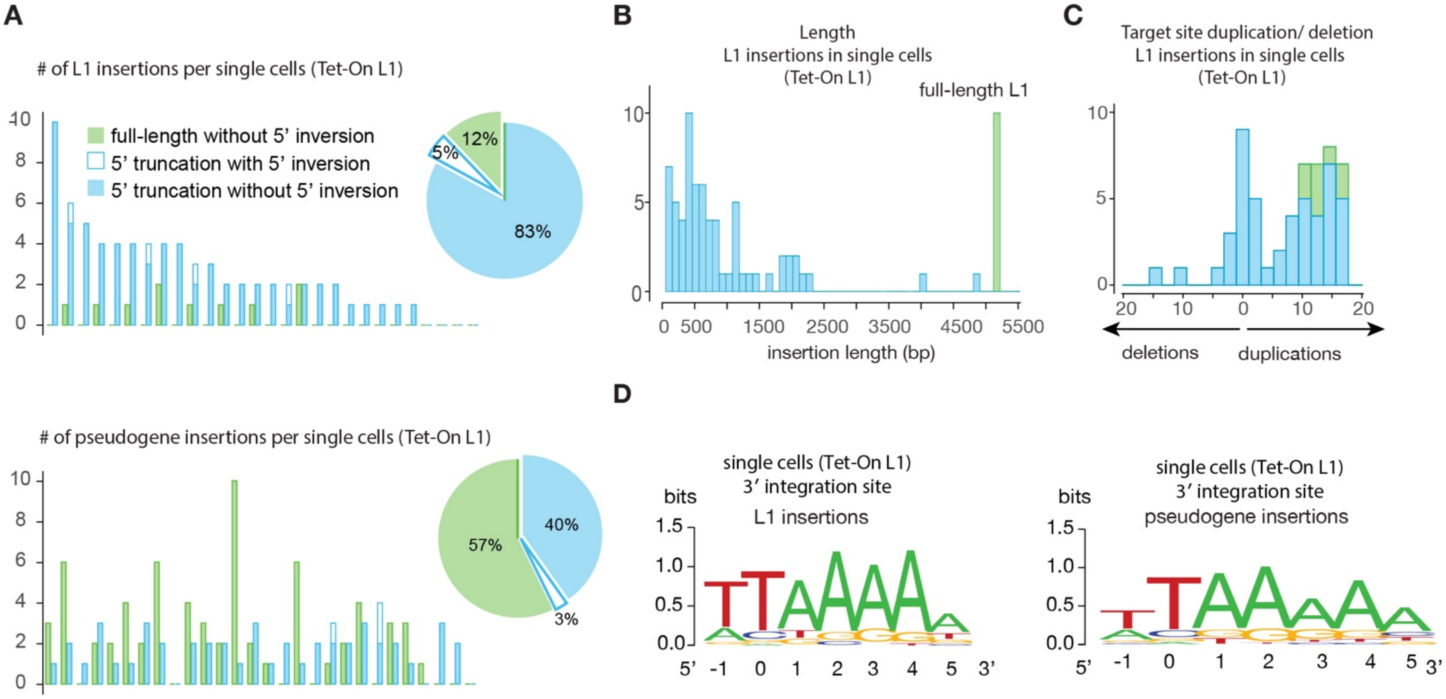

**Figure S1. Landscape of L1 and processed pseudogene insertions detected single cells after L1 expression using the Tet-On L1 system.**

A. Number of *de novo* L1 (upper, $n = 83$) and processed pseudogene ($n = 117$) insertions detected in each single cell (n=28) after L1 expression (Tet-On L1 p53-/- hTERT RPE-1). The insertion count in every single cell is classified based on their sequence structure including full-length, 5′-truncated, or 5′-inverted. Also, shown is the percentage of each type of L1 or processed pseudogene insertions.

B. Length distribution of the inserted sequences of L1 insertions, including only full-length and 5′ truncated insertions, in single cells. The insertion length (excluding the polyA sequence) is calculated from breakpoints in the source sequence (L1).

C. Length distribution of the target site alterations including duplications or deletions flanking L1 insertions, which are categorized based on their sequence structure including full-length or 5′ truncated from single cell samples derived from the Tet-On L1 experimental system.

D. Sequence logo plots of genomic integration sites of L1 and processed pseudogene insertions (starting site of TPRT) from single cells derived from the Tet-On L1 experimental system.

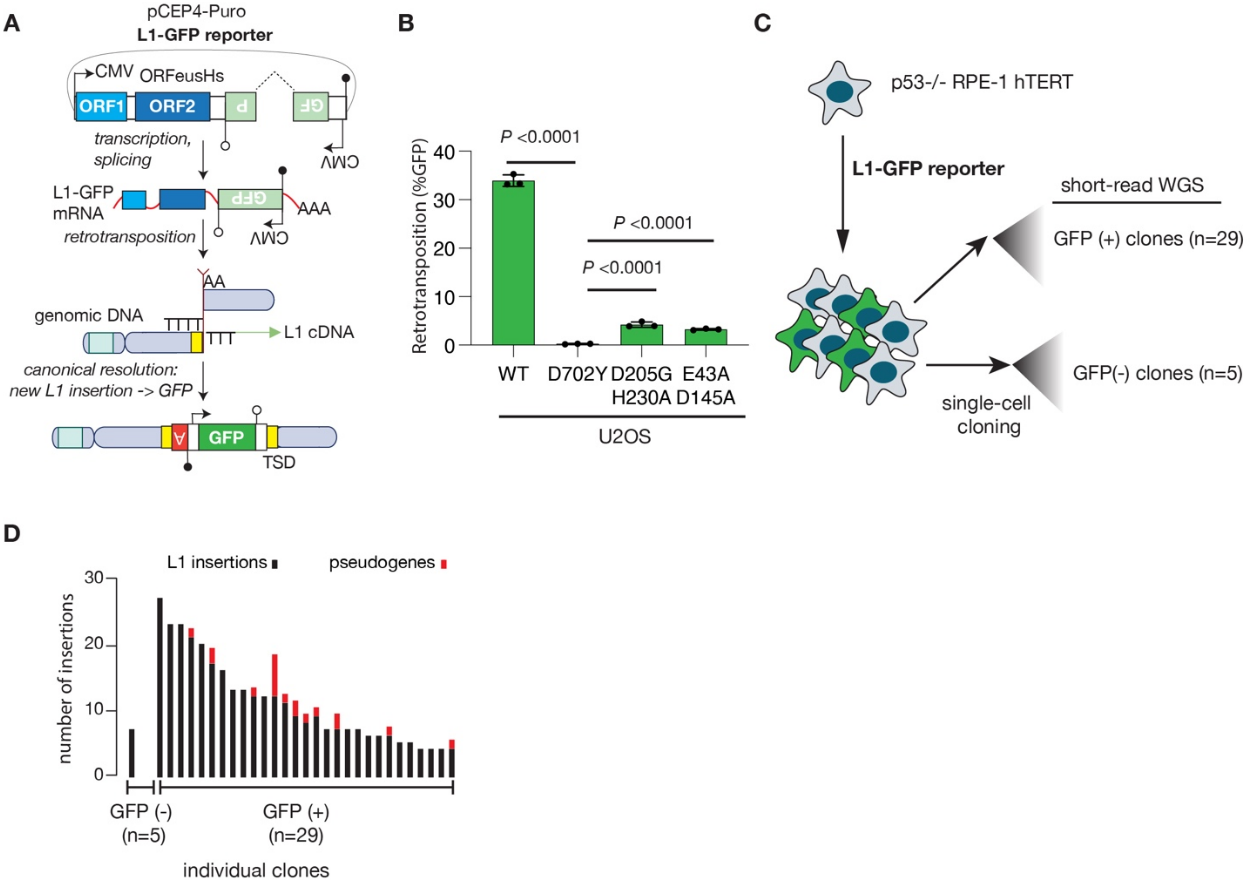

#### Figure S2. Landscape of insertional mutagenesis caused by the L1-GFP retrotransposition.

A. Schematic diagram of the L1-GFP reporter composed of a codon-optimized human L1 sequence (ORFeusHs) containing an anti-sense split GFP gene in the 3′-UTR. Expression of GFP only occurs with the integration of the GFP reporter transcript into the genome by retrotransposition. Therefore, GFP (+) cells must have one or multiple retrotransposition events. However, GFP (-) cells either lack any insertion events or may also contain one or multiple truncated copies of the L1-GFP reporter.

B. Frequency of L1 retrotransposition in U2OS cells assessed using the L1-GFP reporter expressing WT, reverse transcriptase mutant (D702Y) or endonuclease mutant (D205G:H230A or E43A:D145A) ORF2p. For this, U2OS cells were transfected with the L1-GFP (ORFeusHs-GFP) reporter (pCEP4-Puro) and selected with puromycin at 1 ug/mL (**Methods).** Inactivation of reverse transcriptase activity completely abolishes retrotransposition, whereas inactivation of endonuclease activity reduces but does not eliminate retrotransposition. Three replicates in each condition. *P*-values are calculated using one-way ANOVA with Dunnett’s correction for multiple comparisons.

C. Schematic diagram of the experimental workflow. Parental p53-/- hTERT RPE-1 cells were transfected with the L1-GFP (ORFeusHs-GFP) reporter (pCEP4-Puro) and selected with puromycin at 5 ug/mL (**Methods**). After selection, GFP (+) or GFP (-) cells were single cell sorted to generate clonal outgrowth to analyze via shotgun WGS (20x). 29 GFP (+) clones and 5 GFP (-) clones were analyzed.

D. Number of L1 and pseudogene insertions in clones expanded from GFP (+) cells (n=29) or GFP (-) cells (n=5) using the L1-GFP reporter. We identified seven truncated insertions in one out of five GFP (-) clone. The predominance of L1 insertions over pseudogene insertions in GFP (+) clones may be due to selection for retrotransposition of the L1-GFP reporter.

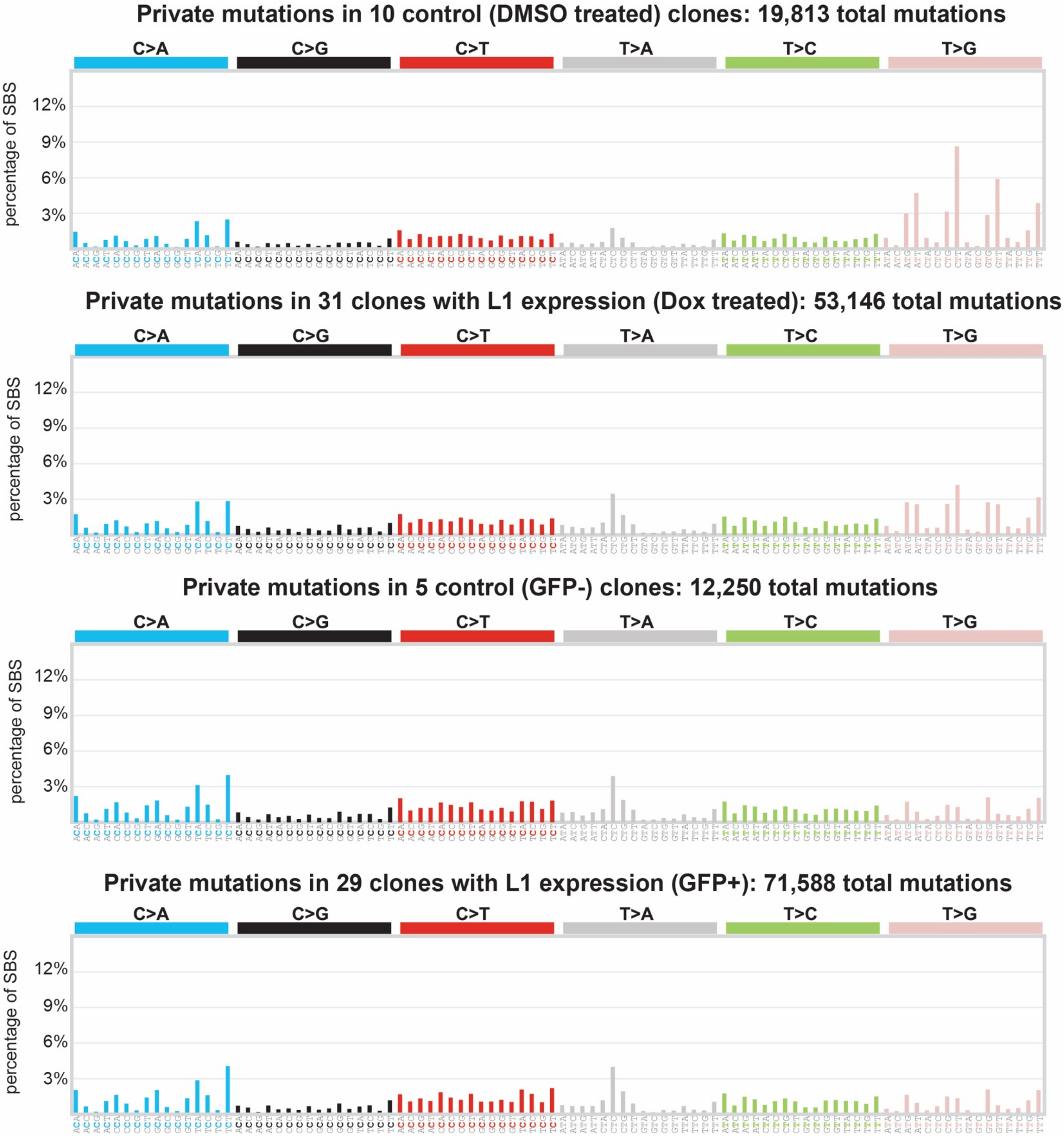

**Figure S3. Spectra of single base substitutions (SBS) suggest no apparent SBS signature associated with L1 expression.**

Clones with L1 retrotransposition (clones derived from Tet-On L1 RPE-1 cells after treatment with Dox or GFP (+) clones established after transfection with the L1-GFP reporter assay) and control clones (clones derived from Tet-On L1 RPE-1 cells after treatment with DMSO or GFP (-) clones established after transfection with the L1-GFP reporter assay).

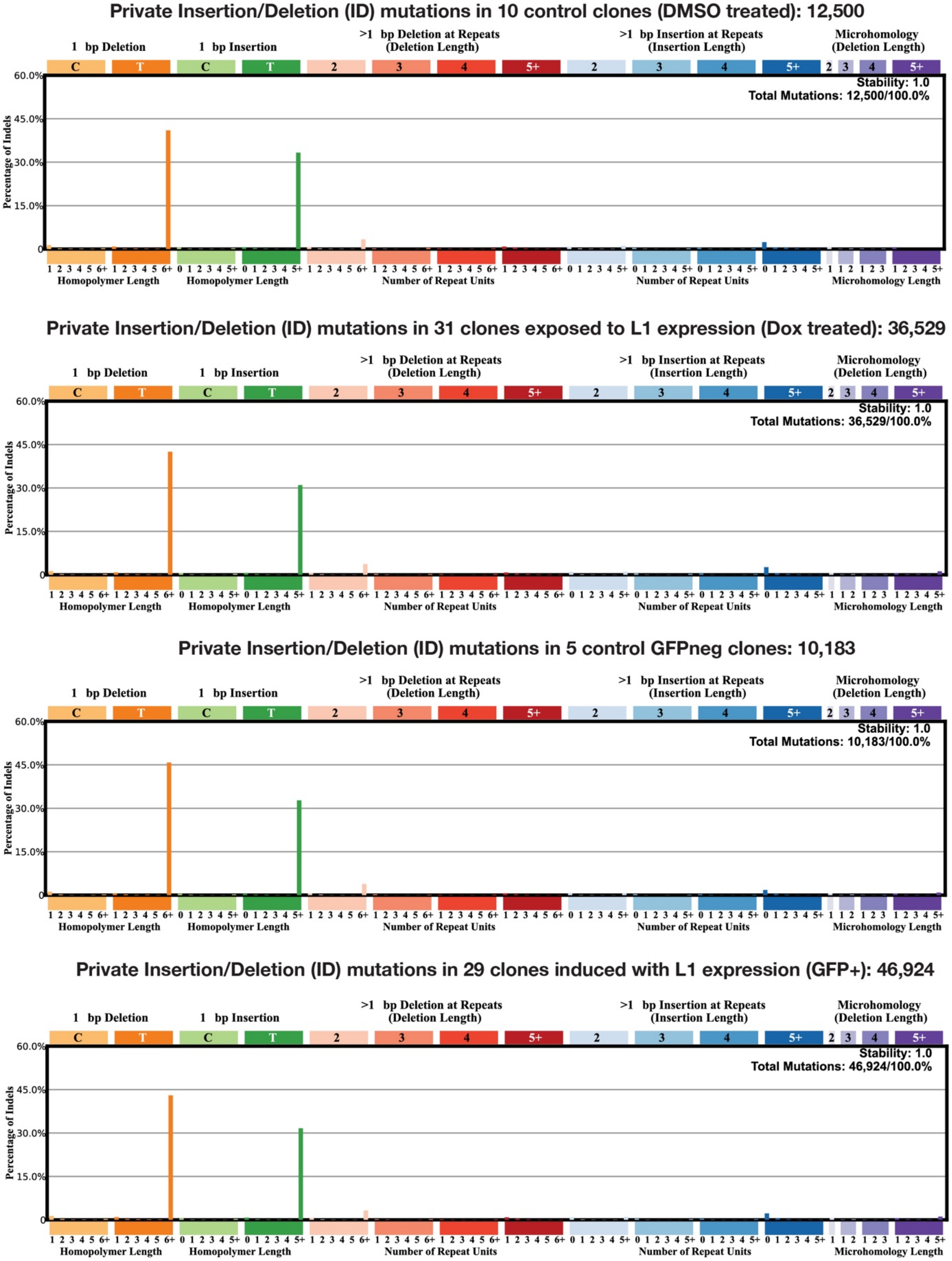

**Figure S4. Spectra of small insertions or deletions (INDEL) suggest no apparent ID signature associated with L1 expression.**

Clones with L1 retrotransposition (clones derived from Tet-On L1 RPE-1 cells after treatment with Dox or GFP (+) clones established after transfection with the L1-GFP reporter assay) and control clones (clones derived from Tet-On L1 RPE-1 cells after treatment with DMSO or GFP (-) clones established after transfection with the L1-GFP reporter assay).

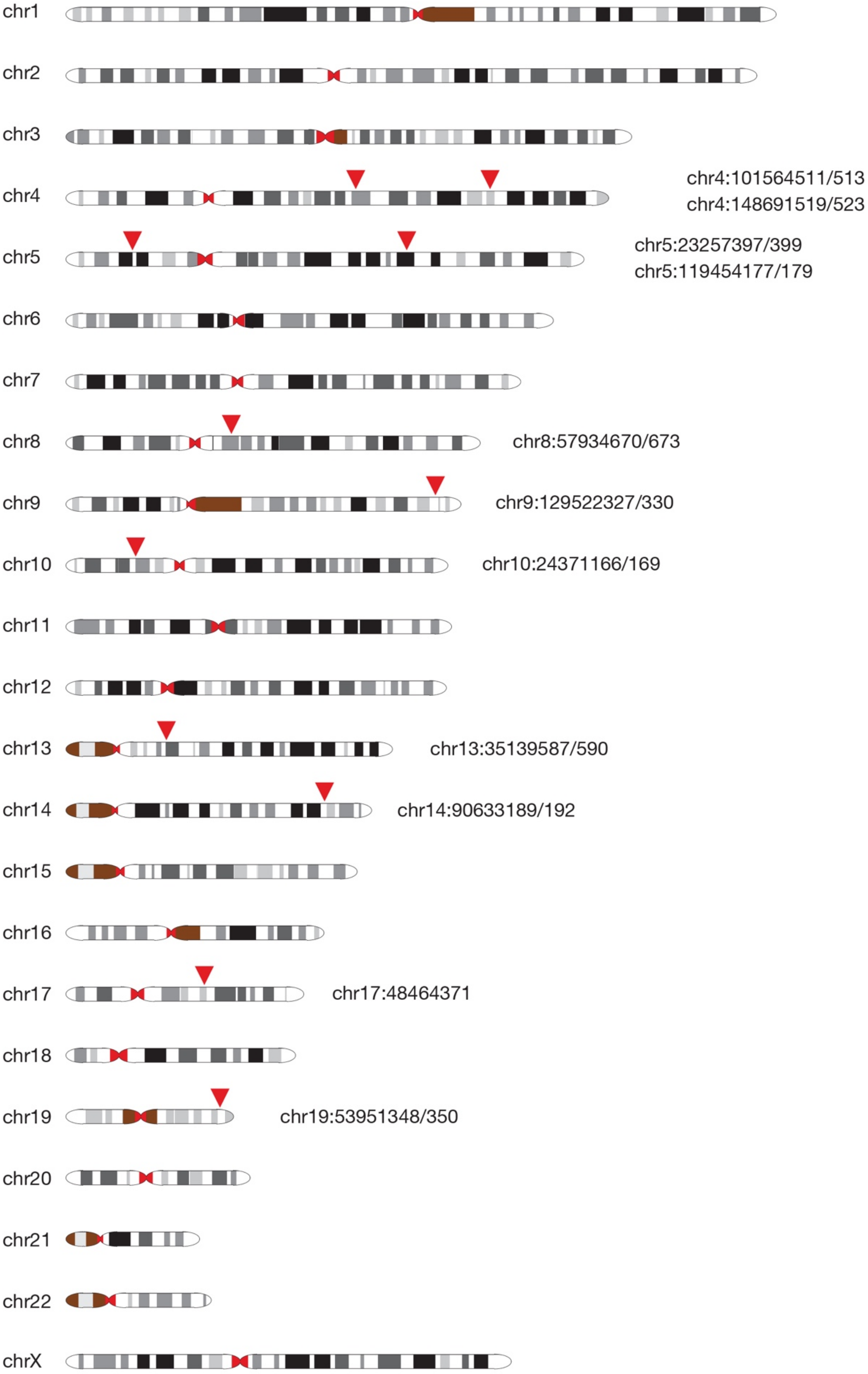

**Figure S5. Chromosomal locations of 11 integrated Tet-On L1 transgenes.**

GRCh38 coordinates (red arrows) determined from breakpoints in reads (both short and long) and *de novo* assembled contigs (from PacBio long reads) with split alignments to both the transgene sequence and the human genome.

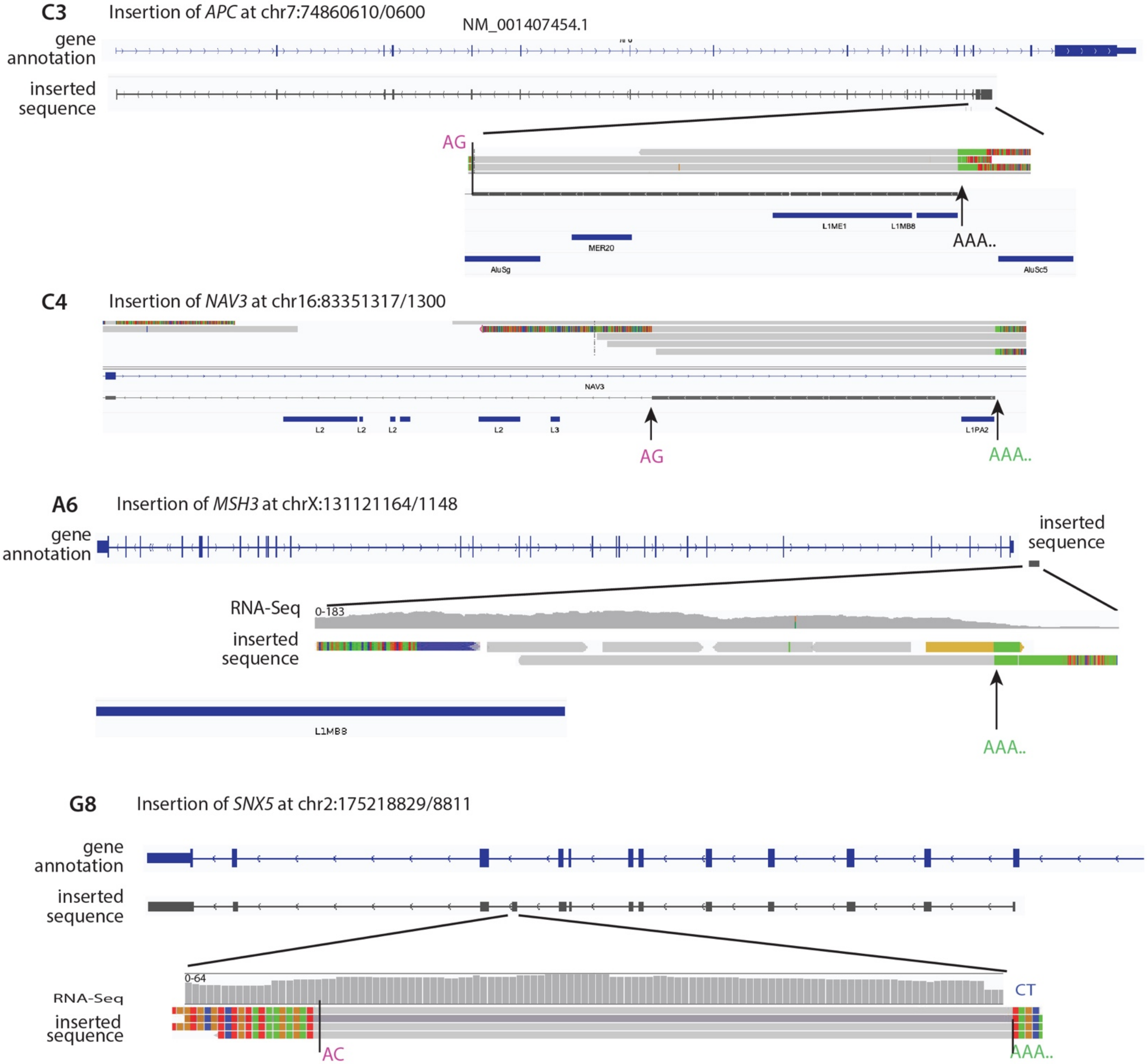

**Figure S6. Additional ORF2p-mediated insertions of non-canonical mRNA transcripts.**

All the insertions are identified in Dox clones and are validated by long reads. The RNA-Seq data are from parental RPE-1 cells without L1 induction. In the first two examples (C3 and C4), the inserted sequences contain intronic sequences that are flanked by cryptic splicing acceptor (AG) and endogenous L1 elements and other retrotransposons. Similar to the example described in Figure 2D, retrotransposition of these non-canonical transcripts was initiated at the 3′ end of the L1 sequences since we detected polyA tails at the insertion. In the following example (A6), the inserted sequence is from a rare RNA transcript derived from downstream sequence of the *MSH3* gene locus that spans a truncated endogenous L1 (L1MB8). For these cases, the insertion of these rare transcripts instead of the canonical transcripts suggests a preferred interaction between ORF2p and mRNAs with subsequences from L1. In the last example (G8), the retained intronic sequence is flanked by cryptic AC and CT sequences that are identical to the donor and acceptor sequences of the up- and down-stream exons.

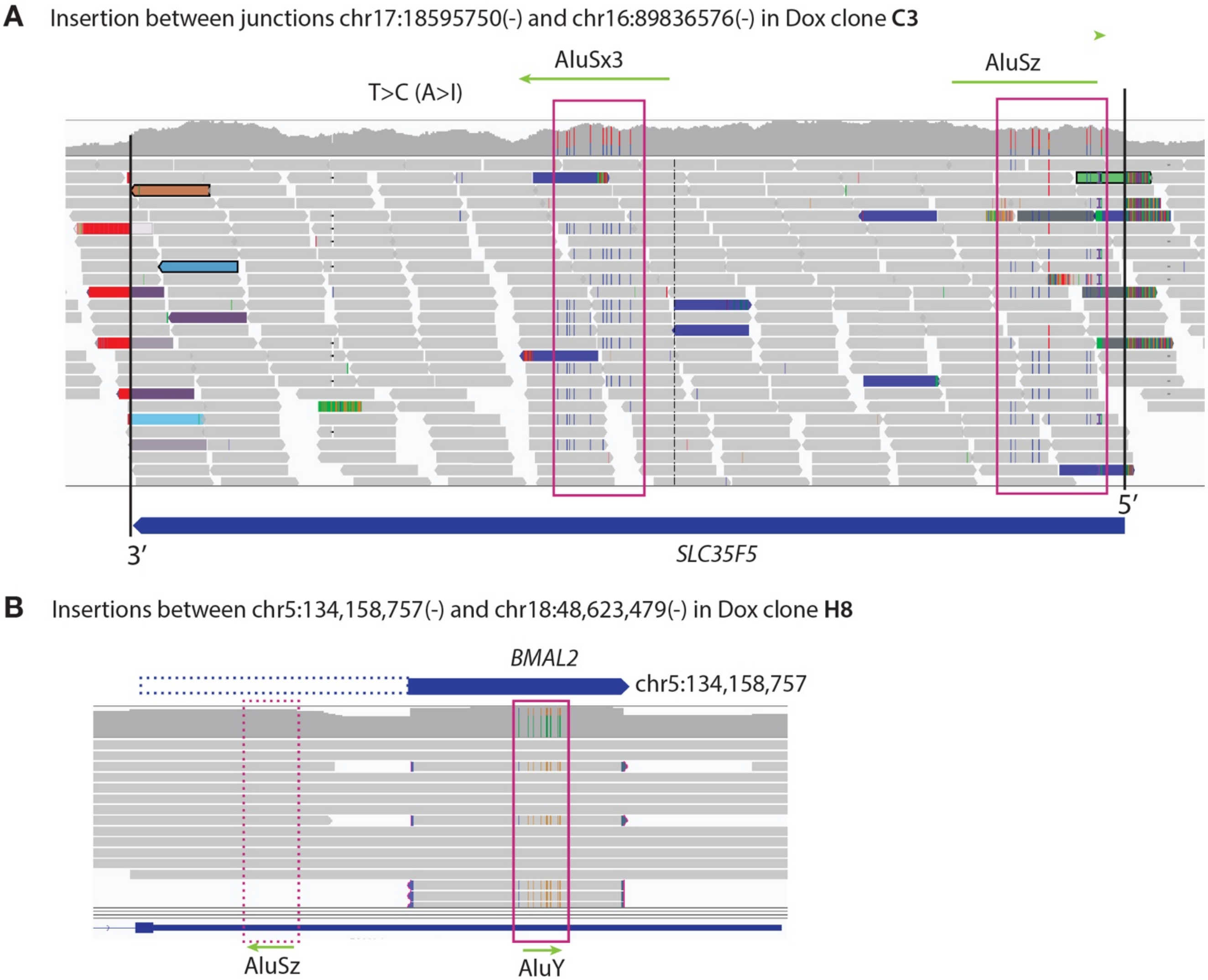

**Figure S7. Additional processed pseudogene insertions containing base substitutions due to ADAR editing.**

Shown are examples of processed pseudogene insertions containing base substitutions (T>C) likely due to ADAR1 editing. These examples were detected in progeny clones derived from single cells exposed to L1 expression (Tet-On L1 p53-/- hTERT RPE-1) using both short-reads and long-reads. In these examples, the base substitutions are restricted to inverted sequences found within the inserted pseudogene sequences implicating a double-strand RNA substrate that was targeted by ADAR1 prior to retrotransposition.

A. The substitutions are restricted to a pair of inverted *Alu* sequences within a *SLC35F5* mRNA transcript.

B. The substitutions are restricted to a single *Alu* sequence that likely forms a duplex with an inverted *Alu* within a *BMAL2* transcript that was not retrocopied due to truncation mechanism. These insertions in both A and B are identified at rearrangement junctions instead of canonical insertion junctions.

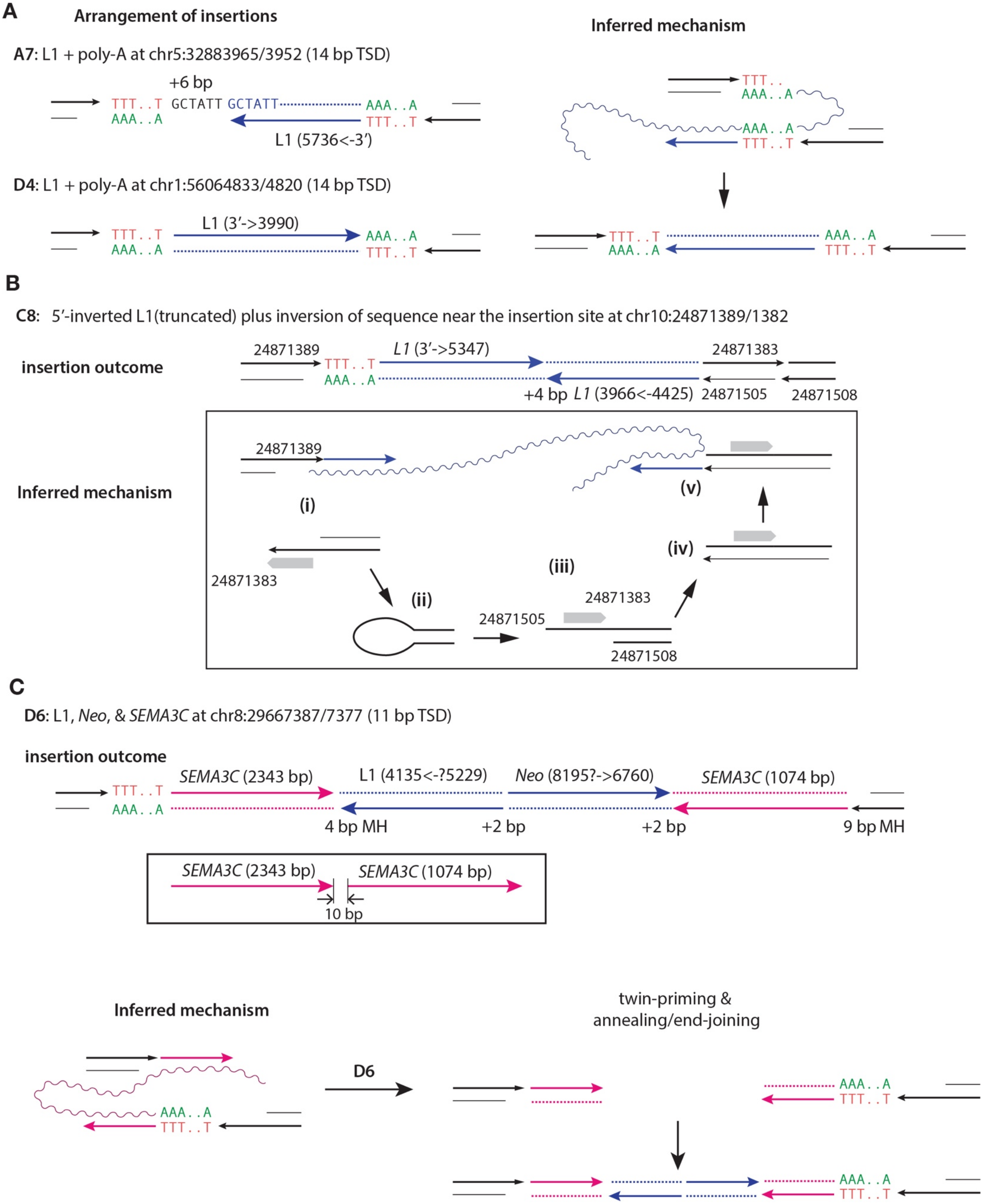

**Figure S8. Alternative outcomes of twin priming.**

A. An alternative model for twin priming suggested by the insertion rearrangements shown in A7 and D4. Two L1 insertions with polyA sequences at the 5′ junctions in addition to the 3′ junctions where TPRT is initiated. We suggest that a likely mechanism for this is a variation of twin-priming where the genomic DNA end with a 3′ overhang is primed internally in the 3′ end of the polyA sequence, resulting in a 3′-inverted insertion as depicted in the diagram.

B. An inversion of genomic DNA next to a 5’-inverted L1 insertion. A plausible mechanism for the inversion is shown. Starting from the left: (i) ORF2p creates two sticky DNA ends with 3’-ends at 24871389 and 24871383 and extends 24871389 (+) by TPRT (polyadenylated cDNA; the reciprocal end (24871383) is resected, creating a long ssDNA overhang; (ii) the ssDNA overhang folds back to itself and forms a hairpin; (iii) cleavage of the bottom strand results in an inversion of the ssDNA overhang from the bottom strand to the top (highlighted by the gray arrow), creating a 5’-overhang; (v) the a 5’-overhang is filled in with de novo DNA synthesis and likely extended by a twin-priming RT reaction leading to a 5′ inverted insertion. The self-annealing step is supported by the observation of 6 bp homology (TTGTTT) between 24871375-1381 (reverse strand) and 24871508-1513 (forward strand).

C. Shown is an additional example of a complex insertion containing multiple RT products derived from three distinct RNA transcripts. This example was assembled based on junctions detected from short reads. Here, we found RT products being captured in a 5′ inverted pseudogene insertion of *SEMA3C* prior to the joining of the primary TPRT product and the inverted twin-primed RT product from *SEMA3C.* Note the proximity between the two RT sequences of *SEMA3C* recapitulates the feature of 5′-inverted insertions as shown in Figure 3F, supporting that the start of the twin-primed reaction is proximal to the end of the primary TPRT product. The inserted RT products were derived from the L1 RNA transgene transcript and the neomycin transgene.

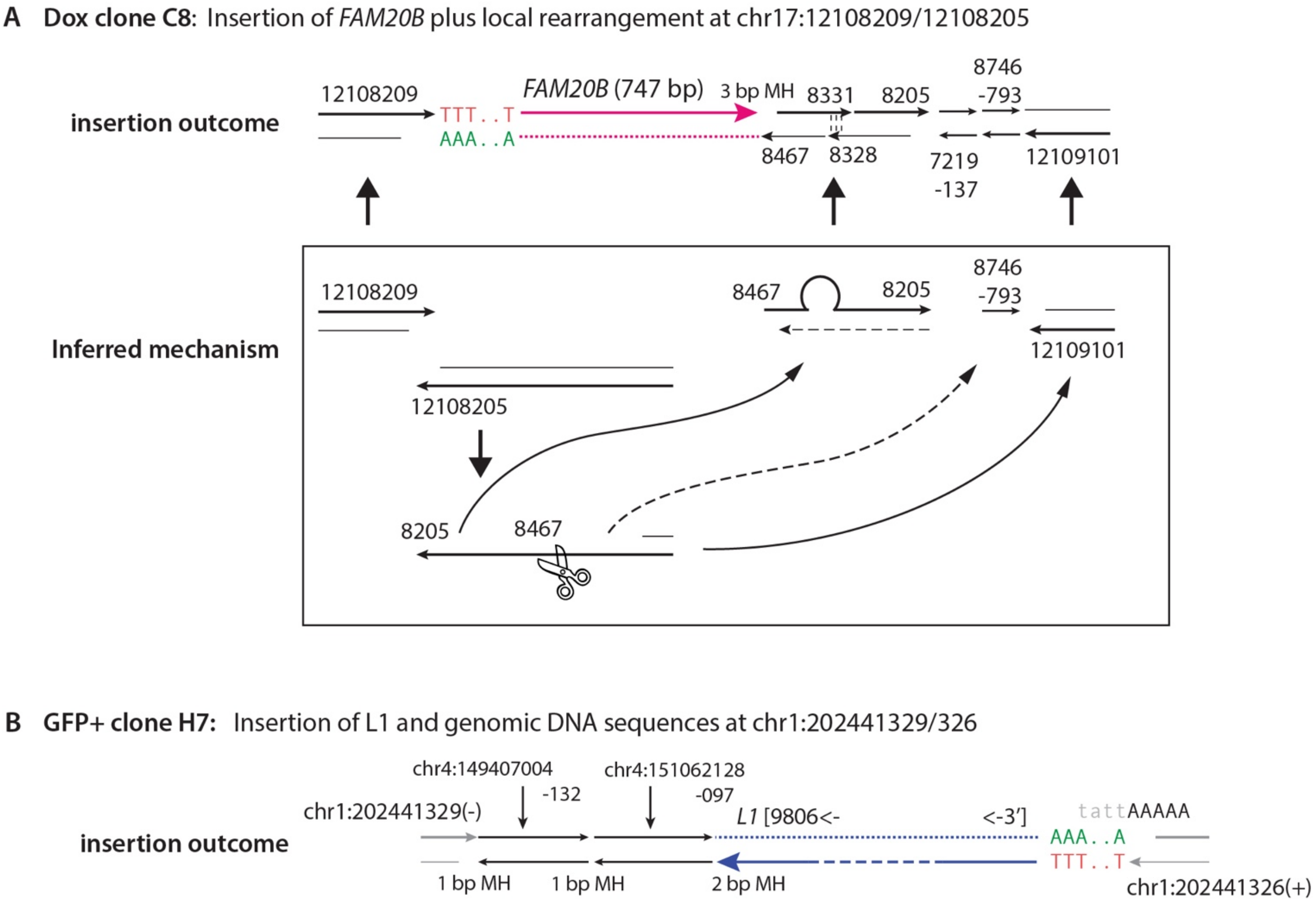

**Figure S9. Insertions containing both RT sequences and templated genomic sequences.**

A. An insertion junction containing four short sequences mapped to regions near the insertion site. The two pieces 12108205-8328 and 12108331-8467 reflect a deletion of one of two nearly identical tandem copies (capital letters for the retained sequence): (12108274-8330) CCATAATTGAAGCCCTTGGACAAAGTTTGTTTACTGTGATTTAAGATTTTGGTTAcT and (12108331-8387) CCATAATTGAAGCCCTTGGACAAAGTaTGTTTACTGTGATTTAAGATTTTGGTTATT. This deletion may be explained by a slippage during DNA synthesis from a ssDNA template (12108205-8467).

B. A L1 insertion containing two distal genomic DNA sequences captured at the 5′ junction. The L1 insertion is not completely resolved from short reads. The two genomic DNA insertions are mapped to regions on chr4 with local DNA fragmentation (see companion paper).

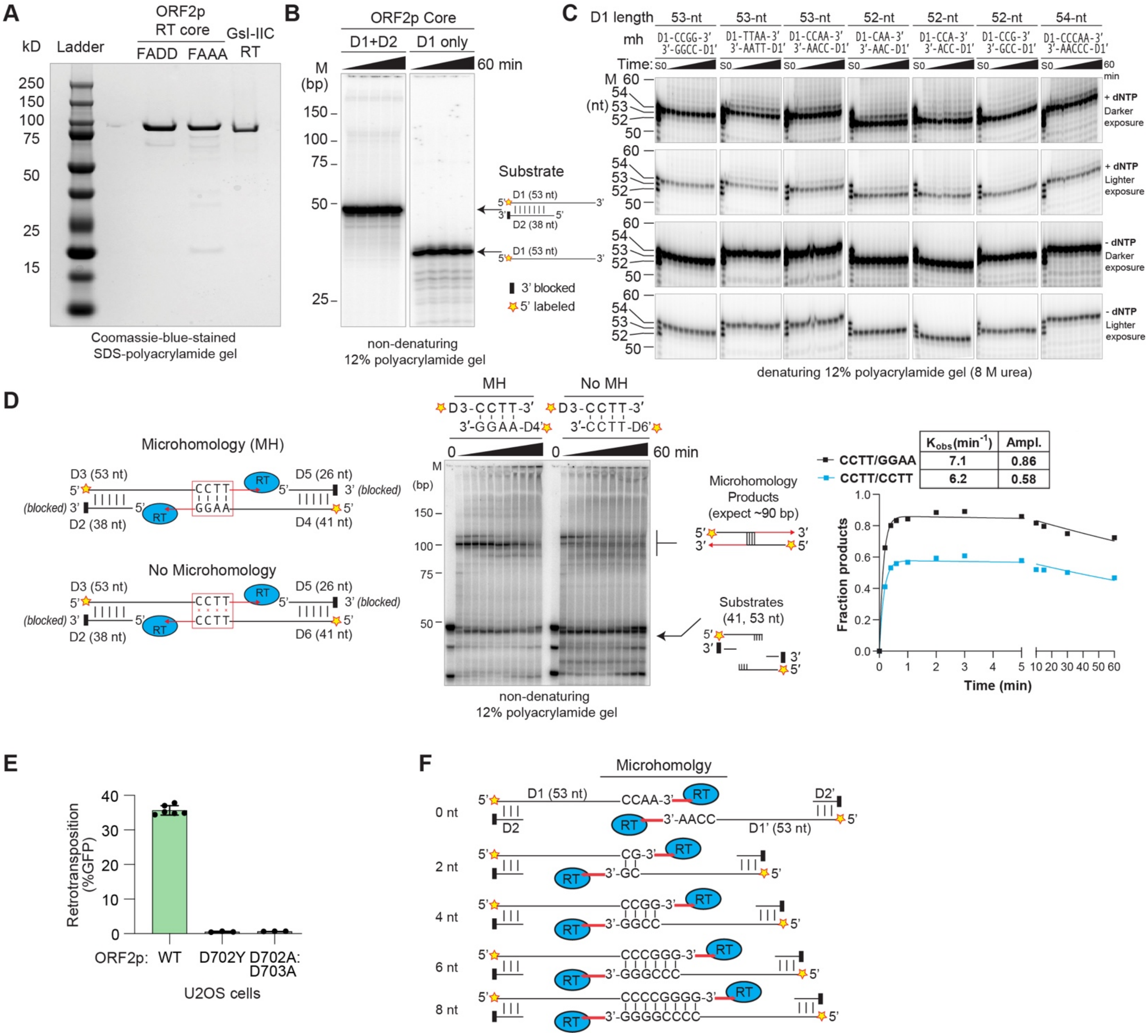

**Figure S10. Recombinant ORF2p RT core catalyzes MMEJ reactions *in vitro*.**

A. Purified WT core ORF2p (residues 238-1061, comprised of Tower-Fingers-Palm-Thumb-Wrist subdomains; active site FADD) and catalytically inactive $RT^{-}$ mutant (FAAA) along with bacterial GsI-IIC RT. Coomassie blue stained 4-12% Bis-Tris SDS-polyacrylamide gel.

B. MMEJ reaction without added dNTPs with annealed D1+D2 primers or labeled D1 primer only.

C. Nuclease activity assay – MMEJ assay with various lengths and 3’-end sequence of D1 oligonucleotide with (top two rows of gels) or without dNTPs (bottom two rows of gels) to assay if the oligonucleotide substrates are degraded on a denaturing (8 M Urea) 12% polyacrylamide gel. S: labeled single-stranded DNA (52-, 53-, and 54-nt).

D. L1 ORF2p RT can perform microhomology-mediated annealing and DNA extension on substrates with asymmetric overhangs with or without microhomology as indicated. Reaction conditions as in Figure 6.

Reactions were performed with 25 nM partially double-stranded DNAs and 50 nM L1 RT in a medium containing 50 mM NaCl, 5 mM $MgCl_2$, and 25 mM Tris-HCl, pH 7.5. The reactions were initiated by adding a dNTP mix (final concentrations 1 mM dATP, dTTP, dCTP, and dGTP) and incubating at 37°C for up to 60 min. The products were analyzed in a non-denaturing 12% polyacrylamide gel, alongside a Low Molecular Weight DNA Ladder (New England Biolabs) run in a parallel lane.

E. Retrotransposition assay, GFP-AI marker in U2OS cells. The classical bulky D702Y mutation originally generated and the rational D702A, D703A double mutant are both catalytically inactive (D702 and D703 are the D residues in the FADD loop).

F. Pre-annealed DNA substrates used in Figure 6E with 3' overhangs with complementary 3’ microhomologies of different length ranging from 0 up to 8 bp.

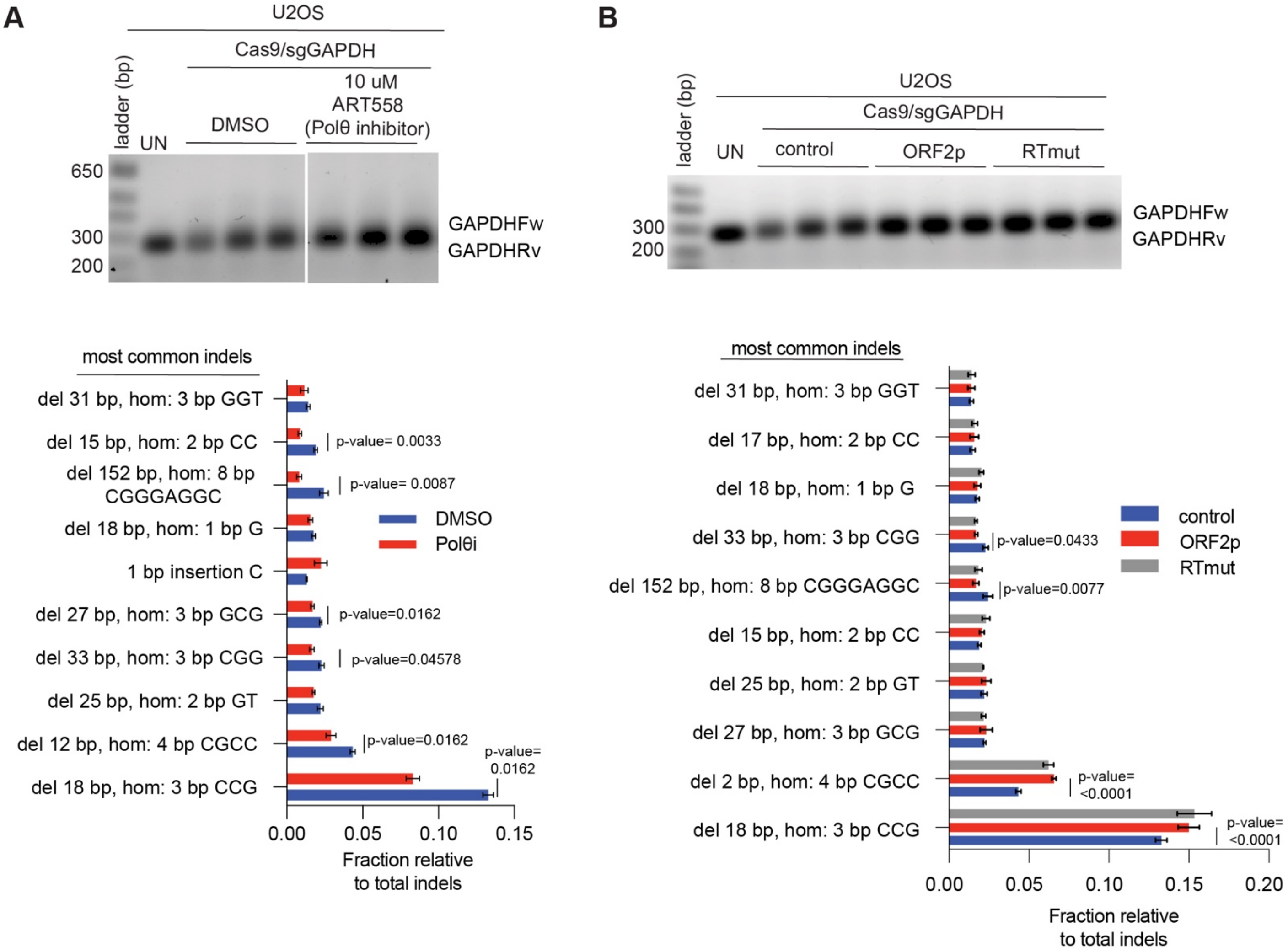

**Figure S11. Impact of ORF2p on repair outcomes of a Cas9-mediated DNA double-strand break *in vivo***

A. Impact of Polθ inhibition on repair outcomes of a Cas9-mediated DNA break. *Top.* Shown are representative GAPDH amplicons derived from U2OS cells transfected with a plasmid expressing Cas9 and sgGAPDH and treated with vehicle as a control or with 10 uM ART558, which is a small molecule inhibitor for Polθ that mediates mutagenic DNA repair outcomes using microhomologies. GAPDH amplicons from parental untransfected U2OS cells (UN) are included. *Bottom.* Shown are the frequencies of the ten most common mutagenic repair outcomes at the Cas9-mediated DSB relative to all total mutagenic repair outcomes in U2OS cells after transfection with the Cas9/sgGAPDH plasmid and treated with DMSO as vehicle control or with 10 uM ART558. n=3 independent transfections. P-values were calculated comparing DMSO versus 10 uM ART558 within each repair outcome using Student’s t-test using-way Holm-Šidák correction.

B. Impact of ORF2p expression on repair outcomes of a Cas9-mediated DNA break. *Top.* Shown are representative GAPDH amplicons derived from U2OS cells co-transfected with a plasmid expressing Cas9/sgGAPDH and a control empty vector plasmid or plasmid expressing monocistronic WT ORF2p or monocistronic reverse transcriptase mutant ORF2p (D702Y, RTmut). GAPDH amplicons from parental untransfected U2OS cells (UN) are included. *Bottom.* Shown are the frequencies of the ten most common mutagenic repair outcomes at the Cas9-mediated DSB relative to all total mutagenic repair outcomes in U2OS cells after co-transfection with a plasmid expressing Cas9/sgGAPDH and a control empty vector plasmid or plasmid expressing monocistronic WT or RTmut ORF2p. n=3 independent transfections. P-values were calculated comparing frequencies to WT ORF2p within each category using a two-way ANOVA with Dunnett’s correction for multiple comparisons.

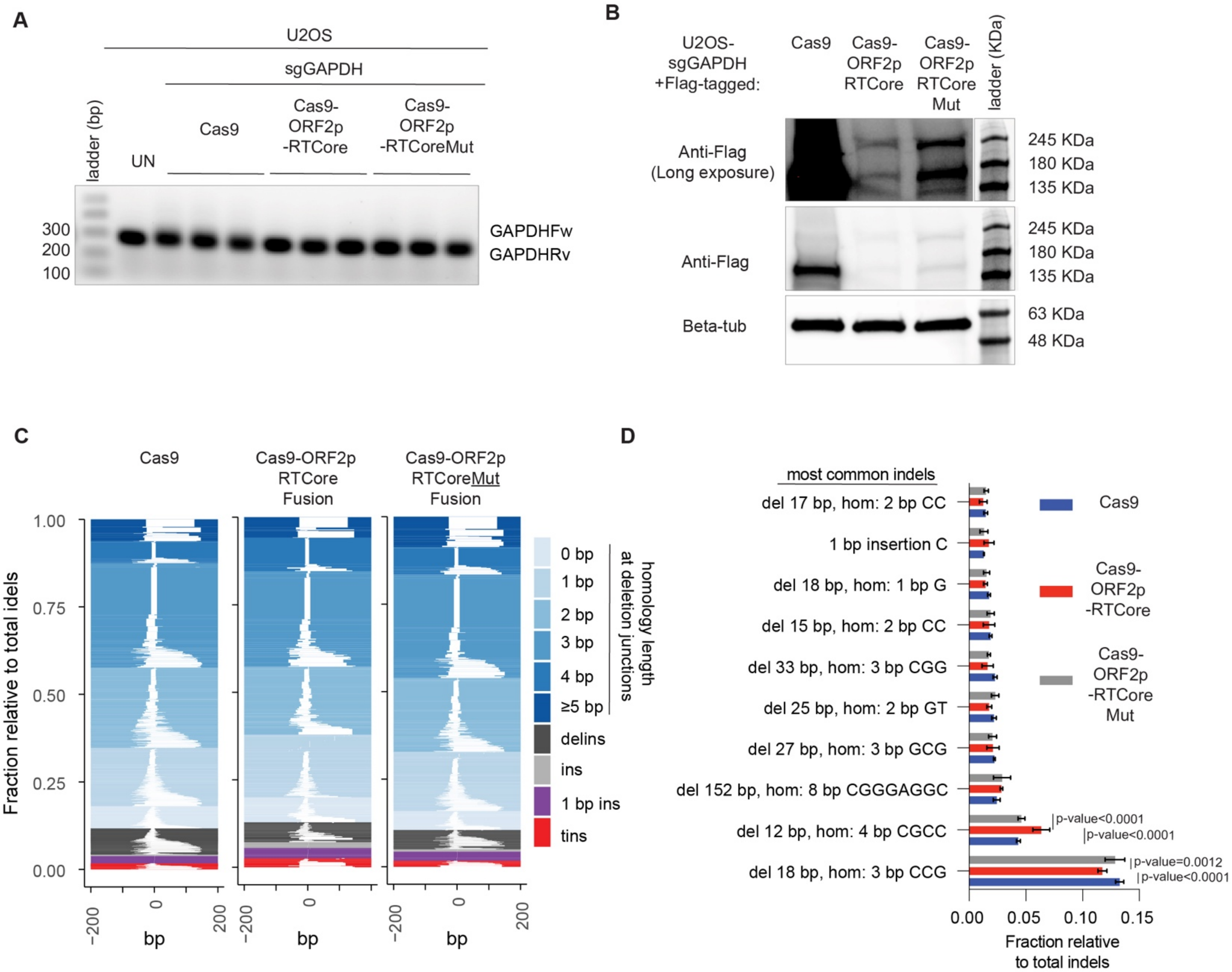

**Figure S12. Impact of fusing ORF2p RT core to Cas9 on the repair outcomes of Cas9-mediated DNA double-strand breaks.**

A. Shown are representative GAPDH amplicons derived from U2OS cells transfected with a plasmid expressing the sgGAPDH and various versions of Cas9, including the Cas9, Cas9 fused with ORF2p RT core (238-1061) (Cas9-ORF2p-RTCore), and Cas9 fused to an RT mutant ORF2p RT core (Cas9-ORF2p-RTCoreMut). GAPDH amplicons from parental untransfected U2OS cells (UN) are included as a reference.

B. Shown are immunoblotting analysis of Flag (both Cas9 and the RTcore-Cas9 fusions are tagged with Flag) from whole cell lysates from U2OS cells transfected with a plasmid expressing sgGAPDH and Cas9, Cas9-ORF2p-RTCore or Cas9-ORF2p-RTCoreMut. Beta-tubulin was used as a control.

C. Shown are representative tornado plots summarizing each type of mutagenic repair outcomes relative to all mutagenic repair outcomes recovered at the Cas9-mediated DNA break in the GAPDH locus in U2OS cells after transfection with a plasmid expressing sgGAPDH and Cas9, Cas9-ORF2p-RTCore or Cas9-ORF2p-RTCoreMut. The tornado plots represent each type of repair outcomes as a bar in different colors where the height of each bar reflects the fraction of each outcome relative to the total mutagenic repair outcomes (indels) in each experimental condition. The repair outcomes can encompass 150 bp sequences upstream and downstream of the Cas9-mediated DNA break at GAPDH locus. For example, end joining outcomes containing deletions from the expected Cas9-mediated DNA break are shown in blue bars with varying shades depending on the presence of microhomology at the junctions. Deletions with insertions are shown in dark gray bars. Deletions with templated insertions are shown in red bars. Repair outcomes containing insertions either 1 bp or longer than 1bp are shown in purple or light gray bars, respectively.

D. Shown are the frequencies of the ten most common mutagenic repair outcomes at the Cas9-mediated DSB relative to all total mutagenic repair outcomes in U2OS cells after transfection with a plasmid expressing sgGAPDH and Cas9, Cas9-ORF2p-RTCore or Cas9-ORF2p-RTCoreMut. N=3 independent transfections. P-values were calculated comparing frequencies to WT ORF2p within each category using a two-way ANOVA with Dunnett’s correction for multiple comparisons.

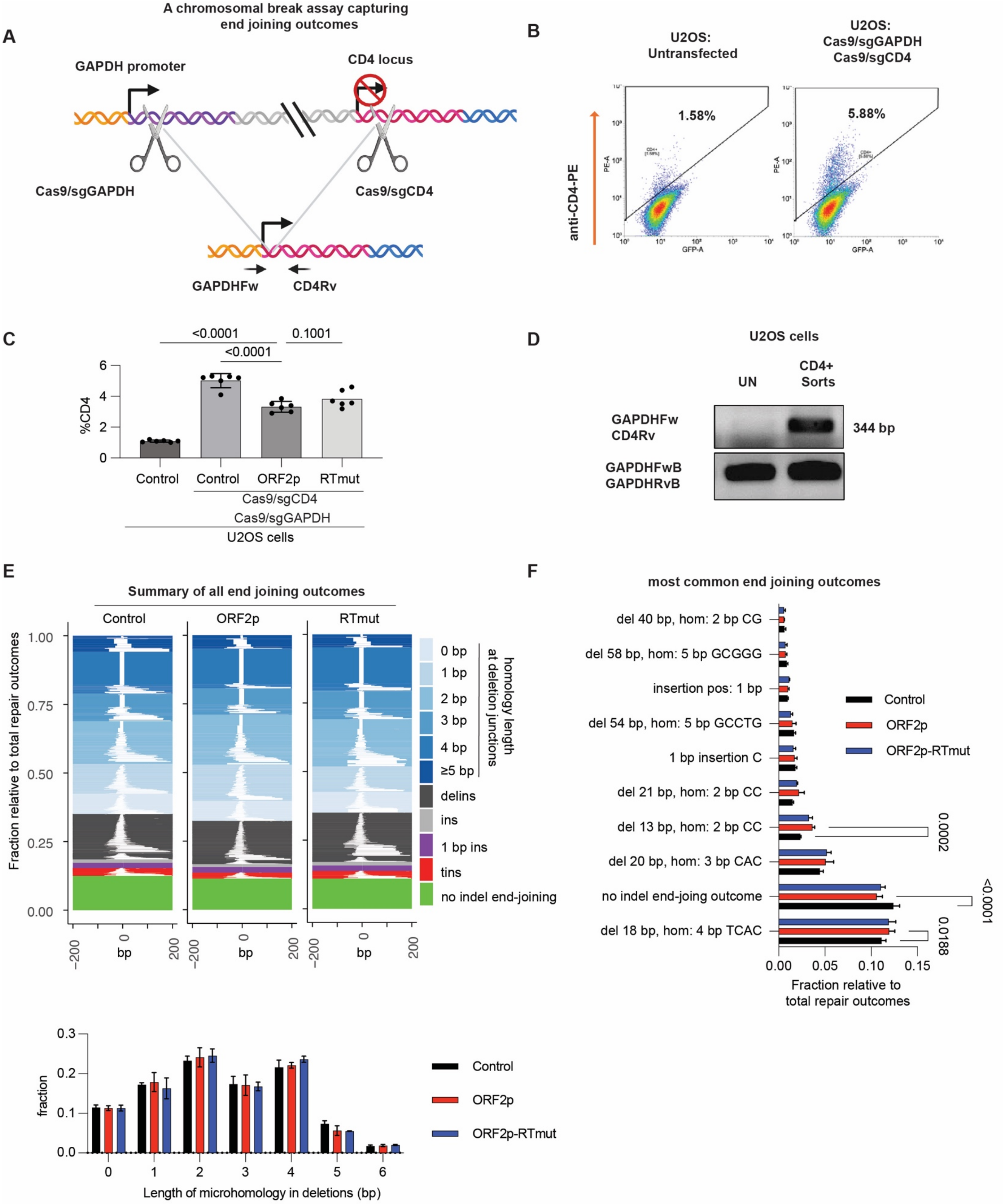

**Figure S13. Impact of ORF2p on end joining outcomes between two distal Cas9-mediated chromosomal breaks *in vivo***

A. Shown is a schematic of a *reporterless* DNA repair assay examining end-joining outcomes between two distal chromosomal breaks in chromosome 12 leading to a 0.25 Mbp deletion rearrangement. The chromosomal breaks are induced using Cas9 with sgRNAs targeting the actively transcribed GAPDH promoter (sgGAPDH) and the silenced CD4 locus (sgCD4). The frequency of deletion rearrangements could be monitored by the detection of cell surface marker CD4 using flow cytometry in a cell line that does not express CD4, which expression is restricted to T cells. In addition, the end joining outcomes can be profiled via amplification of rearrangement junction using flanking primers (a primer grounded in GAPDH (GAPDHFw) and a primer grounded in the CD4 locus (CD4Rv) to generate the GAPDH-CD4 amplicons that are analyzed through next-generation sequencing (NGS). Hence, this assay can be exploited to profile all types of end joining outcomes between two Cas9-mediated DNA break ends, including direct blunt end joining outcomes or end joining outcomes with insertions or deletions including those mediated by microhomology.

B. Shown are representative flow plots showing the percentages of CD4+ cells from untransfected parental U2OS cells and U2OS cells transfected with both Cas9/sgGAPDH and Cas9/sgCD4 plasmids that were stained with PE conjugated anti-CD4 antibody. The untransfected samples show that background staining in U2OS cells, whereas the transfected samples show the induction of CD4+ cells in U2OS cells after transfection with the Cas9/sgGAPDH and Cas9/sgCD4 plasmids.

C. Shown are the frequency of CD4+ cells induced in U2OS cells transfected with the both Cas9/sgGAPDH and Cas9/sgCD4 plasmids plus a control empty vector, a monocistronic ORF2p vector, or a monocistronic ORF2p-RTmut (D702Y) vector. As a negative control, cells transfected only with the control empty vector were included to determine the background staining. n=6 independent transfections. P-values were calculated using one-way ANOVA with Dunnett’s correction for multiple comparisons.

D. Shown are representative GAPDH-CD4 amplicons selectively identified in the sorted CD4+ cells but not in the parental, untransfected U2OS cells. Also, shown are amplicons from the GAPDH locus as a positive control for the PCR.

E. *Top.* Shown are representative tornado plots summarizing all the end joining outcomes that generated GAPDH-CD4 junctions in CD4+ cells induced in U2OS cells after transfection with both Cas9/sgGAPDH and Cas9/sgCD4 plasmids plus a control empty vector, a monocistronic WT or RTmut ORF2p vector. The tornado plots represent each type of end joining outcomes as a bar in different colors where the height of each bar reflects the fraction of each outcome relative to the all repair outcomes in each experimental condition. The end joining outcomes encompass 200 bp sequences from each Cas9-mediated DNA break from GAPDH locus and from CD4 locus. For example, the direct, end joining of the blunt Cas9-mediated DNA breaks without any additional insertions or deletions (no indel end-joining) is presented in green bars, which fully span the 200 bp sequences from the DNA breaks in the GAPDH locus and CD4 locus. Other end joining outcomes containing deletions from the expected Cas9-mediated DNA breaks are shown in blue bars with varying shades depending on the presence of microhomology at the junctions. Deletions with insertions are shown in dark gray bars. Deletions with templated insertions are shown in red bars. End joining outcomes containing insertions either 1 bp or longer than 1bp are shown in purple or gray bars respectively. *Bottom.* Shown are the frequencies of all deletion events categorized based on the presence of microhomology at the deletion junction from the end joining outcomes that generated the GAPDH-CD4 junctions in CD4+ cells induced in U2OS cells after transfection with both Cas9/sgGAPDH and Cas9/sgCD4 plasmids plus a control empty vector, a monocistronic ORF2p vector, or a monocistronic ORF2p-RTmut (D702Y) vector. n=3. P-values were calculated comparing frequencies to WT ORF2p within each category of end joining using a two-way ANOVA with Dunnett’s correction for multiple comparisons.

F. Shown are the frequencies of the ten most common individual end joining outcomes that generated the GAPDH-CD4 junctions in CD4+ cells induced in U2OS cells after transfection with both Cas9/sgGAPDH and Cas9/sgCD4 plasmids plus a control empty vector, a monocistronic WT or RTmut ORF2p vector. n=3 independent transfections. P-values were calculated comparing frequencies to WT ORF2p within each category of end joining using a two-way ANOVA with Dunnett’s correction for multiple comparisons.

### Supplementary Tables

**Supplementary Table 1. Sequenced Insertions.** (available as a separate file, Excel format)

**Supplementary Table 2. Plasmids used**

| Plasmid | Description | Source |
| --- | --- | --- |
| pCMV(CAT)T7-SB100 | Sleeping Beauty transposase | Dr. Zsuzsanna Izsvak |
| pCMD20D | Tet-On L1 (ORFeus-Hs)_rtTA-T2A-NeoR | This study |
| pCMD26A | Tet-On Luciferase_rtTA-T2S-NeoR | This study |
| pMT527 | pCEP4-Puro_CMV_L1-GFP (OReusHs-GFP) | Tao et al. 2022 |
| pLD631 | pCEP4-Puro_CMV_RTmut(D702Y)_L1-GFP (OReusHs-GFP) | Tao et al. 2022 |
| pMT1247 | pCEP4-Puro_CMV_RTmut(D702A:D703A) L1-GFP (OReusHs-GFP) | This study |
| pCMD104A | pCEP4-Puro_CMV_ENmut(E43A;D145A)_L1-GFP (OReusHs-GFP) | This study |
| pCMD103A | pCEP4-Puro_CMV_ENmut(D205G:H230A)_L1-GFP (OReusHs-GFP) | This study |
| pMT487 | pAMS823 His6-MBP-3C-ORF2p (238-1061, ORFeus-Hs) in pET41 | Balwin et al. 2024 |
| pCMD126a | pCEP4-Puro_monocistronic ORF2p (ORFeus-Hs) | This study |
| pCMD128cx | pCEP4-Puro_monocistronic RTmut (D702Y) ORF2p (ORFeus-Hs) | This study |
| pCMD73B | pCEP4-Puro-Empty vector | This study |
| | Px330-GAPDH | Bhargava et al. 2020<br>Dr. Jeremy Stark |
| | Px330-CD4 | Bhargava et al. 2020<br>Dr. Jeremy Stark |
| pEAG105 | Cas9-ORF2p-RT-core in px330-GAPDH | This study |
| pEAG106 | Cas9-ORF2p-RTmut-core in px330-GAPDH | This study |

**Supplementary Table 3. Affinity reagents used**

| Affinity reagent | Type | Source |
| --- | --- | --- |
| Anti-ORF2p | Rabbit monoclonal antibody | Burns lab stock; available as abcam ab263071 |
| Anti-ORF1 4H1 | Mouse monoclonal antibody | Burns lab stock; available as Millipore MABC1152 |
| Vinculin | Mouse monoclonal antibody | Sigma V9131 |
| Anti-Beta-tubulin | Rabbit monoclonal antibody | Cell Signaling, 2128S |
| Anti-Flag M2 | Mouse monoclonal antibody | Millipore Sigma F3165 |
| PE anti-human CD4 antibody | Mouse monoclonal antibody | Biolegend 317410 |

**Supplementary Table 4. Oligonucleotides used**

| Assay | Oligonucleotide Name | Sequence (5' -> 3') |
| --- | --- | --- |
| MMEJ assay | 0-bp MMEJ D1 (CCAA) | CCCTGTACAGTAAGAGCCTACTCATGGATCCTCCTTGTGATGTAAGGTCCCAA |
| | 2-bp MMEJ D1 (CG) | CCCTGTACAGTAAGAGCCTACTCATGGATCCTCCTTGTGATGTAAGGTCG |

| | | |
|---|---|---|
| | 4-bp MMEJ D1 (CCGG) | CCCTGTACAGTAAGAGCCTACTCATGGATCCTCCTTGTGATGTAAGGTCCCGG |
| | 4-bp MMEJ D1 (TTAA) | CCCTGTACAGTAAGAGCCTACTCATGGATCCTCCTTGTGATGTAAGGTCTTAA |
| | 6-bp MMEJ D1 (CCCGGG) | CCCTGTACAGTAAGAGCCTACTCATGGATCCTCCTTGTGATGTAAGGTCCCCGGG |
| | 8-bp MMEJ D1 (CCCCGGGG) | CCCTGTACAGTAAGAGCCTACTCATGGATCCTCCTTGTGATGTAAGGTCCCCCGGGG |
| | MMEJ D2 | ACAAGGAGGATCCATGAGTAGGCTCTTACTGTACAGGG/InvdT/ |
| | MMEJ D3 (CCTT) - 53 nt | CCCTGTACAGTAAGAGCCTACTCATGGATCCTCCTTGTGATGTAAGGTCCCTT |
| | MMEJ D4 (AAGG) - 41 nt | CCCTGTACAGTAAGAGCCTACTCATGGATCGTCGTAGAAGG |
| | MMEJ D5 - 26 nt | CATGAGTAGGCTCTTACTGTACAGGG/InvdT/ |
| | MMEJ D6 (CCTT) - 41 nt | CCCTGTACAGTAAGAGCCTACTCATGGATCGTCGTAGCCTT |
| | MMEJ D1 52-nt (CAA) | CCCTGTACAGTAAGAGCCTACTCATGGATCCTCCTTGTGATGTAAGGTCCAA |
| | MMEJ D1 52-nt (CCA) | CCCTGTACAGTAAGAGCCTACTCATGGATCCTCCTTGTGATGTAAGGTCCCA |
| | MMEJ D1 52-nt (CCG) | CCCTGTACAGTAAGAGCCTACTCATGGATCCTCCTTGTGATGTAAGGTCCCG |
| | MMEJ D1 54-nt (CCCAA) | CCCTGTACAGTAAGAGCCTACTCATGGATCCTCCTTGTGATGTAAGGTCCCCAA |
| MMEJ NGS PCR1 primer | MMEJ R1 primer | CTACACGTTCAGAGTTCTACAGTCCGACGATCGTGACGGAAAAACGTATCAAAA |
| | MMEJ R2R primer | GTGACTGGAGTTCAGACGTGTGCTCTTCCGATCTGTTGCCTTCATCGATGAACTGC |
| 5’G Cap Primer Extension | RNA template without cap | GGGATCACCTATGACAGGATCAAATTCACACATAACAATATTAACTTTAAATATAAATGGACTAAATTCTGCAATTAAAAGACACAGACTGGCAAGTTGG |
| | DNA primer | TTAAAGTTAATATTGTTATG |
| ssDNA ladder | 20-nt | TGGTGCTGGGAAAACTGGCT |
| | 30-nt | CGCTCTTTGGTTTTTCTTCGCTGAGCCTGT |
| | 40-nt | ATCGTGAGGATGCGTTGTACAATCAGTGGTGGTGGTGGTG |
| | 50-nt | GCAATAATCTATACAATACAACACATACAAACAAATTCTTAAGGTCCCTT |
| | 60-nt | GTCTCGAGTGTACAATTAGTGGTGGTGGTGGTGGTGGTAAATCTGCTTCAGCTCGTTGTA |
| | 75-nt | GTCTCGAGTGTACAATTAGTGGTGGTGGTGGTGGTGGTAAATTTGTTTAAGTTCATTGTAGATTCTGGATATTAG |
| | 90-nt | TGTTAGCAGCCGGATCTCGAGTCACTTGTCGTCATCGTCTTTGTAGTCAACAATTACATCTTTAAACGGTTCATATTCAAACGGTTCGCC |
